# Computational Redesign of VEGF-A-Binding Miniproteins Enhances Their Stability and Inhibitory Potency

**DOI:** 10.64898/2026.11.29.770027

**Authors:** Abibe Useini, Carsten Geist, Andrea Schöler, Renato Weiße, Norbert Sträter, Stefan Kalkhof, Georg Künze

## Abstract

Biologic inhibitors of vascular endothelial growth factor A (VEGF-A), including the monoclonal antibody bevacizumab, are established treatments for neovascular age-related macular degeneration. However, their large molecular size and production costs, together with the need for repeated intravitreal injections, motivate the development of compact, stable protein inhibitors to complement existing therapies. Here, we computationally redesigned the VEGF-A-binding miniprotein Z-1-2 to improve its thermal stability and inhibitory potency. Interface-focused and whole-scaffold sequence design using ProteinMPNN, followed by AlphaFold3-based structure prediction and filtering, guided two rounds of experimental characterization. Binding affinity, inhibitory potency, and thermal stability were assessed using surface plasmon resonance, cell-based VEGF inhibition assays, and circular dichroism spectroscopy, respectively. Analysis of first-generation variants identified Ile14, Asn28, and Trp32 as important determinants of VEGF recognition, guiding rational optimization of second-generation binders. The three most potent variants achieved IC₅₀ values of 0.15–0.26 µM compared with 1.33 µM for Z-1-2, representing 5.1–8.9-fold improvements in inhibitory potency. Their melting temperatures were 10.2–17.1 °C higher than that of Z-1-2. Crystal structures of two redesigned miniproteins confirmed preservation of the parental VEGF-binding mode. Temperature-dependent SPR measurements revealed more favorable entropic contributions to binding, while molecular dynamics simulations showed reduced conformational flexibility of the unbound variants, consistent with increased conformational preorganization. Together, these findings demonstrate that iterative computational design and experimental optimization can enhance the potency and stability of compact VEGF-A inhibitors, supporting their further development as anti-angiogenic therapeutics.

## INTRODUCTION

Vascular endothelial growth factor A (VEGF-A, abbreviated with VEGF in the following) is a key regulator of angiogenesis and vascular permeability, playing essential roles in vascular development, tissue homeostasis, and pathological neovascularization (Carmeliet 2005; Apte et al. 2019). Aberrant VEGF signaling contributes to the progression of several diseases, including cancer, neovascular age-related macular degeneration (AMD), and diabetic retinopathy (Ferrara 2004; Apte et al. 2019). VEGF exerts its angiogenic effects primarily through activation of VEGF receptor 2 (VEGFR2), stimulating endothelial cell proliferation, migration, and survival. Consequently, inhibition of VEGF signaling has become an established therapeutic strategy for angiogenesis-associated diseases. Several anti-VEGF biologics and drugs have demonstrated clinical efficacy, including the monoclonal antibody bevacizumab, the antibody fragment ranibizumab, the soluble receptor fusion protein aflibercept, and the RNA aptamer pegaptanib (Gragoudas et al. 2004; Rosenfeld et al. 2006; Heier et al. 2012). Despite their clinical success, these agents face limitations related to production costs, tissue penetration, and drug delivery. In particular, the need for repeated intravitreal injections in ocular applications imposes a considerable treatment burden (Alshaikh et al. 2022; Zhang et al. 2024). These challenges have motivated the development of alternative VEGF inhibitors with improved biophysical properties and the exploration of strategies for sustained local delivery.

Small protein- and peptide-based inhibitors represent promising alternatives to conventional antibody therapeutics because of their compact size, structural versatility, and potential for efficient recombinant production or chemical synthesis. Several studies have explored engineered protein scaffolds and peptides capable of binding VEGF and interfering with receptor recognition. Fedorova et al. developed VEGF-binding peptides through phage display using the three-helix Z-domain of staphylococcal protein A as a scaffold (Fedorova et al. 2011). The resulting binders, including Z-1-2 and the Z-3B variant, demonstrated that this compact α-helical scaffold can recognize the receptor-binding surface of VEGF with high affinity. Subsequent studies explored shortened Z-domain derivatives and α/β-peptide analogues incorporating nonproteinogenic amino acids to improve resistance to proteolytic degradation while maintaining VEGF binding (Checco et al. 2015). More recently, the influence of peptide cyclization on VEGF recognition was investigated using structural analysis and isothermal titration calorimetry, highlighting the complex relationship between conformational preorganization, binding entropy, and affinity (Gaucher et al. 2022).

Other approaches have employed alternative protein scaffolds or stereochemically modified proteins to develop VEGF inhibitors. For example, VEGF-specific single-domain antibodies (nanobodies) isolated through phage display were shown to inhibit VEGF-dependent angiogenic responses in human endothelial cells (Kazemi-Lomedasht et al. 2015). Another promising strategy involves proteins composed entirely of D-amino acids, which exhibit enhanced resistance to proteolytic degradation. Uppalapati et al. developed a D-protein antagonist of VEGF with high binding affinity, increased metabolic stability, and reduced immunogenicity compared with its L-protein counterpart (Uppalapati et al. 2016). Subsequent structure-guided optimization and the combination of two D-protein binders recognizing distinct VEGF epitopes yielded a bivalent inhibitor with picomolar potency. This inhibitor suppressed retinal vascular leakage and tumor growth in preclinical models, demonstrating the therapeutic potential of compact, engineered VEGF-binding proteins (Marinec et al. 2021). Together, these studies illustrate the diversity of protein-based strategies for targeting VEGF and highlight the importance of optimizing binding affinity, structural stability, and functional inhibitory activity.

Recent advances in computational protein design provide new opportunities to engineer protein binders with defined structural and functional properties. In particular, deep-learning methods have substantially improved the ability to design amino acid sequences compatible with a desired protein structure and to generate novel protein–protein interfaces. ProteinMPNN enables efficient sequence optimization for a given protein backbone and has demonstrated high accuracy in the design of stable proteins and functional protein complexes (Dauparas et al. 2022). Complementary approaches such as RFdiffusion use generative models to design protein backbones, including de novo binders targeting specific protein surfaces (Watson et al. 2023). Meanwhile, AlphaFold provides a powerful tool for predicting protein structures and assessing the structural plausibility of designed protein complexes (Jumper et al. 2021; Abramson et al. 2024). The potential of these approaches has been demonstrated by the computational design of compact protein binders with nanomolar to picomolar affinities against diverse targets, as well as by automated design pipelines such as BindCraft (Cao et al. 2022; Pacesa et al. 2025). Despite these advances, the systematic application of deep-learning-based protein design methods to the development and optimization of VEGF binders remains relatively unexplored. In particular, their potential to improve the binding affinity, stability, and inhibitory activity of existing VEGF-binding miniprotein scaffolds has not yet been extensively investigated.

Beyond binding affinity, the therapeutic application of compact protein inhibitors also depends on their stability and retention at the target site. This is particularly relevant for ocular applications, where rapid drug clearance can limit the duration of the therapeutic activity. Hydrogel-based delivery systems have therefore attracted interest as platforms for localized and sustained release of anti-VEGF therapeutics (Chang et al. 2019; Alshaikh et al. 2022). Preclinical studies have demonstrated prolonged ocular delivery of bevacizumab, ranibizumab, and aflibercept using injectable hydrogels and microsphere-based systems (Rauck et al. 2014; Osswald and Kang-Mieler 2016; Jung et al. 2022; Lee et al. 2023). However, successful implementation requires careful optimization of protein stability, release kinetics, and biocompatibility (Zhang et al. 2024). Combining stable, compact VEGF-binding miniproteins with sustained-release delivery platforms may offer an alternative strategy for prolonged local VEGF inhibition.

In this study, we report the computational redesign and experimental characterization of VEGF-binding miniproteins derived from the Z-1-2 scaffold. We combined interface-focused and whole-scaffold sequence optimization using ProteinMPNN with AlphaFold3-based structure prediction and two rounds of experimental testing. Binding affinity, VEGF inhibitory activity, and thermal stability were evaluated using surface plasmon resonance (SPR), cell-based VEGF inhibition assays, and circular dichroism spectroscopy, respectively. X-ray crystallography, temperature-dependent SPR measurements, and molecular dynamics simulations provided further insights into the binding modes and molecular determinants of VEGF recognition. This iterative design strategy yielded miniproteins with substantially improved inhibitory potency and thermal stability compared with the parental Z-1-2 scaffold, demonstrating the potential of computational redesign to enhance the properties of existing protein inhibitors.

## RESULTS

### First-round redesign of the Z-1-2 scaffold improves thermal stability but does not enhance VEGF binding affinity and inhibitory activity

To identify Z-1-2 variants with improved VEGF binding and inhibitory activity, we performed computational sequence redesign of the VEGF-binding interface and the entire miniprotein scaffold (**Figure 1A** and **Figure S1**).

**Figure 1:**
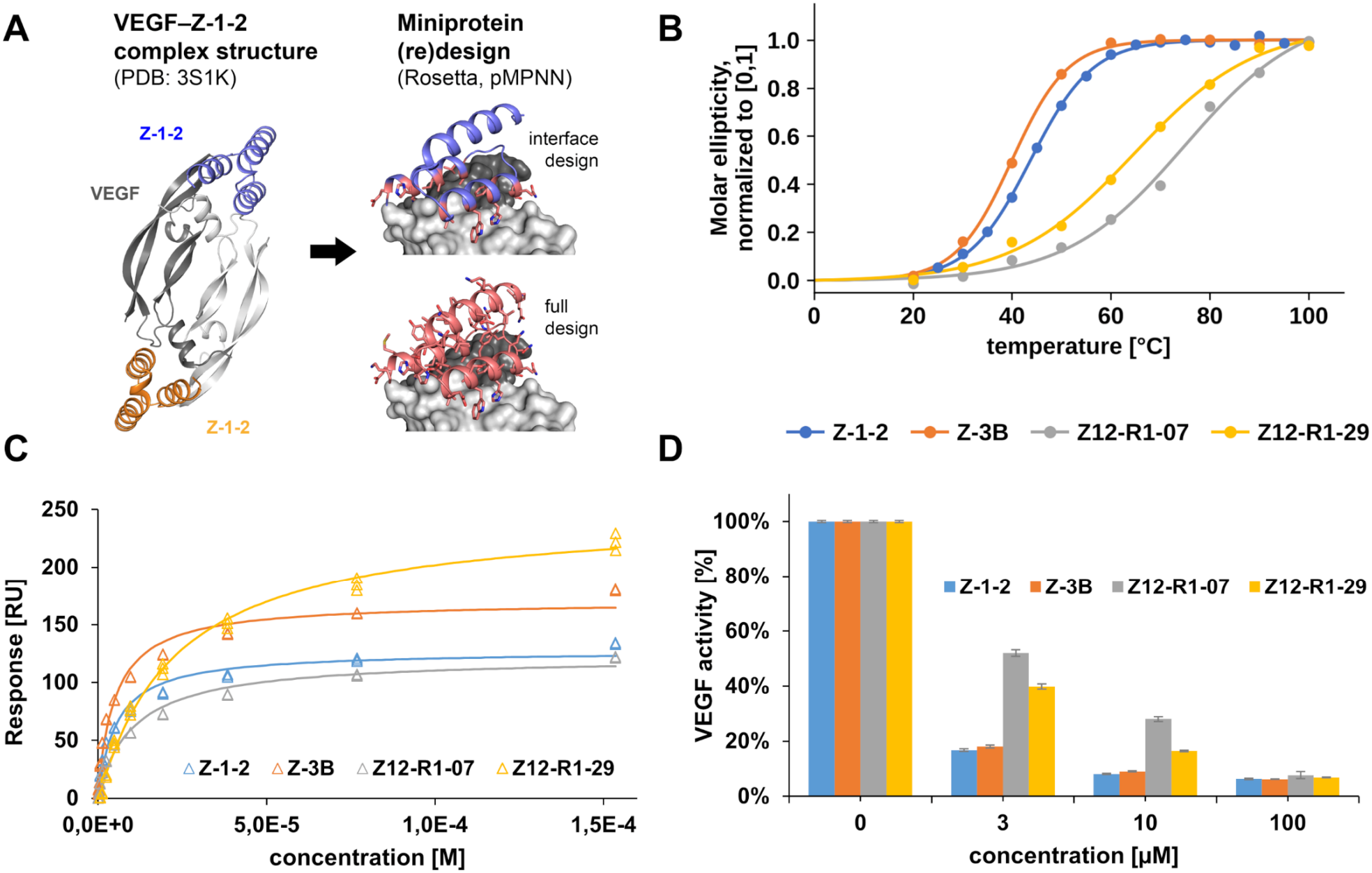
Biophysical and functional characterization of first-generation miniproteins. (A) Overview of the computational protein design strategy. (B) CD thermal denaturation curves of the designed miniproteins. Molar ellipticity was normalized to the range [0, 1] to facilitate comparison. Unnormalized data are shown in **Figure S11**. (C) SPR binding curves. Data points represent three independent measurements, and solid lines indicate least-squares fits to a one-site binding model (Equation 1). (D) VEGF inhibition by the designed miniproteins Z12-R1-07 and Z12-R1-29 compared with the reference proteins Z-1-2 and Z-3B. Bars represent the mean ± standard deviation of two independent measurements.

In the first design approach, we used ProteinMPNN to generate 1,000 sequences by redesigning residues at the VEGF-binding interface, as defined by the crystal structure of the VEGF–Z-1-2 complex (PDB ID: 3S1K). As complementary design approaches, we applied the Rosetta FixBB and FastDesign protocols to the same interface residues, generating another 1,000 designs with each method. The resulting sequences were evaluated using AlphaFold3 structure predictions and Rosetta binding-energy calculations. Designs were filtered based on AlphaFold confidence scores, structural similarity to the crystallographic reference structure, and predicted binding energies. ProteinMPNN consistently yielded more favorable AlphaFold3 confidence and Rosetta interface-energy scores (ddG_separated) than the Rosetta-based design approaches. Consequently, all 82 designs passing the structural filtering criteria originated from ProteinMPNN, whereas none of the Rosetta FixBB or FastDesign candidates met these criteria. To reduce sequence redundancy, the accepted designs were clustered based on sequence similarity using a cutoff of three amino acid differences, yielding 43 clusters. Following visual inspection of representative models, nine sequences from different clusters were selected for experimental testing. An additional variant was generated by restoring the original Phe27 residue in one selected design (L27F) to investigate whether a bulkier aromatic side chain at this position could improve VEGF binding.

In a second approach, we used ProteinMPNN to redesign the entire Z-1-2 sequence, allowing substitutions at all positions. This strategy also permitted mutations outside the VEGF-binding interface that could improve protein stability. Applying the same structural filtering criteria yielded 363 accepted designs. To select a diverse set of sequences, we performed two-step clustering. First, designs were clustered according to their full sequences using a cutoff of ten amino acid differences, yielding 108 clusters. Representative sequences were then clustered according to their interface residues using a cutoff of two amino acid differences, resulting in 21 clusters. Nineteen sequences from distinct clusters were selected for experimental testing. In addition, three variants were generated by introducing L27F substitutions, and two by restoring His28 and Trp32 through the D28H/R32W double substitution.

Altogether, 34 first-round variants, designated Z12-R1-01 to Z12-R1-34, were selected for experimental characterization, including ten interface-focused and 24 whole-scaffold designs. The computationally filtered and clustered designs are listed in **Tables S1** and **S2**, respectively, together with their computational scores. The 34 selected variants were recombinantly expressed and purified, and their VEGF-binding affinities, inhibitory activities, and thermal stabilities were characterized using surface plasmon resonance (SPR), a cell-based VEGF inhibition assay, and circular dichroism (CD) spectroscopy, respectively. Their sequences, physicochemical properties, and expression yields are summarized in **Table S4**, while computational scores and experimental binding and inhibition data are provided in **Table S5**. An alignment of the designed VEGF-interface residues is shown in **Figure S9**. The predicted Rosetta binding energies covered a broad range from −66.1 to −96.5 kcal/mol (**Table S5**).

Among the first-round designs, Z12-R1-07 and Z12-R1-29 showed the most favorable binding and inhibitory activities, approaching those of the reference miniproteins Z-1-2 and Z-3B (**Figures 1B–D** and **S2–S6**). SPR measurements yielded dissociation constants (K_D_) of 11.1 µM for Z12-R1-07 and 22.6 µM for Z12-R1-29, compared with 5.49 µM and 5.27 µM for Z-1-2 and Z-3B, respectively. At a concentration of 10 µM, Z12-R1-07 and Z12-R1-29 reduced the VEGF-induced reporter response to 28% and 17% of the VEGF-only control, respectively, whereas Z-1-2 and Z-3B reduced it to approximately 8% and 9%, respectively (**Figure 1C, D**; **Table S5**). Two additional variants, Z12-R1-27 and Z12-R1-31, showed moderate inhibitory activity, reducing VEGF-induced reporter activity to 47% and 43%, respectively, at a concentration of 10 µM. Notably, both variants retained Trp32 but lacked Ile14, making them promising starting points for investigating whether restoring Ile14 could further improve VEGF binding and inhibition in the second design round.

Importantly, whole-scaffold redesign substantially improved thermal stability. CD thermal denaturation measurements revealed melting temperatures (T_m_) of 74.9 °C, 64.6 °C, and 64.9 °C for Z12-R1-07, Z12-R1-29, and Z12-R1-31, respectively, compared with 43.7 °C and 40.0 °C for the reference miniproteins Z-1-2 and Z-3B (**Figures 1B** and **S11**). Thus, although the first-round designs did not improve VEGF binding affinity, they provided more thermostable scaffolds for further optimization.

Comparison of the first-round sequences and predicted VEGF-binding interfaces identified several residues that could influence binding and inhibitory activity. Notably, Z12-R1-07 retained Ile14, which was substituted in nearly all other designs except Z12-R1-19 (**Figure S9**). In the reference complex, Ile14 contributes to a hydrophobic interface region involving VEGF residues Ile91 and Phe17 (**Figure 2**). Substitution of Ile14 by lysine or glutamine, as observed in Z12-R1-05 and Z12-R1-06, may weaken these hydrophobic contacts. Although these polar residues could potentially interact with VEGF Gln79, their predicted side-chain orientations appear unfavorable for such interactions (**Figure 2A, B**). However, the poor binding and inhibitory activity of Z12-R1-19, which also retains Ile14, indicates that this residue alone is insufficient for effective VEGF recognition.

**Figure 2:**
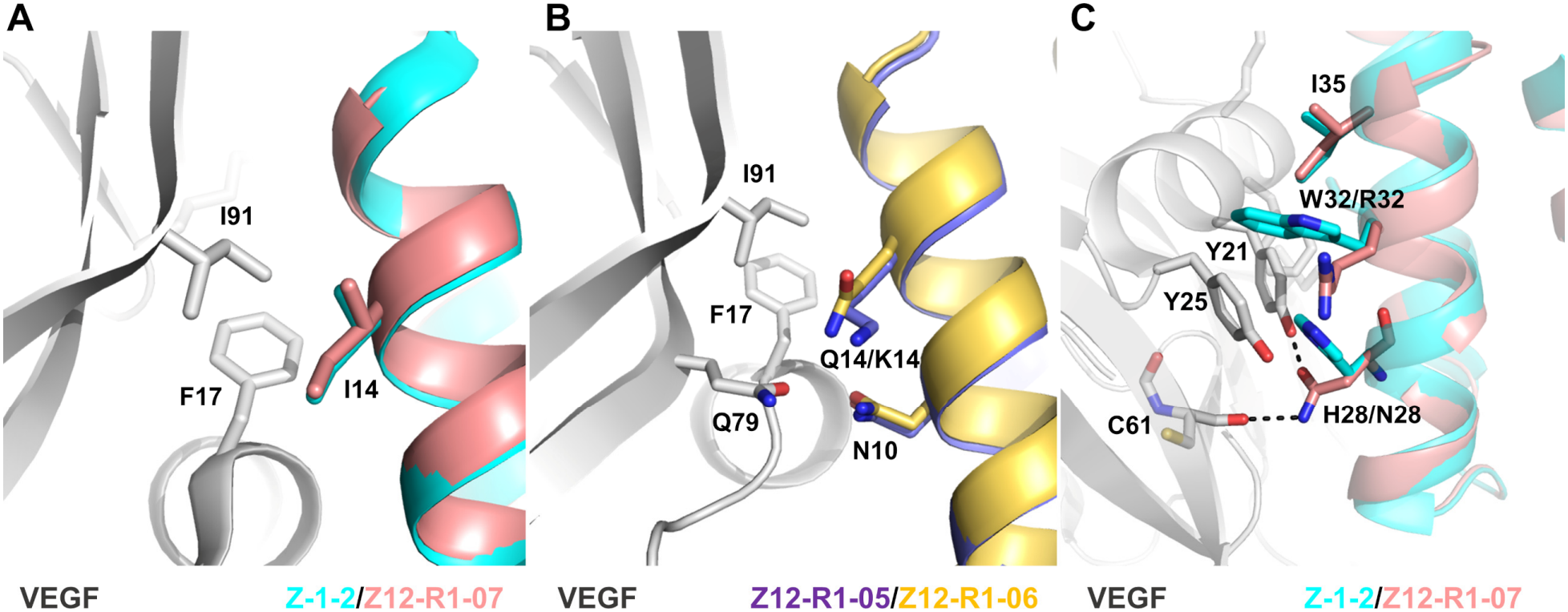
Comparison of interface residues present in Z-1-2 (PDB ID: 3S1K) versus designed miniproteins Z12-R1-05, Z12-R1-06, and Z12-R1-07 (AlphaFold models). Shown are residues at position 14 (A, B) and positions 28 and 32 (C) of the respective miniproteins, together with neighboring residues in VEGF and the miniproteins. Residue numbering follows PDB entry 3S1K.

Another potentially important substitution in Z12-R1-07 is H28N, which may introduce favorable polar contacts with VEGF Tyr10 and the backbone carbonyls of Cys50 and Asn62 (**Figure 2C**). However, other Asn28-containing variants exhibited weak binding and inhibitory activity, suggesting that its contribution depends on the surrounding interface residues.

In contrast, Trp32, which is present in the parental Z-1-2 scaffold, was replaced by arginine in Z12-R1-07 and Z12-R1-29. Trp32 was retained in several other variants, including Z12-R1-27, Z12-R1-31, Z12-R1-34, Z12-R1-13, and Z12-R1-09, which exhibited moderate inhibitory activity despite lacking Ile14 and Asn28 (**Figures S8** and **S9**). Structural models suggest that the aromatic side chain of Trp32 favors hydrophobic packing at the VEGF interface, whereas Arg32, frequently selected by ProteinMPNN, may not establish equally favorable contacts because of its different side-chain geometry and flexibility (**Figure 2C**). Restoring Trp32 therefore represented a promising strategy for further improving the binding properties of Z12-R1-07.

Together, these observations suggested that Ile14, Asn28, and Trp32 contribute to VEGF recognition, although their effects depend on the surrounding sequence context. These residues were therefore prioritized for the rational optimization of selected first-round variants in the second design round.

### Rational second-round design improves VEGF binding affinity and inhibitory activity

Based on the results of the first design round, Z12-R1-07, Z12-R1-27, and Z12-R1-31 were selected for further optimization. Z12-R1-29 was not pursued independently because it had already been generated from Z12-R1-07 by a single L27F substitution during the first design round. Sequence-activity relationships and structural analysis suggested that Ile14, Trp32, Asn28, Phe27, and Lys6 could contribute to VEGF binding (**Figure 3A**). We therefore introduced these residues stepwise into the selected first-round variants (**Figure 3B**). First, Trp32 was restored in Z12-R1-07 (R32W), while Ile14 was reintroduced into Z12-R1-27 and Z12-R1-31 (K14I). Next, we introduced L27F into Z12-R1-07_R32W, H27F into Z12-R1-27_K14I, and H28N into Z12-R1-31_K14I. Finally, D6K and S6K substitutions were introduced into Z12-R1-07_L27F/R32W and Z12-R1-31_K14I/H28N, respectively. This strategy yielded eight second-generation variants, designated Z12-R2-07.1–07.3, Z12-R2-27.1–27.2, and Z12-R2-31.1–31.3 (**Figure 3B**).

**Figure 3.**
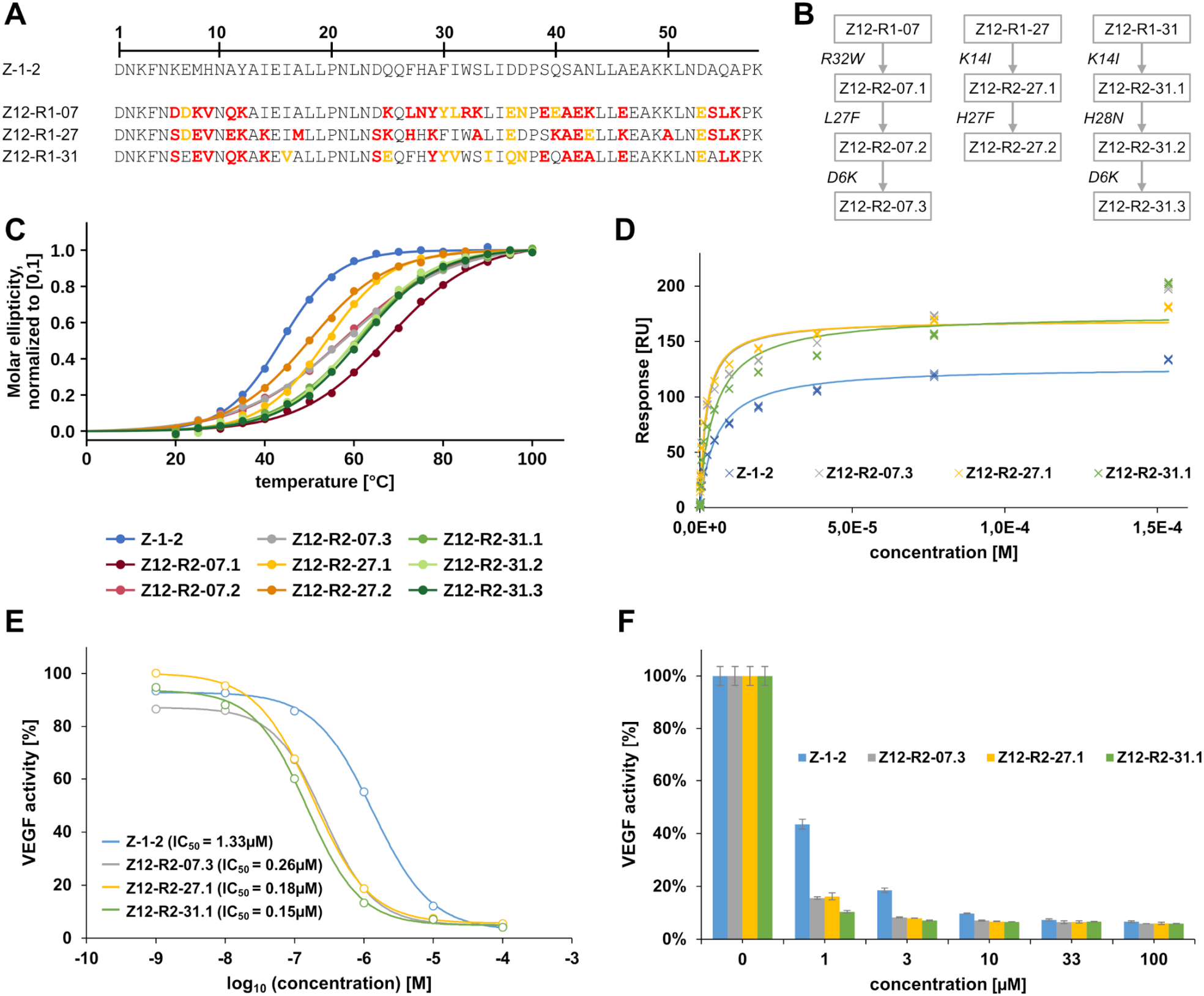
Sequence comparison, rational optimization, and biophysical and functional characterization of second-generation VEGF-binding miniproteins. (A) Multiple sequence alignment of the parental Z-1-2 miniprotein and the first-generation variants Z12-R1-07, Z12-R1-27, and Z12-R1-31. Amino acid sequences are shown without the N-terminal Met and C-terminal His-tag. Residues are colored red or orange to indicate substitutions to dissimilar or similar amino acids, respectively, relative to Z-1-2. (B) Mutational trajectories used to generate second-generation variants. One to three successive substitutions were introduced into the selected first-generation variants to restore specific residues of the parental Z-1-2 scaffold and optimize VEGF binding. The resulting eight second-generation variants, including intermediate designs, were designated Z12-R2-07.1–07.3, Z12-R2-27.1–27.2, and Z12-R2-31.1–31.3. (C) CD thermal denaturation curves of the second-generation variants compared with Z-1-2. Molar ellipticity was normalized to the range [0, 1] to facilitate comparison. Unnormalized data are shown in **Figure S12**. (D) SPR binding curves derived from sensorgrams for the selected second-generation variants Z12-R2-07.3, Z12-R2-27.1, and Z12-R2-31.1 compared with Z-1-2. Data points represent individual measurements (n = 3), and solid lines indicate least-squares fits to the one-site binding model (Equation 1). (E) Concentration-dependent VEGF inhibition by the selected second-generation variants compared with Z-1-2. Data points represent mean values (n = 2), and solid lines indicate least-squares fits to a logistic regression model (Equation 3). (F) VEGF inhibitory activities at the indicated miniprotein concentrations. Bars represent the mean ± standard deviation of two independent measurements (n = 2).

CD thermal denaturation measurements showed that the second-generation variants retained high thermal stability, with T_m_ values ranging from 50.0 °C for Z12-R2-27.2 to 67.7 °C for Z12-R2-07.1 (**Figures 3C** and **S12**). Although their thermal stabilities were generally lower than that of the most stable first-round variant Z12-R1-07 (T_m_ = 74.9 °C), all second-generation variants remained more stable than Z-1-2 and Z-3B (T_m_ = 43.7 °C and 40.0 °C, respectively).

SPR measurements revealed that all eight second-generation variants bound VEGF with low-micromolar affinities, outperforming their respective first-round parent variants (**Figures 3D**, **4A**, and **S10**). Five of the eight variants also exhibited higher binding affinities than Z-1-2 and Z-3B, which had K_D_ values of 5.49 µM and 5.27 µM, respectively. The highest affinities were observed for Z12-R2-07.3 and Z12-R2-27.1, with K_D_ values of 2.27 µM and 2.30 µM, respectively. Z12-R2-31.1 showed an affinity comparable to Z-1-2 (K_D_ = 5.57 µM), whereas Z12-R2-31.2 and Z12-R2-31.3 exhibited higher K_D_ values of 17.0 µM and 8.79 µM, respectively (**Figure 4A**, **Table 1**).

**Figure 4.**
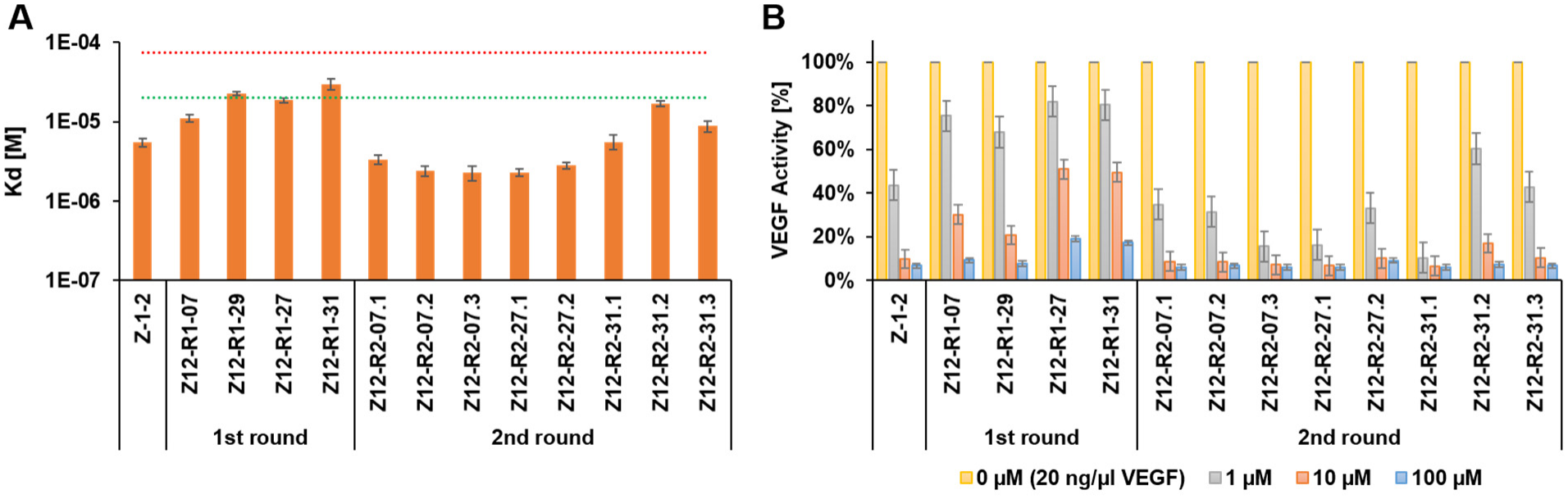
Comparison of VEGF-binding affinities and inhibitory activities of first- and second-generation Z-1-2-derived miniproteins. (A) Dissociation constants (K_D_) of first- and second-generation miniproteins compared with the parental Z-1-2 scaffold, determined by steady-state affinity fitting of SPR data. Red and green dashed lines indicate K_D_ thresholds of 75 µM and 20 µM, respectively. Bars represent the mean ± standard deviation (n = 3). (B) Residual VEGF activity following treatment with the indicated concentrations of first- and second-generation miniproteins compared with Z-1-2. VEGF activity was measured using a luciferase reporter assay in KDR/NFAT-RE HEK293 cells stimulated with 20 ng/mL VEGF. Bars represent the mean ± standard deviation (n = 2).

**Table 1:** Biophysical properties and VEGF inhibitory activity of Z-1-2-derived miniproteins. T_m_, K_D_, IC_50_ values and residual VEGF activity at 10 µM inhibitor concentration for the reference, first- and second-generation miniproteins. IC_50_ values are omitted where insufficient data prevented reliable determination.

|  | **T<sub>m</sub> (°C)** | **K<sub>D</sub> (µM)** | **IC<sub>50</sub> (µM)** | **VEGF activity (%) at 10µM** |
|---|---|---|---|---|
| Z-1-2 | 43.7 | 5.49 | 1.33 | 8 |
| Z-3B | 40.0 | 5.27 | n.d.<sup>a</sup> | 9 |
| Z12-R1-07 | 74.9 | 11.1 | n.d. | 28 |
| Z12-R1-27 | n.d. | 18.6 | n.d. | 47 |
| Z12-R1-29 | 64.6 | 22.6 | n.d. | 17 |
| Z12-R1-31 | 64.9 | 29.9 | n.d. | 43 |
| Z12-R2-07.1 | 67.7 | 3.34 | 0.69 | 9 |
| Z12-R2-07.2 | 57.7 | 2.40 | 0.56 | 8 |
| Z12-R2-07.3 | 58.1 | 2.27 | 0.26 | 7 |
| Z12-R2-27.1 | 53.9 | 2.30 | 0.18 | 7 |
| Z12-R2-27.2 | 50.0 | 2.80 | 0.69 | 10 |
| Z12-R2-31.1 | 60.8 | 5.57 | 0.15 | 7 |
| Z12-R2-31.2 | 60.4 | 17.0 | 3.00 | 17 |
| Z12-R2-31.3 | 61.5 | 8.79 | 1.14 | 10 |

<sup>a</sup> n.d. not determined

The improvements in VEGF binding generally translated into enhanced inhibitory activity. Dose-response measurements were performed over an expanded concentration range of 1 nM to 100 µM, enabling reliable determination of IC_50_ values for the second-generation variants. In contrast, the more limited concentration series used for the first-round variants did not allow robust IC_50_ estimation. The strongest inhibition was observed for Z12-R2-31.1, Z12-R2-27.1, and Z12-R2-07.3, with IC_50_ values of 0.15, 0.18, and 0.26 µM, respectively, compared with 1.33 µM for the parental Z-1-2 scaffold (**Figures 3E, F** and **4B**; **Table 1**). These values correspond to approximately 8.9-, 7.4-, and 5.1-fold improvements in inhibitory potency, respectively. Notably, Z12-R2-31.1 exhibited the highest inhibitory potency despite having a VEGF-binding affinity comparable to that of Z-1-2. Thus, although binding affinity and inhibitory potency generally correlated, the relationship was not uniform across variants, suggesting that factors beyond equilibrium affinity contribute to functional VEGF inhibition.

Overall, the second round of rational optimization substantially improved VEGF binding and inhibitory activity while preserving the enhanced thermal stability achieved through computational redesign of the Z-1-2 scaffold.

### Crystal structures confirm conservation of the VEGF-binding mode in redesigned miniproteins

To validate the designed VEGF-binding modes, we determined the crystal structures of VEGF in complex with two of the most potent second-generation variants, Z12-R2-07.3 and Z12-R2-31.1.

The VEGF×Z12-R2-07.3 and VEGF×Z12-R2-31.1 complexes both crystallized in the tetragonal space group P4₁2₁2 and diffracted to resolutions of 2.15 and 2.26 Å (**Table S6**), respectively. Both structures revealed the expected compact three-helix bundle architecture of the designed miniproteins. In each complex, two miniprotein molecules were bound to the VEGF dimer, primarily through their first two α-helices (**Figure 5A, C**).

**Figure 5.**
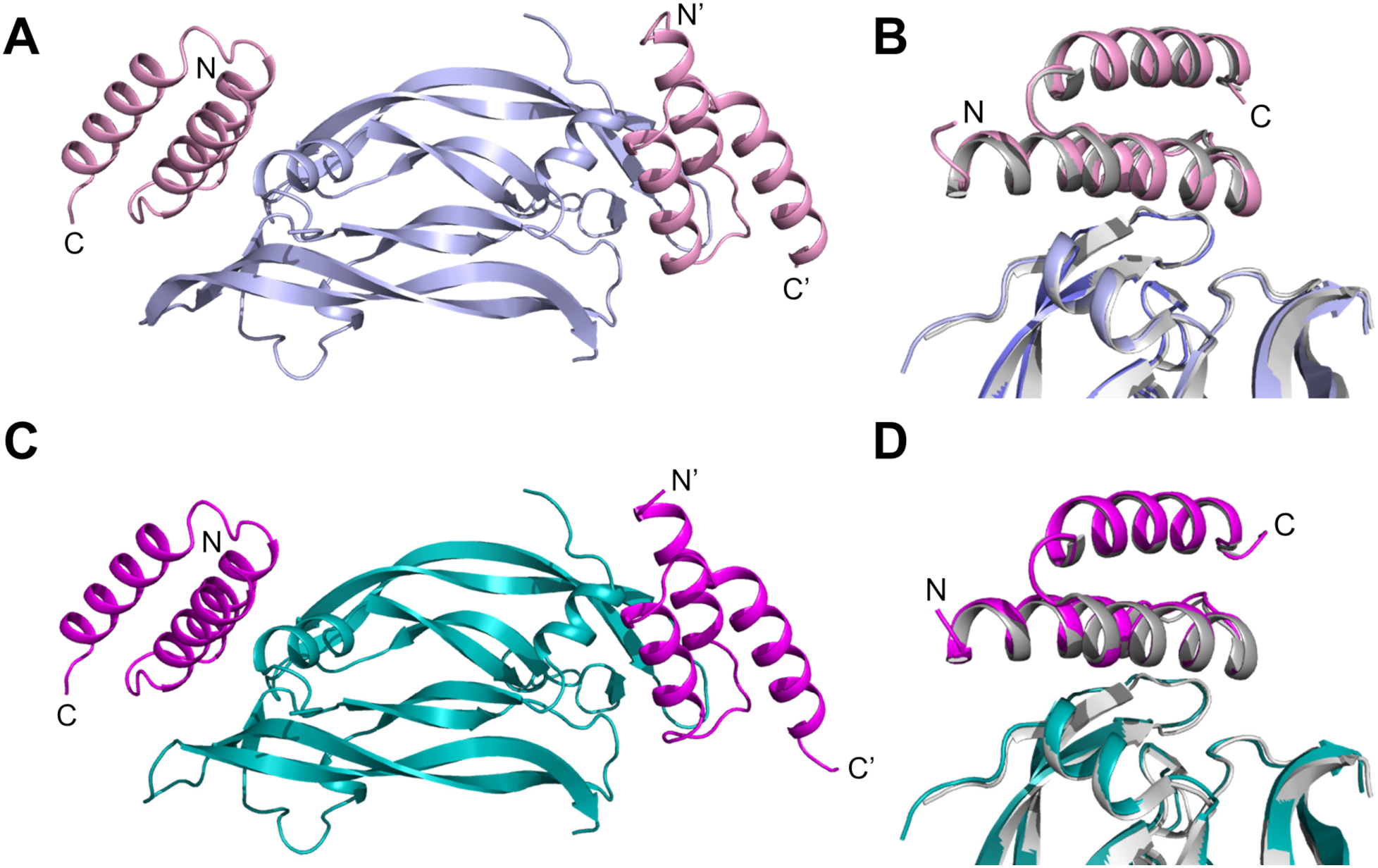
VEGF structures in complex with Z-1-2, Z12-R2-07.3 and Z12-R2-31.1. The crystal structure of VEGF×Z12-R2-07.3 (A) and VEGF×Z12-R2-31.1 (C) are shown. The structures were superimposed with VEGF×Z-1-2 (PDB ID: 3S1K) based on the Cα coordinates of the heterodimeric complex. (B, D). Complexes are color-coded. Z12-R2-07.3 is shown in light pink with VEGF in light blue (A, B). Z12-R2-31.1 is presented in magenta with VEGF in teal (C, D). The 3S1K structure is shown in grey (B, D). N and C indicate the N- and C-termini of one miniprotein, whereas Nʹ and Cʹ indicate the corresponding termini of the second miniprotein.

We compared the engineered complexes with the previously reported VEGF×Z-1-2 complex structure (PDB: 3S1K). Structural superposition yielded root-mean-square deviations (RMSDs) of 0.430 Å and 0.533 Å for the VEGF×Z12-R2-07.3 and VEGF×Z12-R2-31.1 complexes, respectively, relative to the refence structure. Most backbone deviations occurred in loop regions of the miniproteins and minor shifts in the VEGF β-strands (**Figure 5B, D**).

The redesigned miniproteins also closely matched the reference binder Z-1-2, with RMSDs of 0.302 Å for Z12-R2-07.3 and 0.364 Å for Z12-R2-31.1. Structural differences were primarily localized to loop regions, while the overall three-helix architecture remained well conserved. These structures confirm that the redesigned miniproteins preserve the parental scaffold architecture and VEGF-binding mode, providing a structural basis for investigating how the introduced substitutions influence VEGF recognition.

### Molecular dynamics simulations reveal comparable VEGF-binding energetics for miniproteins

The crystal structures of the VEGF×Z-1-2 and VEGF×Z12-R2-31.1 complexes, together with homology models of the VEGF×Z12-R2-07.3 and VEGF×Z12-R2-27.1 complexes generated using the VEGF×Z12-R2-31.1 structure as a template, were subjected to 800-ns all-atom molecular dynamics (MD) simulations. All miniproteins remained bound to VEGF throughout the simulations and no dissociation was observed.

VEGF-binding energetics were evaluated by MM/GBSA. The method captures molecular interactions and solvation contributions but does not reliably estimate conformational entropy. The per-residue decomposition for Z-1-2 identified several residues in the first and second α-helices as major contributors to binding (**Figure 6A**). In particular, Lys6, Asn10, Ile14, Ala17, Leu18, Pro20, Gln25, Phe27, His28, Ile31, Trp32, and Ile35 each contributed more than -1.0 kcal mol^-^¹ to the calculated MM/GBSA binding energy.

**Figure 6:**
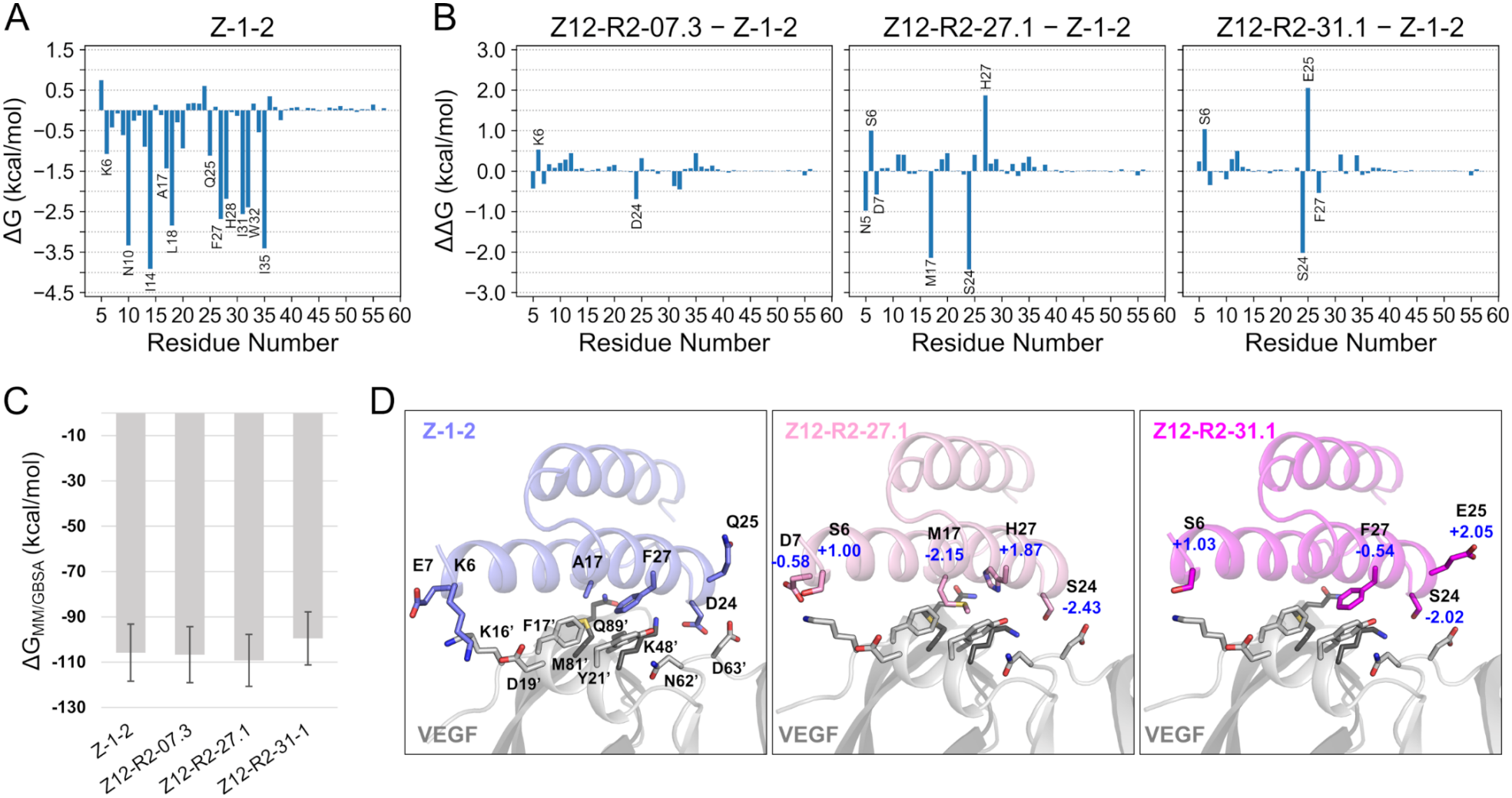
MM/GBSA analysis of anti-VEGF miniproteins. (A) Per-residue MM/GBSA contributions to the binding free energy of Z-1-2 (left), with residues contributing less than -1.0 kcal mol^-^¹ labeled. (B) Differences in per-residue MM/GBSA energies (ΔΔG) between Z-1-2 and the variants Z12-R2-07.3, Z12-R2-27.1, and Z12-R2-31.1. Residues with |ΔΔG| > 0.5 kcal mol-¹ are labeled. (C) Total MM/GBSA binding energies of Z-1-2, Z12-R2-07.3, Z12-R2-27.1, and Z12-R2-31.1, shown as mean ± standard deviation. A total of 2,000 configurations were analyzed for each miniprotein. (D) Close-up views of the miniprotein-VEGF binding interfaces for Z-1-2, Z12-R2-27.1, and Z12-R2-31.1. In Z12-R2-27.1 and Z12-R2-31.1, residues with changes in per-residue MM/GBSA energy exceeding ±0.5 kcal mol^-^¹ are shown as sticks and labeled with their corresponding ΔΔG values. The corresponding wild-type residues in Z-1-2 are also shown as sticks and labeled. Residue numbering follows that of PDB entry 3S1K.

Differences in per-residue MM/GBSA energies between Z-1-2 and the redesigned miniproteins Z12-R2-07.3, Z12-R2-27.1, and Z12-R2-31.1 are shown in **Figure 6B**. Z12-R2-07.3 exhibited no substantial changes relative to Z-1-2, whereas several mutation-associated energetic differences were observed for Z12-R2-27.1 and Z12-R2-31.1. Nevertheless, the total MM/GBSA binding energies remained broadly comparable among Z-1-2 (−105.8 ± 12.6 kcal mol^-^¹), Z12-R2-07.3 (−106.7 ± 12.3 kcal mol^-^¹), Z12-R2-27.1 (−109.2 ± 11.5 kcal mol^-^¹), and Z12-R2-31.1 (−99.5 ± 11.7 kcal mol^-^¹) (**Figure 6C**). The comparable energies reflected a balance of favorable and unfavorable substitutions, particularly in Z12-R2-27.1 and Z12-R2-31.1.

The K6S substitution impaired the per-residue binding energy by +1.00 kcal mol^-^¹ in Z12-R2-27.1 and +1.03 kcal mol^-^¹ in Z12-R2-31.1 (**Figure 6D**). By contrast, the D24S substitution improved the calculated binding energy by -2.43 kcal mol^-^¹ in Z12-R2-27.1 and -2.02 kcal mol^-^¹ in Z12-R2-31.1. Additional favorable substitutions in Z12-R2-27.1 included E7D (−0.58 kcal mol^-^¹) and A17M (−2.15 kcal mol^-^¹), whereas F27H resulted in an unfavorable change of +1.87 kcal mol^-^¹. In Z12-R2-31.1, Q25E produced an unfavorable change of +2.05 kcal mol^-^¹ (**Figure 6D**). Some energetic changes were also observed for nonmutated residues, including Asn5 in Z12-R2-27.1 (−0.98 kcal mol^-^¹) and Phe27 in Z12-R2-31.1 (−0.54 kcal mol^-^¹), possibly reflecting mutation-induced differences in the conformational dynamics or interaction networks of these miniproteins relative to Z-1-2.

Overall, the MD simulations showed that all four miniproteins remained stably bound to VEGF. Although individual substitutions altered residue-level binding energies, favorable and unfavorable contributions largely compensated, resulting in comparable total MM/GBSA energies. Thus, the improved inhibitory activities of the second-generation miniproteins cannot be explained by stronger calculated interactions, suggesting that other factors, such as entropic effects, may contribute to their enhanced activity.

### Redesigned miniproteins exhibit more favorable binding entropy and reduced conformational flexibility

To investigate the thermodynamics of VEGF binding, we performed SPR measurements at temperatures ranging from 10 to 35 °C and determined the temperature dependence of the K_D_ values for Z-1-2 and the three second-generation variants Z12-R2-07.3, Z12-R2-27.1, and Z12-R2-31.1 (**Figure 7A**). Binding enthalpy (ΔH) and entropy (ΔS) were estimated by van’t Hoff analysis, plotting ln K_D_ against reciprocal temperature (1/T) and determining ΔH and ΔS from the slope and intercept, respectively (**Figure 7B**). The Gibbs free energy of binding was calculated using ΔG = ΔH − TΔS.

**Figure 7.**
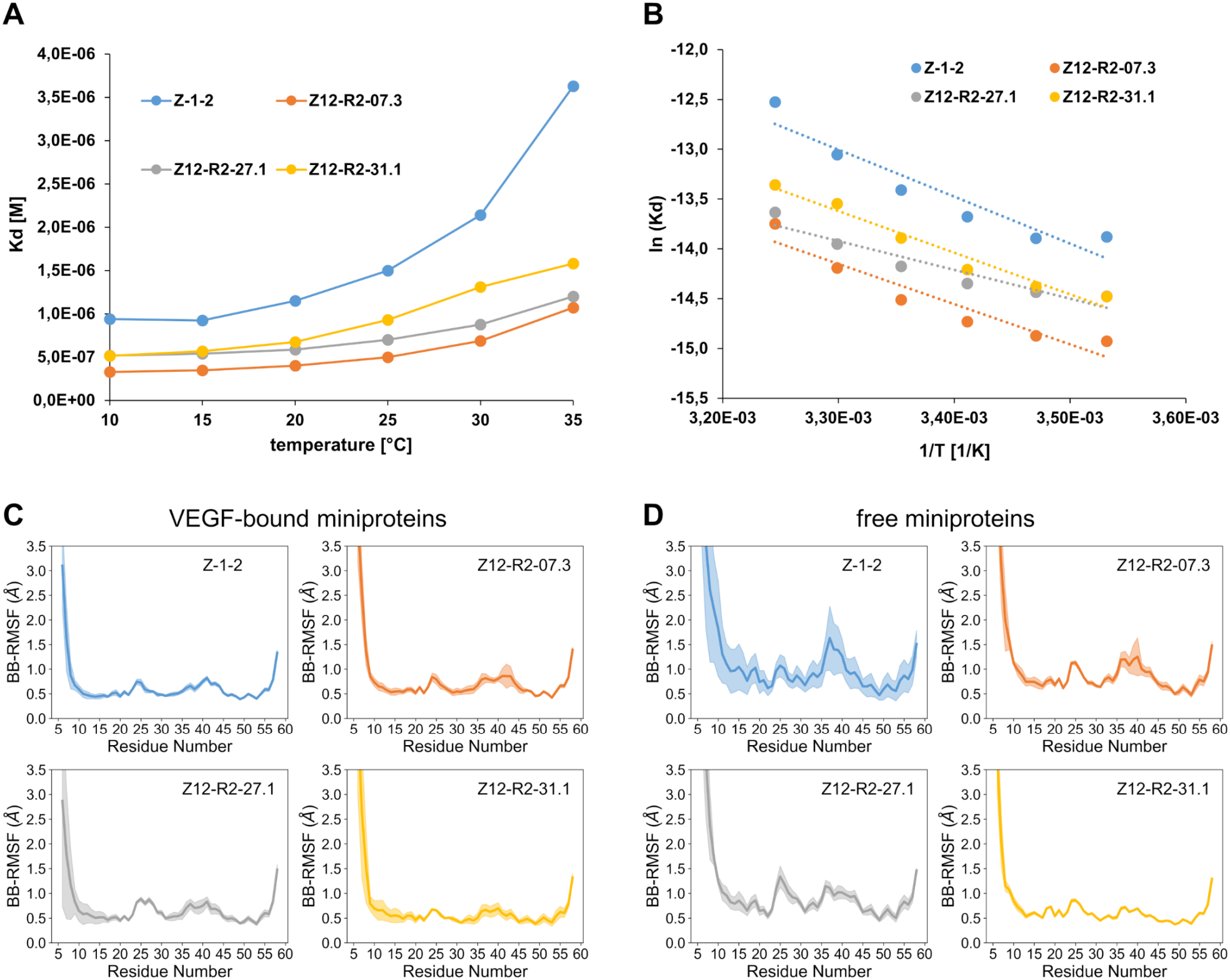
Thermodynamic analysis of VEGF binding and conformational flexibility of miniproteins. (A) K_D_ of VEGF -binding miniproteins at the indicated temperatures determined by SPR. (B) van’t Hoff analysis of the temperature-dependent binding affinities to determine the ΔH and ΔS contributions to binding (**Table 2**). Solid lines represent linear fits to the data (Equation 2). (C, D) Residue-wise root-mean-square fluctuation (RMSF) profiles of Z-1-2, Z12-R2-07.3, Z12-R2-27.1, and Z12-R2-31.1 in the VEGF-bound (C) and unbound (D) states, calculated for backbone heavy atoms (N, Cα, and C). Solid lines represent the mean across two independent simulation replicates with two miniprotein copies each for the bound state (C), and four independent replicates for the unbound state (D). Shaded areas indicate the standard deviation.

**Table 2:** Thermodynamic parameters of VEGF binding derived from van’t Hoff analysis of temperature-dependent SPR measurements.

|  | ΔH (kJ mol<sup>-1</sup>) | ΔS (J mol<sup>-1</sup> K<sup>-1</sup>) | -TΔS (kJ mol<sup>-1</sup>) | ΔG (kJ mol<sup>-1</sup>) |
|---|---|---|---|---|
| Z-1-2 | -39.24 | -21.38 | 6.37 | -32.87 |
| Z12-R2-07.3 | -33.55 | 6.94 | -2.07 | -35.62 |
| Z12-R2-27.1 | -24.01 | 36.52 | -10.89 | -34.90 |
| Z12-R2-31.1 | -34.81 | -1.63 | 0.48 | -34.32 |

The van’t Hoff plots were approximately linear for all four miniproteins (R² = 0.89–0.96), supporting the approximation of temperature-independent ΔH and ΔS over the investigated range. The resulting thermodynamic parameters are summarized in **Table 2**. The parental Z-1-2 exhibited a favorable binding enthalpy (ΔH = -39.24 kJ mol⁻¹) but an unfavorable entropy change (ΔS = -21.38 J mol⁻¹ K⁻¹), resulting in a binding free energy of ΔG = -32.87 kJ mol⁻¹. In contrast, the redesigned variants Z12-R2-07.3, Z12-R2-27.1, and Z12-R2-31.1 showed less favorable binding enthalpies of -33.55, -24.01, and -34.81 kJ mol⁻¹, respectively. However, these enthalpic differences were compensated by favorable entropy changes for Z12-R2-07.3 and Z12-R2-27.1 and an almost negligible entropy change for Z12-R2-31.1. Consequently, all three variants exhibited more favorable binding free energies of -35.62, -34.90, and -34.32 kJ mol⁻¹, respectively. Thus, whereas VEGF binding by Z-1-2 was predominantly enthalpy-driven and opposed by an entropic penalty, the redesigned miniproteins benefited from more favorable entropic contributions.

These thermodynamic differences may be related to the enhanced structural stability and conformational preorganization of the redesigned miniproteins. ProteinMPNN introduced numerous substitutions outside the VEGF-binding interface: of the 22 substitutions in Z12-R2-31.1, seven are located at the interface and 15 in the framework region. Similarly, Z12-R2-07.3 contains six interface and 17 framework substitutions, whereas Z12-R2-27.1 contains eight interface and 15 framework substitutions (**Table S7**). These changes are associated with an increased number of intramolecular salt bridges, ranging from four to six in the redesigned variants compared with only one in Z-1-2 (**Table S8**). Such interactions may contribute to the increased thermal stability and reduced flexibility of the redesigned miniproteins, potentially lowering the conformational entropy penalty upon VEGF binding. Consistent with this interpretation, the van’t Hoff analysis (**Figure 7B**, **Table 2**) and MM/GBSA calculations (**Figure 6**) suggest that the redesigned miniproteins do not necessarily form stronger intermolecular interactions with VEGF than Z-1-2. Instead, their more favorable binding thermodynamics appear to arise primarily from differences in the entropic contributions.

To investigate whether differences in conformational dynamics could contribute to these effects, we calculated residue-wise root-mean-square fluctuations (RMSFs) of the miniprotein backbones from 800-ns MD simulations in the VEGF-bound and unbound states (**Figure 7C, D**). Mean RMSF profiles and standard deviations were calculated across independent simulation replicates and miniprotein copies. In the VEGF-bound state, all four miniproteins exhibited similarly low backbone fluctuations, with RMSF values below 1 Å except at the flexible termini (**Figure 7C**).

In contrast, the unbound miniproteins showed greater conformational flexibility, with RMSF values exceeding 1 Å in several nonterminal regions (**Figure 7D**). Z-1-2 exhibited both higher mean RMSF values and greater variability between simulations than the redesigned variants, indicating larger and more heterogeneous backbone fluctuations. Z12-R2-07.3 and Z12-R2-27.1 showed reduced fluctuations, whereas Z12-R2-31.1 was the most rigid, with RMSF values consistently below 1 Å throughout the nonterminal region.

These results indicate that the redesigned miniproteins are more conformationally restricted in solution while exhibiting backbone dynamics comparable to those of Z-1-2 when bound to VEGF. This observation is consistent with a greater loss of conformational entropy upon binding for Z-1-2 than for the redesigned variants. Although backbone RMSF values do not directly quantify conformational entropy, the MD results support the hypothesis that increased conformational preorganization contributes to the more favorable binding entropy of the redesigned miniproteins. Together, the SPR and MD analyses suggest that reduced conformational flexibility in the unbound state, rather than stronger intermolecular interactions alone, contributes to their improved VEGF-binding properties.

## DISCUSSION

In this study, we used ProteinMPNN-guided sequence redesign, structure prediction, and iterative experimental testing to improve the VEGF-binding miniprotein Z-1-2. While the first design round primarily enhanced thermal stability, rational optimization of selected variants in the second round increased inhibitory potency by up to 8.9-fold. Crystal structures of two second-generation variants confirmed preservation of the characteristic three-helix bundle architecture and VEGF-binding mode despite extensive sequence modifications. These findings demonstrate the potential of deep-learning-guided sequence optimization to enhance the properties of existing protein-binding scaffolds.

Analysis of first-generation variants identified several residues important for VEGF recognition. Ile14 emerged as a key determinant of binding affinity and inhibitory activity, consistent with its hydrophobic interactions with VEGF residues Phe17 and Ile91 and previous findings for Z-domain-derived VEGF binders (Fedorova et al. 2011). Polar or charged substitutions at this position generally impaired binding, although Ile14 alone was insufficient for effective VEGF recognition, as demonstrated by the weak activity of Z12-R1-19. Additional contributions likely arise from Asn28, which may form favorable polar contacts, and Trp32, which supports hydrophobic packing at the interface. Per-residue MM/GBSA analysis confirmed favorable binding contributions from Ile14 and Trp32 and revealed opposing energetic effects of other substitutions (**Figure 6A**). For example, D24S and A17M improved the calculated binding energies, whereas K6S and F27H had unfavorable effects in the respective variants (**Figure 6B, D**). Together, these findings suggest that VEGF recognition depends on a network of interacting residues and compensatory contacts, allowing substantial sequence variation without disrupting the binding mode.

Targeted optimization of these residues in the second design round improved VEGF binding and inhibitory activity while preserving the enhanced thermal stability. Z12-R2-07.3 and Z12-R2-27.1 exhibited approximately 2.4-fold higher binding affinities than Z-1-2 (K_D_ = 2.27 and 2.30 µM, respectively), with IC₅₀ values of 0.26 and 0.18 µM. The most potent variant, Z12-R2-31.1, achieved an IC₅₀ of 0.15 µM, an 8.9-fold improvement over Z-1-2, despite a comparable binding affinity (K_D_ = 5.57 versus 5.49 µM). All three variants also exhibited melting temperatures 10–17°C higher than that of Z-1-2. These improvements, together with the conserved binding mode confirmed by crystallography, demonstrate that targeted sequence optimization can enhance inhibitory potency without compromising structural integrity. The discrepancy between binding affinity and inhibitory potency, particularly for Z12-R2-31.1, further suggests that equilibrium affinity alone does not fully account for functional VEGF inhibition.

Temperature-dependent SPR measurements and MD simulations provided insights into the molecular basis of these improvements. Van’t Hoff analysis showed that VEGF binding by Z-1-2 was predominantly enthalpy-driven (ΔH = -39.24 kJ mol⁻¹), with an unfavorable entropy change (ΔS = -21.38 J mol⁻¹ K⁻¹). In contrast, the redesigned variants exhibited less favorable binding enthalpies but reduced entropic penalties or favorable entropy changes, resulting in more favorable binding free energies. Consistent with the broadly comparable MM/GBSA binding energies, these results suggest that improved VEGF binding does not primarily arise from stronger intermolecular interactions but may instead reflect more favorable entropic contributions.

One possible explanation is increased conformational preorganization of the redesigned miniproteins, reducing the conformational entropy penalty upon binding. Consistent with this hypothesis, MD simulations revealed lower backbone fluctuations in the unbound redesigned variants, particularly Z12-R2-31.1, whereas all four miniproteins exhibited similarly restricted flexibility in their VEGF-bound states. Notably, the three most potent variants contained 15–17 substitutions outside the binding interface (**Table S7**) and formed four to six intramolecular salt bridges, compared with only one in Z-1-2 (**Table S8**). These additional interactions may contribute to increased thermal stability and conformational rigidity, thereby reducing the conformational reorganization required for VEGF binding. However, binding entropy also includes contributions from solvent reorganization and other molecular processes that cannot be captured by backbone RMSF analysis alone. Nevertheless, the combined experimental and computational findings support conformational preorganization as a plausible contributor to the more favorable binding thermodynamics of the redesigned miniproteins.

The Z-1-2-derived miniproteins represent an alternative molecular format to established anti-VEGF therapeutics, although their binding affinities and inhibitory potencies remain substantially lower than those of clinically used agents. Aflibercept, a receptor-Fc fusion protein comprising extracellular domains of VEGFR1 and VEGFR2, has been reported to bind VEGF-A with a K_D_ as low as 0.49 pM and inhibit VEGF-mediated signaling with IC₅₀ values of 16–90 pM. Ranibizumab, a humanized antibody fragment, exhibits reported K_D_ values of 9.2–179 pM and IC₅₀ values of 88–1,140 pM, whereas bevacizumab, a full-length monoclonal antibody, shows K_D_ values of 58–4,456 pM and IC₅₀ values of 500–1,476 pM. Pegaptanib, an RNA aptamer selective for VEGF_165_, inhibits VEGF receptor binding with IC₅₀ values of 0.75–1.4 nM (Fogli et al. 2018). These values illustrate the substantial potency gap between the current miniproteins and established VEGF inhibitors. However, direct quantitative comparisons require caution because reported binding affinities vary considerably with the experimental method, assay configuration, VEGF isoform, and immobilization strategy. For example, SPR measurements of aflibercept, ranibizumab, and bevacizumab have yielded substantially different affinities depending on the assay format, and solution-based measurements have not always reproduced the affinity ranking obtained by SPR (Yang et al. 2014).

The distinct molecular architectures of these inhibitors likely contribute to their different binding properties. Bevacizumab (∼149 kDa) and aflibercept (∼115 kDa) are large, multivalent proteins that can engage VEGF through extensive interaction surfaces, with avidity potentially contributing to binding in suitable assay configurations. Ranibizumab (∼48 kDa) is a monovalent, affinity-matured antibody fragment with a substantially larger binding interface than the approximately 8-kDa Z-1-2-derived miniproteins. In contrast, the latter recognize VEGF through a compact α-helical interface involving a limited number of interaction residues. This smaller interface may constrain the attainable affinity but also offers opportunities for further optimization. The nearly ninefold improvement in inhibitory potency achieved over two design rounds suggests that additional computational affinity maturation, interface redesign, or multivalent binder formats could further enhance VEGF neutralization.

Despite their lower inhibitory potencies, the engineered miniproteins possess several properties that may be advantageous for therapeutic development. Their small molecular size could facilitate tissue penetration, particularly in ocular applications where larger antibody-based therapeutics face diffusion barriers. However, improved tissue penetration may also be accompanied by faster clearance, emphasizing the importance of suitable delivery strategies. The high thermal stability of the redesigned variants may facilitate formulation and storage, although resistance to proteolytic degradation and long-term stability under physiological conditions remain to be established. Furthermore, their efficient recombinant expression in *E. coli* offers a potentially cost-effective production route compared with biologics requiring mammalian expression systems or extensive refolding and purification (Banerjee et al. 2025).

Clinical experience with established anti-VEGF agents also demonstrates that differences in *in vitro* binding affinity do not necessarily translate directly into proportional differences in therapeutic efficacy. For example, randomized clinical trials comparing bevacizumab and ranibizumab in neovascular AMD reported broadly comparable improvements in visual acuity despite differences in their biochemical properties (Comparison of Age-related Macular Degeneration Treatments Trials (CATT) Research Group et al. 2012). Clinical outcomes also depend on treatment regimen, drug exposure, pharmacokinetics, and tissue distribution. These observations suggest that maintaining sufficient VEGF neutralization at the disease site may be as important as maximizing binding affinity. Nevertheless, the substantially lower affinities of the present miniproteins and their unknown ocular pharmacokinetics mean that their therapeutic potential will require further evaluation.

For ocular applications, sustained local delivery could reduce the burden of repeated intravitreal injections (Falavarjani and Nguyen 2013; Luaces-Rodríguez et al. 2020). Hydrogels offer a potential platform for controlled protein release (Espona-Noguera et al. 2018; Li and Mooney 2016; Abasalizadeh et al. 2020; Savić Gajić et al. 2023), and previous studies have demonstrated that engineered microorganisms can produce and release biologically active molecules when incorporated into hydrogel matrices (Sankaran et al. 2019; Sankaran and Del Campo 2019; Bhusari et al. 2023). The compact size and enhanced thermal stability of the redesigned miniproteins may favor their use in such systems. However, this approach would first require establishing efficient extracellular expression, followed by evaluating hydrogel compatibility, release kinetics, and protein stability.

In summary, our study demonstrates that computational redesign of an existing VEGF-binding scaffold can substantially improve inhibitory potency and thermal stability while preserving its overall structure and binding mode. The combination of experimental characterization, structural analysis, and molecular simulations further suggests that enhanced conformational preorganization contributes to the favorable binding properties of the redesigned miniproteins. Although their affinities remain well below those of approved anti-VEGF therapeutics, their compact architecture, high thermal stability, and compatibility with bacterial overexpression, provide a promising basis for further development. Additional affinity maturation and integration with sustained-release delivery systems may ultimately enable new applications of these miniproteins as anti-angiogenic therapeutics.

## MATERIALS AND METHODS

### Chemicals

Synthetic gene fragments (eBlocks) encoding the respective miniproteins were purchased from Integrated DNA Technologies, Inc. Restriction enzymes and buffers used for subcloning were purchased from New England Biolabs. Prepacked protein-purification columns were obtained from Cytiva. Chemicals for preparing buffers were obtained from Roth or Sigma Aldrich. The Biacore CM5 sensor chip used for SPR was purchased from Cytiva. The VEGF bioassay was obtained from Promega and bevacizumab from AssayGenie. ExpiFectamine™ 293 Transfection Kit was purchased from Thermo Fisher Scientific.

### VEGF miniprotein binder design calculations

The crystal structure of the dimeric receptor-binding domain of VEGF-A (corresponding to residues 218-313 of VEGF189, Uniprot ID P15692) in complex with the Z-domain-derived VEGF binder Z-1-2 was downloaded from the Protein Data Bank (PDB ID: 3S1K; (Fedorova et al. 2011)). The resulting complex was energy-minimized using the Rosetta ref2015 energy function (Alford et al. 2017), optimizing all side chain degrees of freedom while applying harmonic constraints to the protein backbone atoms. Four design experiments were subsequently performed using the minimized VEGF×Z-1-2 complex structure, each generating 1,000 output sequences. The first two experiments used the Rosetta FixBB or Rosetta FastDesign protocols (Leman et al. 2020), respectively, to redesign residues at the interface with VEGF: Lys6, Glu7, His9, Asn10, Ala13, Ile14, Ala17, Leu18, Leu19, Pro20, Asp24, Gln25, Phe27, His28, Ile31, Trp32, Leu34, and Ile35. The third experiment used ProteinMPNN (Dauparas et al. 2022) to redesign the same interface residues while keeping all other positions fixed. Finally, the fourth design experiment used ProteinMPNN for whole-scaffold redesign, allowing all Z-1-2 residues to be changed to any other amino acid except cysteine. All Rosetta calculations were performed using Rosetta version 3.14 (Leman et al. 2020) with independent random seeds. ProteinMPNN calculations were performed using the implementation available at: https://github.com/dauparas/ProteinMPNN with the v_48_020 model weights, a backbone noise level of 0 Å, and a sampling temperature of 0.1.

### In silico filtering of designed miniproteins

To select promising designs for experimental testing, the following computational filtering and clustering procedure was applied:

1. AlphaFold3 (Abramson et al. 2024) (downloaded from: https://github.com/google-deepmind/alphafold) was used to predict the VEGF-miniprotein complex structure for each designed sequence. Only designs meeting the following criteria were retained:

1. Mean Cɑ-atom pLDDT ≥ 90 for the entire complex.
2. Mean Cɑ-atom pLDDT ≥ 85 for the miniprotein.
3. Miniprotein backbone atom RMSD < 1.3 Å relative to the VEGF×Z-1-2 cystallographic reference structure after 3D alignment of VEGF.
2. For the accepted AlphaFold3 models, the binding energy score between VEGF and the miniprotein (dG_separated) and binding energy density (dG_separated / dSASA) were calculated using the Rosetta InterfaceAnalyzer protocol.
3. To reduce redundancy, accepted designs were clustered by sequence similarity, using a cutoff of 2 amino acid differences for the interface-focused designs (1st to 3rd design experiment) and 10 amino acid differences for the whole-scaffold designs (4th design experiment). This procedure yielded 43 clusters from interface-focused design and 108 clusters from whole-scaffold design. The corresponding sequences and computational scores are provided in **Tables S1** and **S2**, respectively.
4. From each cluster, the model with the best dG_separated score or AlphaFold3 ranking score was selected and visually analyzed in PyMOL (The PyMOL Molecular Graphics System, Version 2.5.4, Schrödinger, LLC). Models were inspected for favorable side-chain packing at the VEGF-miniprotein interface and the presence of potential salt bridges and hydrogen bond interactions.
5. The models, which passed the visual quality check, were subjected to a second round of clustering based on the interface residue positions, using a sequence difference cutoff of 3 amino acids. Finally, from the obtained clusters, up to two miniprotein sequences per cluster were selected for experimental testing, resulting in 10 sequences from interface-focused design and 24 sequences from whole-scaffold design. A graphical overview of the computational design and filtering workflow is provided in **Figure S1**.

### Expression and purification of miniproteins and VEGF

Gene fragments encoding the respective miniproteins (**Table S3**) were assembled into a pET26b+ plasmid using the Gibson Assembly Master Mix from New England Biolabs. Gene sequences were verified by Sanger sequencing. Recombinant miniproteins were expressed in *E. coli* BL21 (DE3) cells transformed with the respective plasmid DNAs.

For preparative expression of Z-1-2 and Z-3B, 1 L of LB-medium supplemented with 30 µg/mL kanamycin was inoculated with a preculture of the respective strain. Bacterial cultures were cultivated at 37°C, with shaking at 220 rpm until an OD_600_ (optical density at 600 nm) of 0.6 was reached. At this point, expression was induced with 1 mM IPTG. Expression was continued for 4 h at 30 °C for Z-1-2 and at 37 °C for Z-3B. Z-1-2 variants were expressed under the same conditions described for Z-1-2 using 0.5 L of LB or TB medium.

Cells were harvested by centrifugation at 6,000 × g for 30 min and stored frozen until lysis. Cell pellets were resuspended in lysis buffer (20 mM Tris, pH 8.0, 0.5 M NaCl) supplemented with 2.5 mM MgCl₂, 5 µg/mL DNase I (Roche), and 250 µg/mL lysozyme. Cells were lysed by sonication, and the clarified lysate was loaded onto a 5-mL HiTrap chelating Ni²⁺ affinity column (Cytiva) previously equilibrated with binding buffer (20 mM Tris-HCl, pH 8.0, 0.5 M NaCl, 20 mM imidazole). After sample loading, the column was washed with 20 column volumes of binding buffer, followed by an additional washing step with 40 mM imidazole before elution with binding buffer containing 500 mM imidazol. Protein-containing fractions were pooled and concentrated to approximately 2 mL using 15-mL Amicon centrifugal filters (Merck Millipore) with cellulose membranes and a molecular weight cutoff (MWCO) of 3 kDa. The samples were further purified by size-exclusion chromatography (SEC) on a Superdex 75 pg 16/600 column (Cytiva) using SEC buffer (20 mM Tris-HCl, pH 7.5, 150 mM NaCl). Purified proteins were concentrated, aliquoted, flash-frozen in liquid nitrogen, and stored at -80 °C until use. Protein purity was verified by SDS-PAGE.

For crystallization studies, VEGF (G214–D315) was expressed in Expi293F™ cells using the Expi293™ Expression System. Cells were cultured in 30 mL of Expi293™ Expression Medium and transfected at a density of 4.5–5.5 × 10⁶ viable cells/mL with a viability of 95–99%. Plasmid DNA (1.0 µg/mL of culture) was complexed with ExpiFectamine™ 293 in Opti-MEM™ I, incubated for 10–20 min at room temperature, and subsequently added to the cells. Cultures were maintained at 37 °C with shaking under 8% CO₂, and ExpiFectamine™ 293 Transfection Enhancers 1 and 2 were added 18–22 h after transfection. Culture supernatants containing secreted VEGF were harvested 5–7 days after transfection by centrifugation at 6,000 × g for 45 min. VEGF was purified by Twin-Strep affinity chromatography and eluted with 2.5 mM desthiobiotin, followed by size-exclusion chromatography in 20 mM Tris-HCl (pH 7.5) and 150 mM NaCl.

### CD spectroscopy

Circular dichroism (CD) measurements were performed using a J-1500 spectropolarimeter. Protein samples were prepared at concentrations of 0.015 or 0.03 mg/mL in 10 mM potassium phosphate buffer (pH 7.4) containing 50 mM Na_2_SO_4_. Far-UV CD spectra were recorded over a wavelength range of 260 to 190 nm using a Spectrosil cuvette with a 10 mm path length (21/10/Q/10/CD). Thermal unfolding was monitored by recording the CD signal at 222 nm during heating from 20 to 100 °C at a heating rate of 1 °C/min.

### Surface Plasmon Resonance measurements

Surface plasmon resonance (SPR) measurements were performed using a Biacore T200 instrument (Cytiva). VEGF165 (Promega) was immobilized at a concentration of 10 µg/mL on a Series S Sensor Chip CM5 (Cytiva) using 1-Ethyl-3-(3-dimethylaminopropyl) carbodiimide hydrochloride (EDC) for covalent binding to an Amine Coupling Kit (Cytiva). Immobilization was performed in 10 mM potassium acetate buffer (pH 5.5) containing 0.05% (w/w) Tween 20, aiming for an immobilization level of 650. For affinity measurements, miniprotein concentrations ranging from 153.6 µM to 75 nM were prepared by an 11-step, twofold serial dilution in SEC buffer. Measurements were performed in multi-cycle kinetic mode at a flow rate of 30 µL/min, with HBS-EP as the running buffer. Each measurement cycle consisted of a 60-s analyte injection, a 60-s dissociation phase, two 15-s regeneration pulses with 10 mM glycine (pH 2.0), and a final stabilization period of 30 s. If steady state was not reached after 60 s, the injection time was extended to 120 s. Each concentration was measured in triplicates. Sensorgrams were double-referenced by subtracting both the nonspecific response from a reference flow cell without immobilized VEGF and the blank response from SEC buffer injections. Data were analyzed using Biacore T200 Evaluation Software 3.2. For steady-state affinity fitting, response values were determined over a 5-s window positioned 4 s before the end of each analyte injection. The equilibrium dissociation constant (K_D_) was determined by fitting the equilibrium response as a function of analyte concentration according to equation (1):

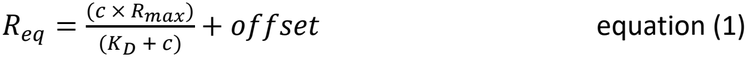

where *R_eq_* is the equilibrium response, *R_max_* is the maximum binding capacity of the sensor surface, *K_D_* is the equilibrium dissociation constant, *c* is the analyte concentration, and offset represents the response at zero analyte concentration.

### Temperature-Dependent SPR Measurements

Temperature-dependent SPR measurements were performed as described above for SPR affinity determination, except those measurements were conducted in duplicate at temperatures ranging from 10 to 35 °C in increments of 5 °C. The temperature dependence of K_D_ was analyzed using the van’t Hoff equation:

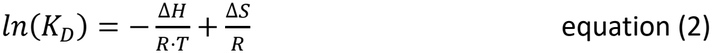

where Δ*H* and Δ*S* represent the standard binding enthalpy and entropy, respectively, *R* is the universal gas constant, and *T* is the absolute temperature in Kelvin. Δ*H* and Δ*S* were determined from the slope and intercept of a linear fit of ln K_D_ versus 1/*T*, respectively. The Gibbs free energy of binding (Δ*G*) at 298.15 K was calculated as Δ*G* = Δ*H* − *T*Δ*S*.

### Functional bioassay for anti-VEGF activity

The inhibitory activity of the miniprotein variants was assessed using the VEGF Bioassay (Promega), prequalified for reproducibility according to ICH guidelines. This cell-based bioluminescence assay uses genetically engineered HEK cells that express luciferase in response to VEGF-mediated activation of VEGF receptor 2 (VEGFR2). A VEGF dilution series ranging from 1 µg/mL to 0.15 ng/mL confirmed concentration-dependent luciferase induction. For inhibition experiments, VEGF was used at a final concentration of 20 ng/mL, corresponding to its EC_80_. Experiments were performed in 96-well plates seeded with 40,000 cells per well. For inhibition screening of the first-generation variants, VEGF was mixed with the miniprotein variants at final concentrations of 3, 10, and 100 µM and added to the cells. For the second-generation variants, additional dose–response curves were recorded over a miniprotein concentration range of 10⁻⁹ to 10⁻⁴ M. Bevacizumab (AssayGenie) at final concentrations of 0.02, 0.2, and 2 µg/mL served as a positive inhibition control, while SEC buffer without miniprotein served as a negative control. All measurements were performed in duplicate.

Following this treatment, cells were incubated for 6 h at 37 °C to allow luciferase expression. Bio-Glo reagent was then added, followed by incubation for 10 min at room temperature. Luminescence was measured using a Tecan Infinite M1000pro microplate reader with an integration time of 0.5 s per well. Data were acquired and analyzed using Magellan Tracker V7.2 software. The fold response was calculated by dividing the background-corrected relative luminescence units (RLU) of each sample by those of unstimulated cells. To allow comparison between experiments, fold responses were normalized to the response obtained with 20 ng/mL VEGF in the absence of miniproteins.

IC_50_ values were determined for variants exhibiting concentration-dependent VEGF inhibition by fitting a four-parameter logistic (4PL) regression model using SigmaPlot 14.0, according to equation (3):

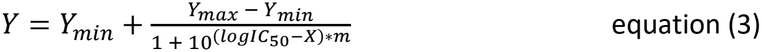

where *Y* corresponds to the normalized VEGF-induced luminescence response, *Y_min_* and *Y_max_* to the lower and upper asymptotes of the dose-response curve, respectively, *X* to the logarithm (base 10) of the miniprotein concentration, log IC_50_ to the logarithm (base 10) of the half-maximal inhibitory concentration, and *m* to the Hill slope describing the steepness of the curve.

### Protein crystallization

For crystallization of VEGF with Z12-R2-07.3 and Z12-R2-31.1, proteins were transferred into a buffer consisting of 20 mM Tris (pH 7.5) and 150 mM NaCl. All samples were concentrated to 8-10 mg mL^-1^ prior to crystallization then mixed in a 1:3 molar ratio VEGF and miniprotein.

Initial crystallization trials were performed using a high-throughput screening approach, testing approximately 400 conditions in a 96-well plate format. Crystallization drops were prepared using the sitting-drop vapor diffusion method, with 200 nL drops consisting of equal volumes of protein solution and reservoir solution (100 nL each), equilibrated against 100 μL reservoir solution. A Mosquito Xtal3 pipetting robot (SPT Labtech, Melbourn, England) was used to set up these drops. Conditions yielding initial crystals were subsequently selected and manually reproduced using the hanging-drop method, where 1 μL of protein solution was mixed with an equal volume of reservoir solution.

VEGF×Z12-R2-07.3 crystals formed under conditions containing 2 M (NH_4_)_2_SO_4_ and 5% (v/v) 2-propanol. VEGF×Z12-R2-31.1 crystals grew in 0.1 M sodium acetate (pH 4.6) and 1 M NH_4_H_2_PO_4_. All crystals grew within one week to a size of approximately 30–80 μm. Single crystals were flash-frozen in liquid nitrogen using the respective crystallization solution supplemented with 15% glycerol as a cryoprotectant, except for VEGF×Z12-R2-31.1 crystals, which were frozen without cryoprotectant.

### X-ray structure determination

Crystal diffraction data were collected using synchrotron radiation at beamline P13 of PETRA III (DESY Synchrotron, Hamburg, Germany). The diffraction data were indexed, integrated, and scaled using XDS (version 16 April 2026; (Kabsch 2010)) and STARANISO (version 3.0.6beta; (Vonrhein et al. 2018)) as implemented in ISPyB (Delagenière et al. 2011) at DESY.

Structures were determined by molecular replacement (MR) using their respective AlphaFold3-predicted structures as search models with Phaser within CCP4i2 (version 9.0; (Agirre et al. 2023)) or by rigid-body refinement with REFMAC (version 5.8.0425). Refinement was performed using jelly-body refinement in REFMAC (version 5.8.0431), and model building was completed in Coot (version 0.9.8.96 and 1.2; (Emsley et al. 2010)). Final refinement was performed in Phenix (version 2.1-6048; (Liebschner et al. 2019)).

Data collection and refinement statistics are listed in **Table S6**. Both structures belong to the same crystal form, which is different from that of PDB ID 3S1K, and they contain one heterotetramer in the asymmetric unit.

### Molecular Dynamics Simulations

The crystal structure of VEGF in complex with Z-1-2 was obtained from the Protein Data Bank (PDB ID: 3S1K; (Fedorova et al. 2011)) and used as the starting structure for the Z-1-2–VEGF simulation system after replacing the miniprotein sequence with the one of Z-1-2. For Z12-R2-31.1, the experimentally determined structure of the VEGF×Z12-R2-31.1 complex from this study was used. Structural models of Z12-R2-07.3 and Z12-R2-27.1 in complex with VEGF were generated by homology modeling with the SWISS-MODEL web server (Schwede et al. 2003), using the VEGF×Z12-R2-31.1 complex as the template. Residue pKa values were predicted and protonation states assigned using the H++ web server (Anandakrishnan et al. 2012).

All-atom MD simulations of the miniprotein–VEGF complexes were performed at 300 K using AMBER 20 and the ff19SB force field (Tian et al. 2020). Each complex was solvated in a truncated octahedral box of optimal point charge (OPC) water molecules, with a minimum distance of 14 Å between any protein atom and the simulation box boundaries. Counterions were added to neutralize the net charge of the system, followed by additional NaCl to obtain a concentration of 150 mM. Bonds involving hydrogen atoms were constrained using the SHAKE algorithm (Ryckaert et al. 1977). A cutoff of 10 Å was applied to short-range nonbonded interactions, and long-range electrostatic interactions were treated using the particle-mesh Ewald method (Darden et al. 1993).

Each system was energy-minimized in three consecutive stages: 5,000 minimization steps applied to the solvent molecules and ions, 5,000 steps applied to the protein, and 10,000 steps applied to the entire system. Subsequently, the system was heated from 0 to 300 K over 500 ps in the NVT ensemble using a 1-fs time step, while the protein atoms were restrained to their energy-minimized coordinates. Temperature control during heating was achieved using an Andersen thermostat with a heat-bath coupling time constant of 1 ps.

Following heating, each system was equilibrated for 5 ns in the NPT ensemble at 300 K and a reference pressure of 1 bar. During this stage, weak positional restraints with a force constant of 1 kcal mol^−1^ Å^−2^ were applied to the protein backbone and ligand heteroatoms. Langevin dynamics with a collision frequency of 2 ps^−1^ and a 2-fs integration time step were used. All positional restraints were subsequently removed, and the system was equilibrated for an additional 5 ns.

Production simulations were performed for 800 ns under periodic boundary conditions in the NPT ensemble using Langevin dynamics. Two independent replicates were simulated for each miniprotein-VEGF complex, giving a total simulation time of 1.6 μs per complex. In addition, four independent 600-ns production simulations were performed for each miniprotein in the absence of VEGF.

### MM/GBSA Binding-Energy Calculations

The binding free energy, ΔG_bind_, of each miniprotein-VEGF complex and the corresponding per-residue energy contributions were estimated using the molecular mechanics/generalized Born surface area (MM/GBSA) method (Kollman et al. 2000), as implemented in the MMPBSA.py program (Miller et al. 2012). For each miniprotein-VEGF complex, conformations were extracted at intervals of 0.8 ns from the two combined production trajectories, corresponding to an aggregate simulation time of 1.6 μs and a total of 2,000 snapshots.

Molecular-mechanics energies and polar and nonpolar solvation free energies were calculated for each snapshot. Calculations employed the single-trajectory approach, in which the coordinates of VEGF, the miniprotein, and their complex were obtained from the same trajectory. The ionic strength used in the generalized Born calculations was set to 150 mM.

## AUTHOR CONTRIBUTIONS

A.U. and G.K. performed design calculations on Z-1-2. A.U. and A.S. expressed and purified all Z-1-2 variants. C.G. performed SPR measurements and assessed anti-VEGF activity. A.U. performed CD spectroscopy measurements and analysed the data with support from R.W. A.U. and R.W. collected X-ray diffraction data. A.U. performed protein crystallization and determined the X-ray structures of VEGF in complex with the Z-1-2 variants with support from N.S. G.K. performed the MD simulations. G.K. and S.K. supervised the project and acquired funding. A.U., C.G. and G.K. prepared the figures. A.U. and G.K. wrote the manuscript, with input from all authors.

## ACKNOWLEDGEMENT

The authors thank the Computing Center at Leipzig University and the National High Performance Computing (NHR) Center at TU Dresden for providing the computational resources. We further acknowledge DESY (Hamburg, Germany), a member of the Helmholtz Association HGF, and the EMBL for the provision of experimental facilities at synchrotron beamlines P13. We thank the on-site scientists Kiril Kovalev and Michael Agthe for their help during data collection. A.U. further thanks Dominic Rieger and Roman Trommler for their assistance with the CD measurements. S.K. and C.G. further acknowledge help from Vivien Witzsch and Johannes Schmidt.

## DATA AVAILABILITY

The X-ray structure coordinates of VEGF×Z12-R2-07.3 and VEGF×Z12-R2-31.1 have been deposited in the Protein Data Bank under accession codes 50UZ and 50VA, respectively. The computational models of the designed miniproteins, MD simulation data, and associated analysis scripts have been deposited in Zenodo (https://doi.org/10.5281/zenodo.24537730). All data required to evaluate the conclusions of this study and reproduce the experiments are provided in the manuscript and Supporting Information.

