## Supporting Information for "Computational Redesign of VEGF-A-Binding Miniproteins Enhances Their Stability and Inhibitory Potency"

*To whom correspondences should be addressed: georg.kuenze@medizin.uni-leipzig.de, stefan.kalkhof@izi.fraunhofer.de

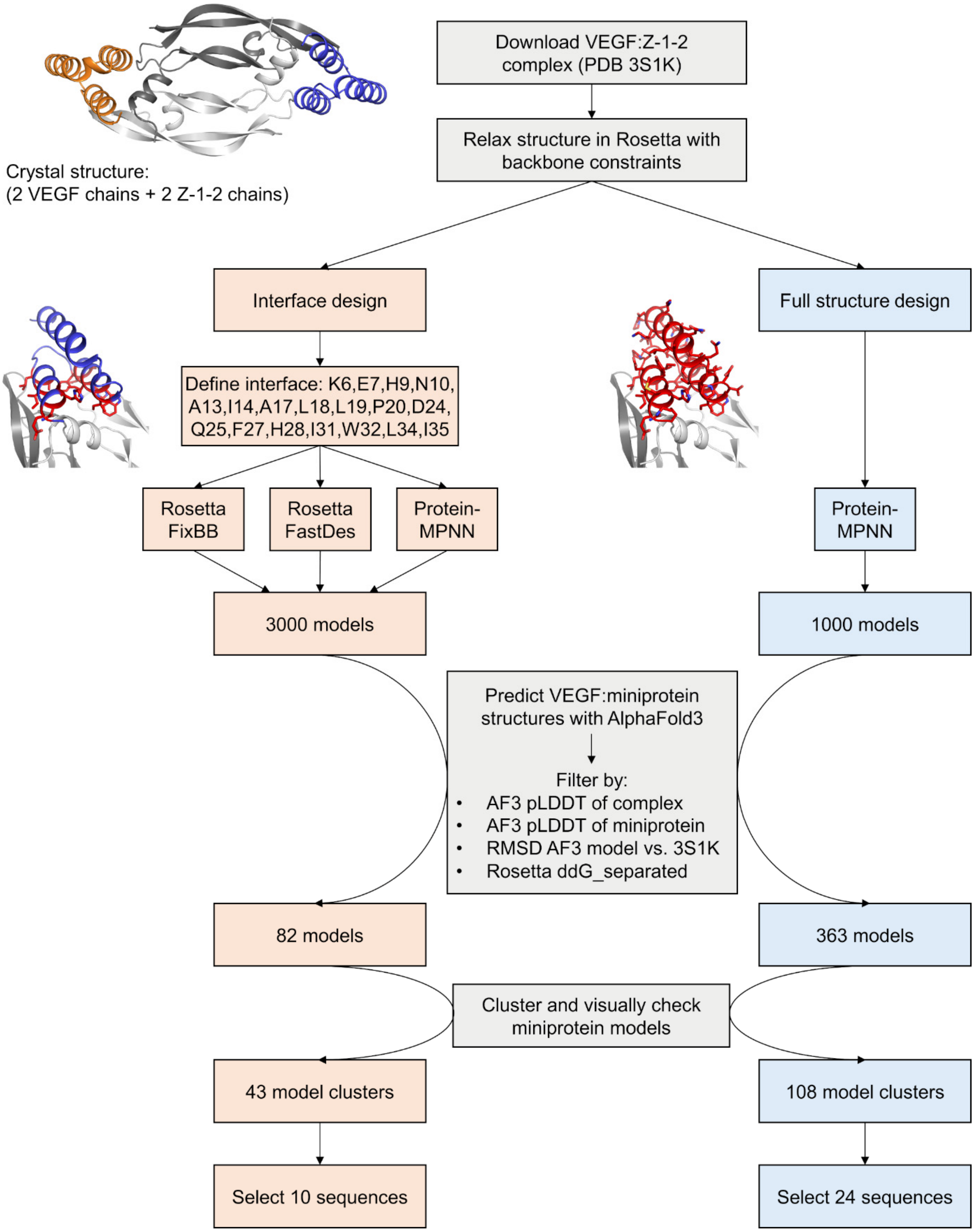



**Figure S1.** Detailed workflow schema showing the computational design pipeline for miniproteins based on the Z-1-2 template.

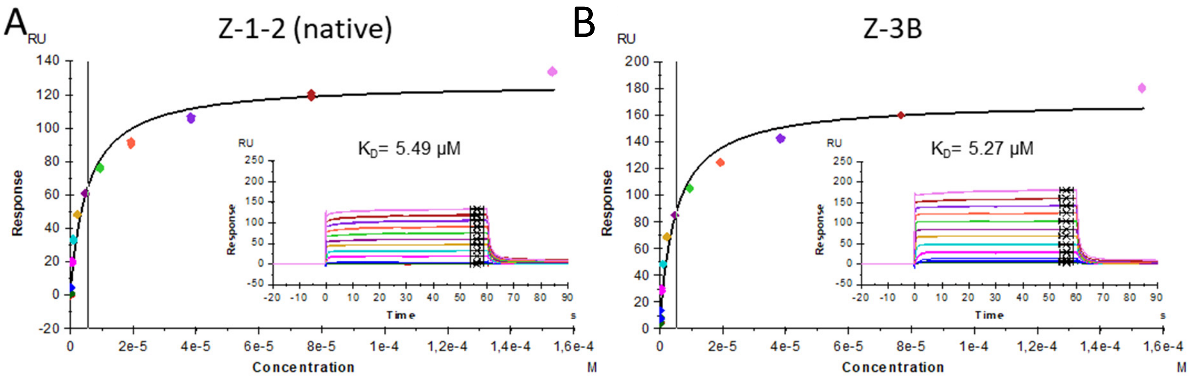


**Figure S2. SPR sensorgrams and binding curves of miniproteins Z-1-2 and Z-3B. (A, B)** SPR measurements were performed in multi-cycle kinetic setup with increasing concentrations of miniprotein in triplicates. The steady state responses ($R_{eq}$) were plotted against the respective protein concentration. The $K_D$ was determined by regression analysis using the steady state affinity model according to formula: $R_{eq} = (c \times R_{max})/(K_D + c) + offset$.

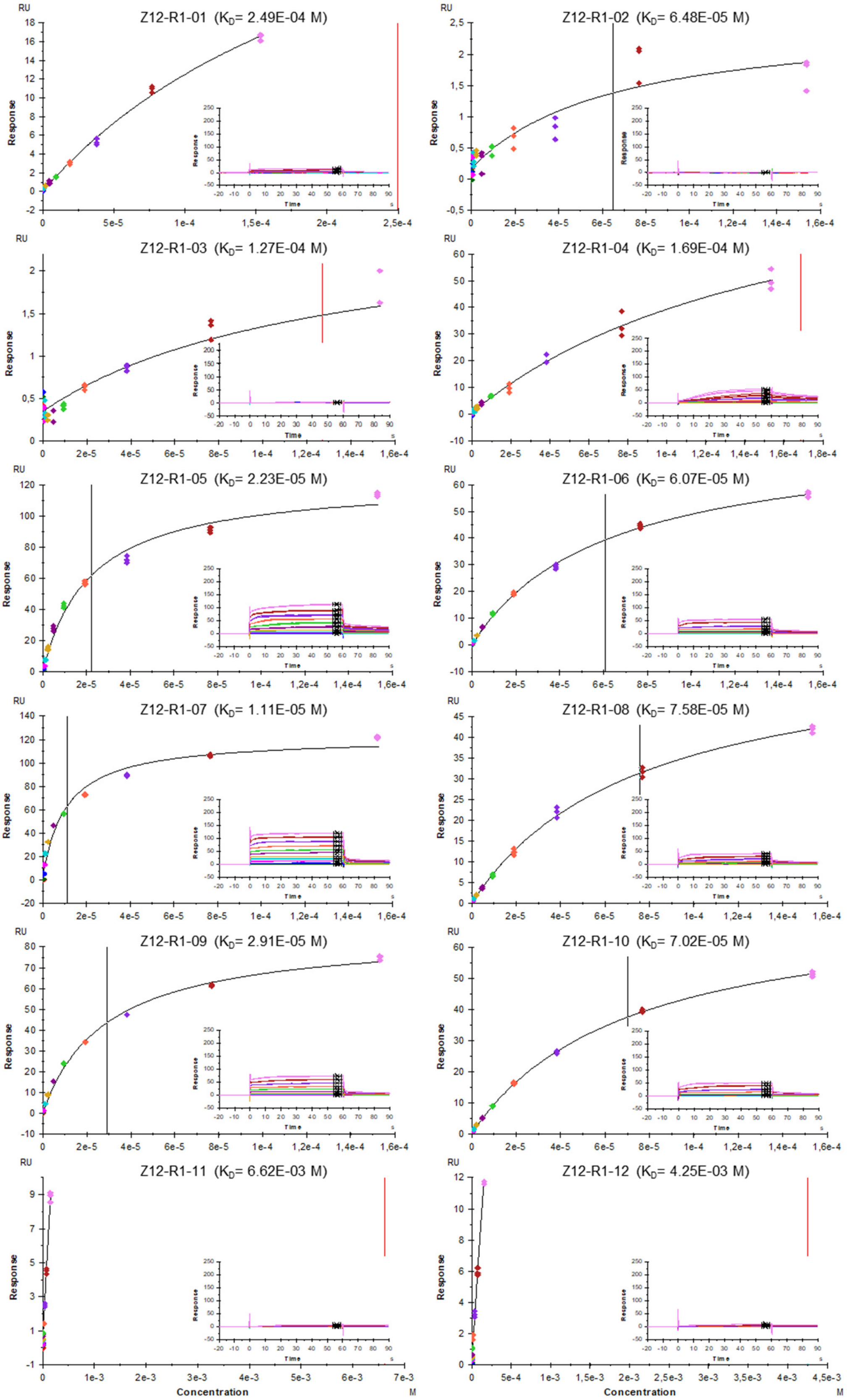



**Figure S3. SPR sensorgrams and binding curves for first-round miniproteins Z-1-2-R1-01 to Z-1-2-R1-12.** SPR measurements were performed in multi-cycle kinetic setup with increasing concentrations of miniprotein in triplicates. The steady state responses ($R_{eq}$) were plotted against the respective protein concentration. The $K_D$ was determined by regression analysis using the steady state affinity model according to formula: $R_{eq} = (c \times R_{max})/(K_D + c) + offset$.

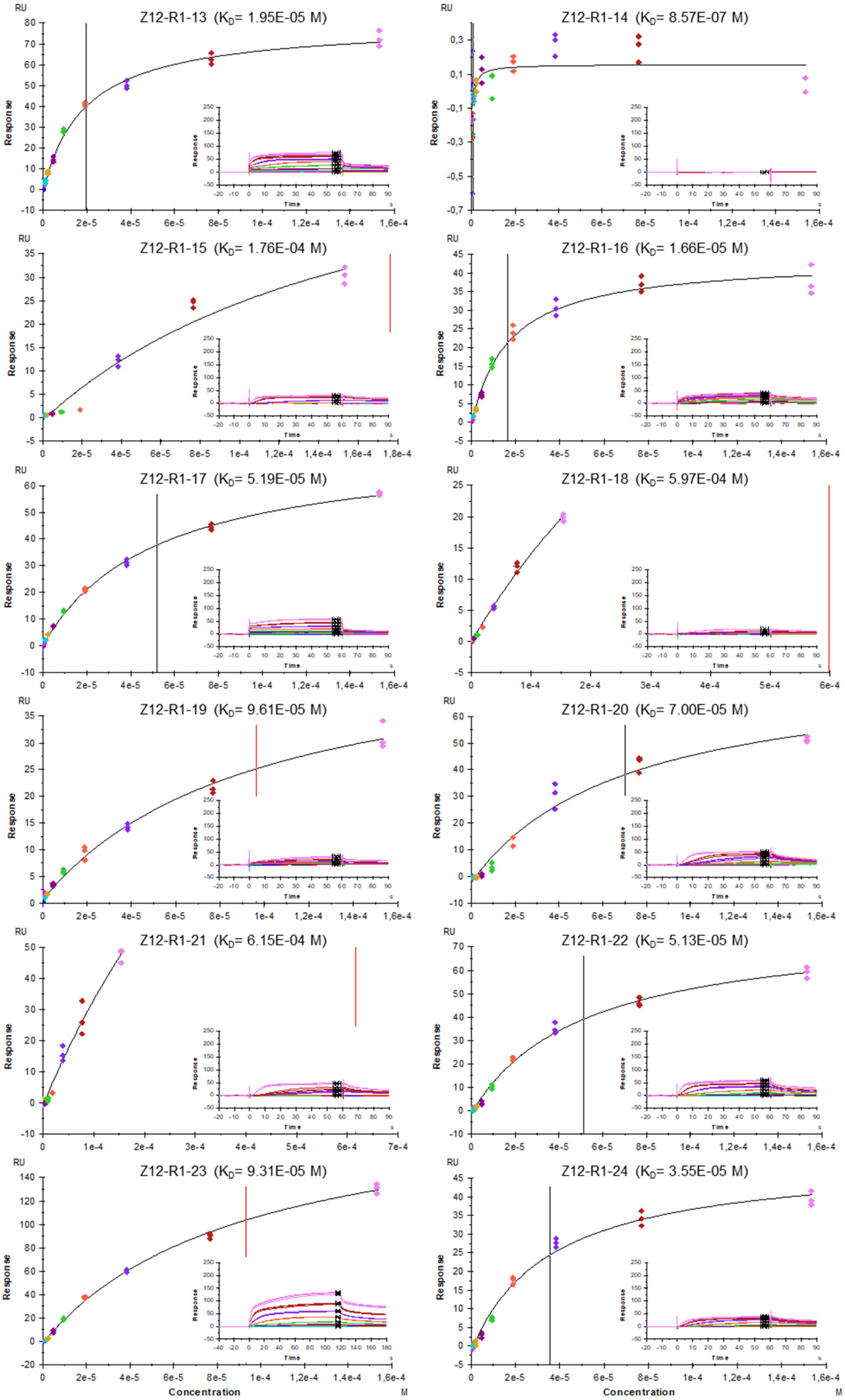



**Figure S4. SPR sensorgrams and binding curves for first-round miniproteins Z-1-2-R1-13 to Z-1-2-R1-24.** SPR measurements were performed in multi-cycle kinetic setup with increasing concentrations of miniprotein in triplicates. The steady state responses ($R_{eq}$) were plotted against the respective protein concentration. The $K_D$ was determined by regression analysis using the steady state affinity model according to formula: $R_{eq} = (c \times R_{max})/(K_D + c) + offset$.

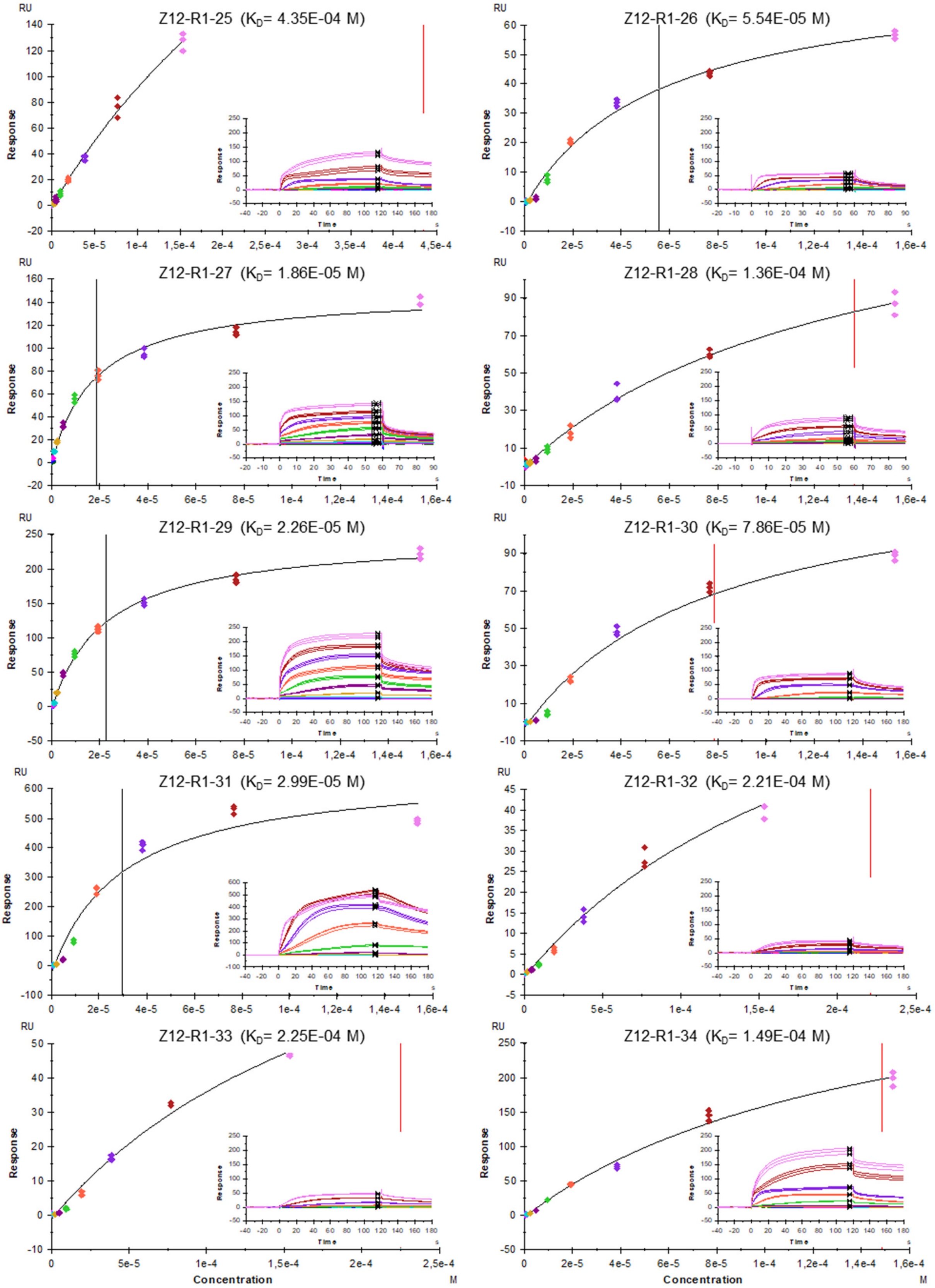


**Figure S5. SPR sensorgrams and binding curves for first-round miniproteins Z-1-2-R1-25 to Z-1-2-R1-34.** SPR measurements were performed in multi-cycle kinetic setup with increasing concentrations of miniprotein in triplicates. The steady state responses ($R_{eq}$) were plotted against the respective protein concentration. The $K_D$ was determined by regression analysis using the steady state affinity model according to formula: $R_{eq} = (c \times R_{max})/(K_D + c) + offset$.

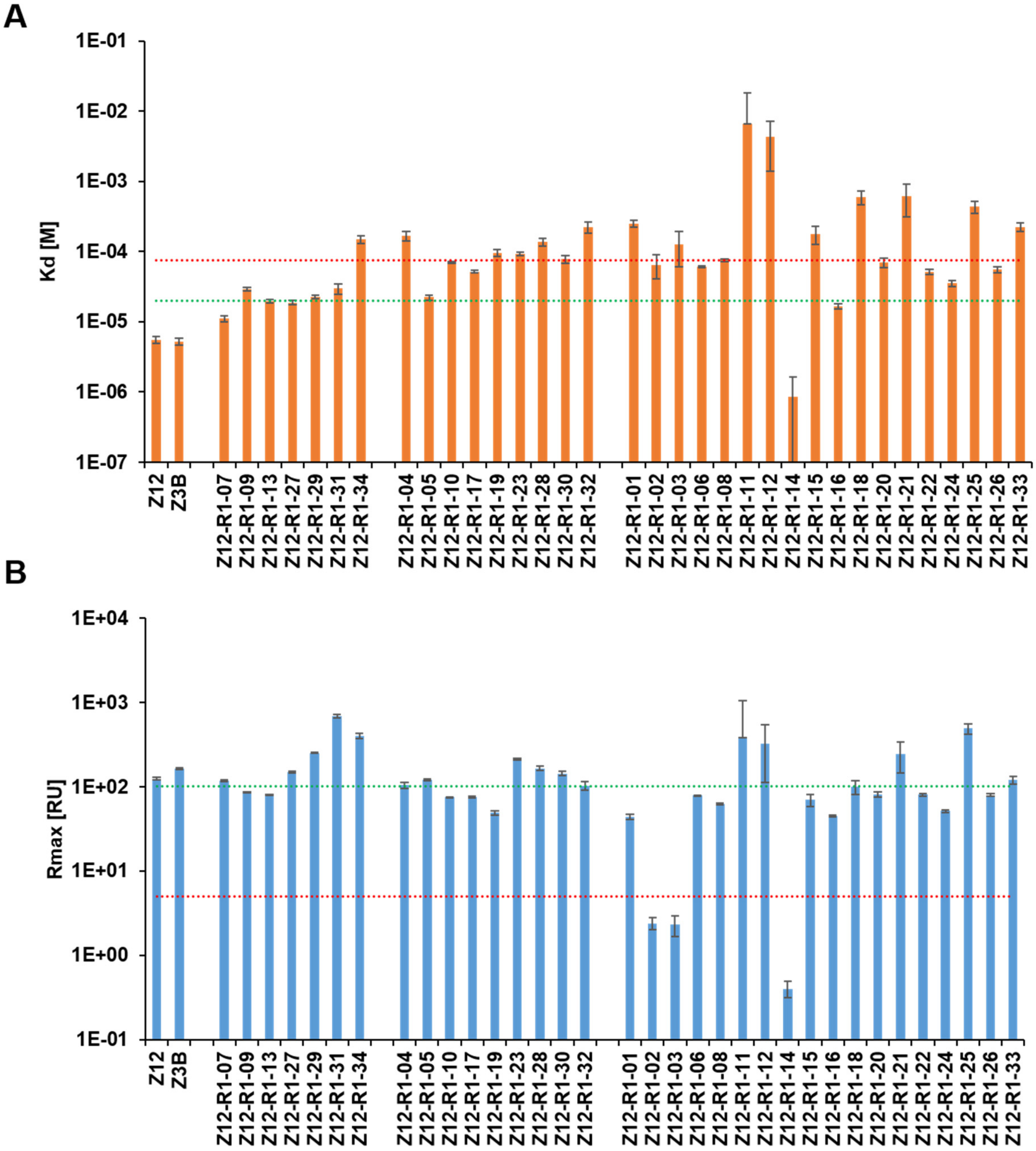


**Figure S6. Summarized SPR results for first-round Z-1-2 miniprotein variants displaying VEGF binding affinity.** SPR multi-cycle kinetic measurements were performed for each miniprotein in a concentration range from 153.6 µM to 75 nM in triplicates. From regression analysis of the steady state affinity model the (A) dissociation constant $K_D$ and (B) maximum response $R_{max}$ were determined according to formula: $R_{eq} = (c \times R_{max})/(K_D + c) + offset$. The red and green dotted lines represent upper and lower limits set at 75 and 20 µM for $K_D$ and 100 and 5 RU for $R_{max}$. The depicted order of miniproteins reflects the introduced grouping based on the observed degree of VEGF inhibition (Figure S7), with the most potent inhibitors shown on the left side, medium inhibitors in the middle and weak or inactive inhibitors on the right side.

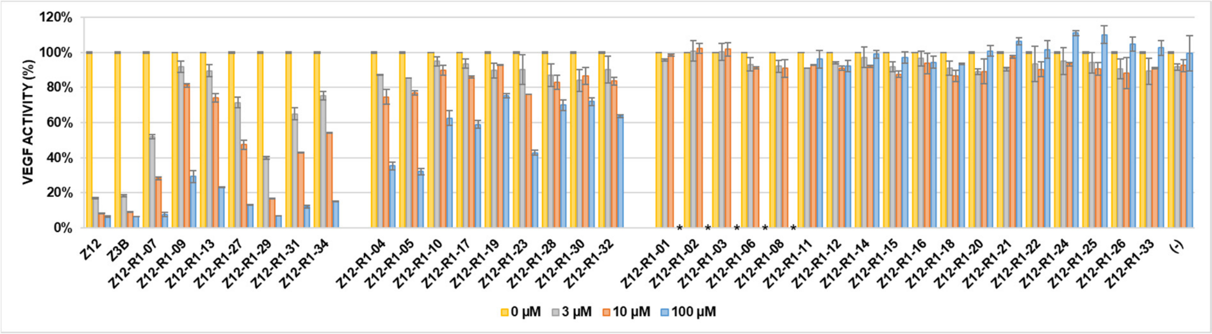


**Figure S7. Summarized results from VEGF bioassay for first-round Z-1-2 variants displaying inhibition of VEGF activity.** VEGF inhibition was quantified using a luciferase expression bioassay. KDR/NFAT-RE HEK293 cells were stimulated with 20 ng/mL VEGF and three different concentrations of miniprotein: 3 µM (grey), 10 µM (red), 100 µM (blue) or a control (yellow). For samples Z12-R1-01, Z12-R1-02, Z12-R1-03, Z12-R1-06, Z12-R1-08 no data was measured at 100 µM concentration (indicated with stars). The miniproteins were grouped according to their inhibitory potential at 100 µM concentration.

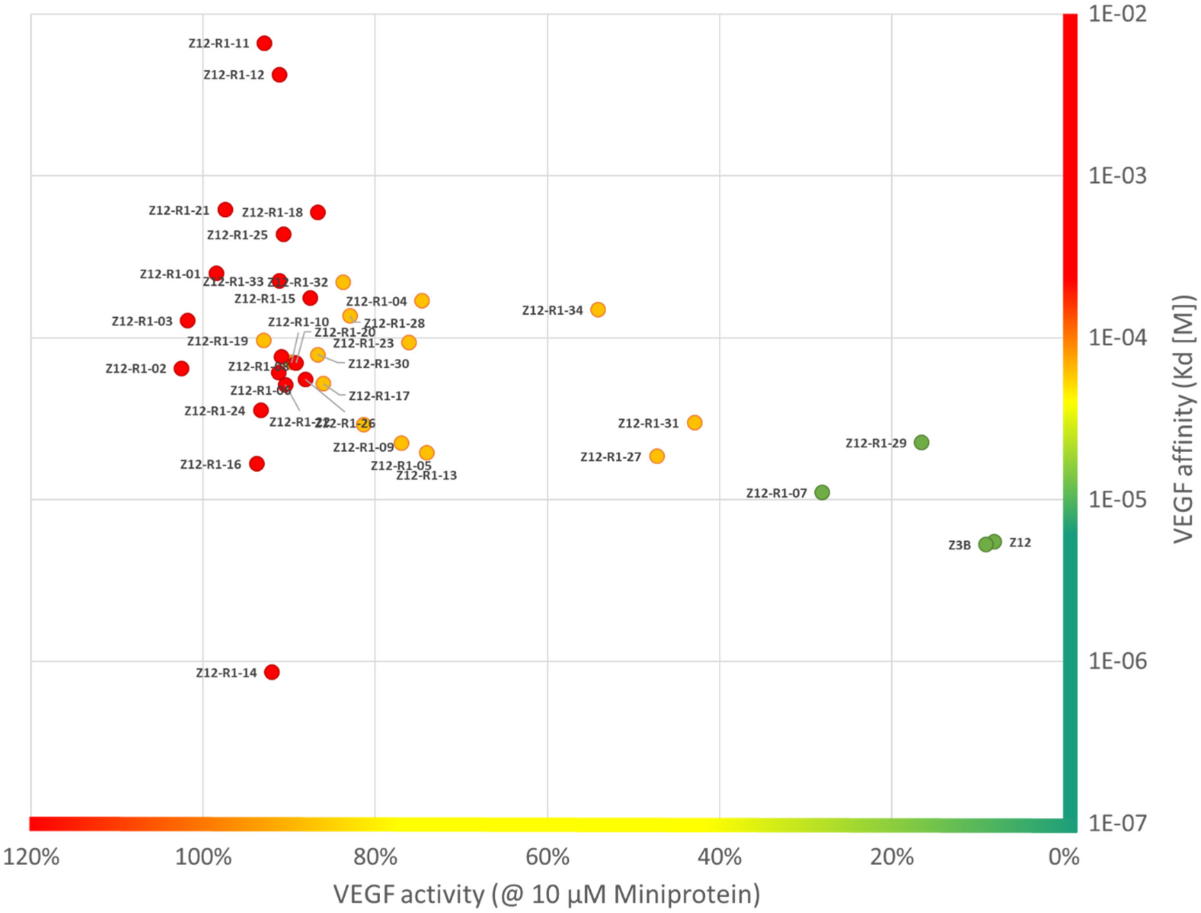


**Figure S8. Correlation diagram summarizing VEGF affinity and inhibition of VEGF activity for the first-round Z-1-2 miniprotein variants.** The plot displays obtained $K_D$ values from SPR measurement versus the remaining VEGF activity due to inhibition at 10 µM miniprotein concentration. At this particular concentration miniproteins with a strong inhibition (VEGF activity <30 %) are highlighted green, miniproteins with mediocre inhibition are highlighted yellow, while those without a significant concentration dependent effect are highlighted red.

| | Name | K6 | E7 | H9 | N10 | A13 | I14 | A17 | L18 | L19 | P20 | D24 | Q25 | F27 | H28 | I31 | W32 | L34 | I35 | $K_D$ [M] | VEGF response (@10 μM) |
|---|---|---|---|---|---|---|---|---|---|---|---|---|---|---|---|---|---|---|---|---|---|
| **Strong Inhibitors** | Z-1-2 | K | E | H | N | A | I | A | L | L | P | D | Q | F | H | I | W | L | I | 5.49E-06 | 8% |
| | Z-3B | - | - | Q | - | - | - | - | - | - | - | G | S | T | F | - | T | - | R | 5.27E-06 | 9% |
| | Z12-R1-07 | D | D | V | - | - | - | - | - | - | - | - | K | L | N | L | R | - | - | 1.11E-05 | 28% |
| | Z12-R1-29 | D | D | V | - | - | - | - | - | - | - | - | K | - | N | L | R | - | - | 2.26E-05 | 17% |
| **Mediocre Inhibitors** | Z12-R1-27 | S | D | V | - | - | K | M | - | - | - | S | K | H | - | - | - | - | - | 1.86E-05 | 47% |
| | Z12-R1-31 | S | - | V | - | - | K | - | - | - | - | S | E | - | - | V | - | I | - | 2.99E-05 | 43% |
| | Z12-R1-34 | S | D | V | - | - | Q | - | - | - | - | - | E | - | - | V | - | - | - | 1.49E-04 | 54% |
| | Z12-R1-13 | S | D | V | - | - | Q | - | - | - | - | - | E | L | - | V | - | - | - | 1.95E-05 | 74% |
| | Z12-R1-09 | S | - | V | - | - | K | - | - | - | - | S | E | L | - | V | - | I | - | 2.91E-05 | 81% |
| | Z12-R1-04 | D | - | V | - | - | K | - | - | - | - | - | E | W | N | L | R | - | - | 1.69E-04 | 75% |
| | Z12-R1-05 | S | - | V | - | V | K | - | - | - | - | - | K | W | N | V | Q | I | - | 2.23E-05 | 77% |
| | Z12-R1-23 | S | D | V | - | - | K | M | - | - | - | - | K | H | - | V | - | - | - | 9.31E-05 | 76% |
| | Z12-R1-17 | D | D | V | - | - | K | M | - | - | - | - | - | H | - | V | - | - | - | 5.19E-05 | 86% |
| | Z12-R1-10 | S | D | V | - | - | K | - | - | - | - | S | - | L | D | - | R | - | - | 7.02E-05 | 90% |
| | Z12-R1-32 | S | D | V | - | - | K | - | - | - | - | S | - | - | D | - | R | - | - | 2.21E-04 | 84% |
| | Z12-R1-28 | S | D | V | - | - | K | M | - | - | - | A | - | H | - | - | - | - | - | 1.36E-04 | 83% |
| | Z12-R1-30 | D | D | V | - | - | K | - | - | - | - | - | K | - | D | - | R | - | - | 7.86E-05 | 87% |
| | Z12-R1-19 | D | D | V | - | - | - | M | - | - | - | - | E | H | N | - | Q | - | - | 9.61E-05 | 93% |
| **Weak Inhibitors** | Z12-R1-01 | S | D | V | - | - | K | M | - | - | - | A | A | Q | N | L | Q | - | - | 2.49E-04 | 98% |
| | Z12-R1-02 | D | D | V | D | - | K | M | - | - | - | - | A | K | N | V | Q | - | - | 6.48E-05 | 103% |
| | Z12-R1-03 | S | A | V | D | - | K | M | - | - | - | A | - | Q | T | V | Q | - | - | 1.27E-04 | 102% |
| | Z12-R1-06 | S | D | V | - | - | Q | - | - | - | - | - | A | L | N | L | R | - | - | 6.07E-05 | 91% |
| | Z12-R1-08 | D | D | V | - | - | K | - | - | - | - | - | K | L | D | - | R | - | - | 7.58E-05 | 91% |
| | Z12-R1-11 | S | D | V | - | - | K | - | - | - | - | S | E | Q | D | L | R | - | - | 6.62E-03 | 93% |
| | Z12-R1-12 | S | A | T | - | - | K | - | - | - | - | S | - | L | D | V | R | - | - | 4.25E-03 | 91% |
| | Z12-R1-14 | D | D | V | - | - | E | M | - | - | - | S | A | Q | D | V | R | - | - | 8.57E-07 | 92% |
| | Z12-R1-15 | S | D | V | - | - | K | M | - | - | - | - | A | Q | D | V | R | - | - | 1.76E-04 | 88% |
| | Z12-R1-16 | S | D | V | - | - | K | - | - | - | - | - | K | W | T | V | T | - | - | 1.66E-05 | 94% |
| | Z12-R1-18 | D | D | V | - | - | K | M | - | - | - | S | K | H | N | - | Q | - | - | 5.97E-04 | 87% |
| | Z12-R1-20 | D | D | V | D | - | K | M | - | - | - | S | K | Q | D | V | R | - | - | 7.00E-05 | 89% |
| | Z12-R1-21 | S | D | V | - | - | K | M | - | - | - | - | E | H | D | V | R | - | - | 6.15E-04 | 97% |
| | Z12-R1-22 | S | D | V | - | - | K | M | - | - | - | - | K | L | D | - | R | - | - | 5.13E-05 | 90% |
| | Z12-R1-24 | S | - | V | - | - | K | M | - | - | - | - | E | L | D | - | R | - | - | 3.55E-05 | 93% |
| | Z12-R1-25 | S | D | V | - | - | K | M | - | - | - | S | - | H | N | V | R | - | - | 4.35E-04 | 91% |
| | Z12-R1-26 | S | D | V | - | - | K | M | - | - | - | S | K | H | N | - | R | - | - | 5.54E-05 | 88% |
| | Z12-R1-33 | S | A | T | - | - | K | - | - | - | - | S | - | - | D | V | R | - | - | 2.25E-04 | 91% |

**Figure S9. Sequence alignment for Z-1-2 and its derived variants.** The alignment was constructed only over the residues that are part of the interface with VEGF. The order of sequences is according to the assignment of variants into groups, with the strong inhibitors shown on the top, the mediocre inhibitors in the middle and the weak inhibitors or non-functional miniproteins listed on the bottom.

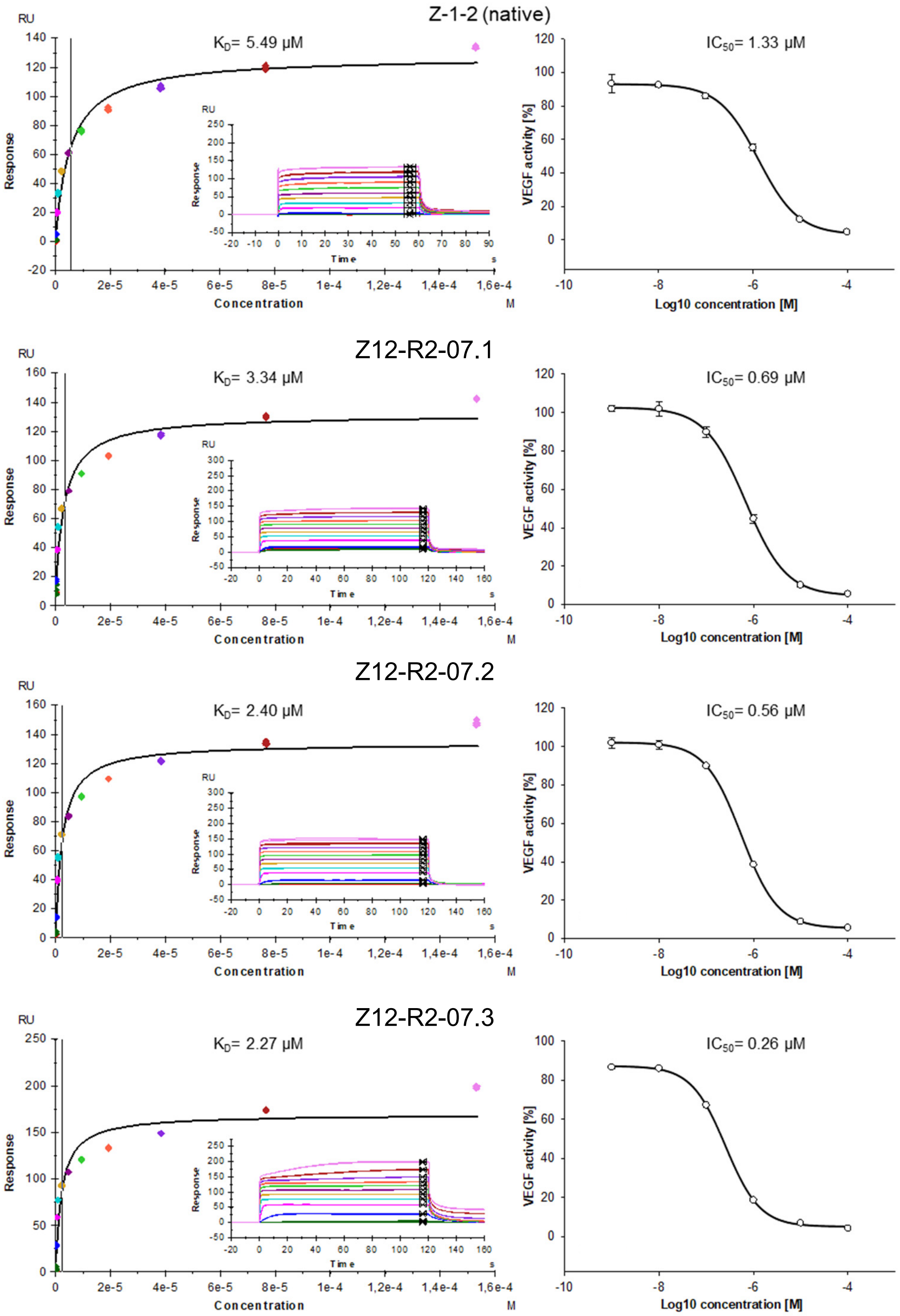


**Figure S10. SPR sensorgrams, binding curves and VEGF inhibition dose-response curves for second-round Z-1-2 miniprotein variants Z-1-2-R2-07.1 to Z-1-2-R2-31.3.** The SPR binding curves are shown on the left whereas the concentration-dependent VEGF inhibition curves are shown on the right. Data points represent mean values (n = 3 for SPR, n = 2 for VEGF inhibition). SPR measurements were performed in multi-cycle kinetic setup with increasing concentrations of miniprotein in triplicates. The steady state responses ($R_{eq}$) were plotted against the respective protein concentration. The $K_D$ was determined by regression analysis using the steady state affinity model according to formula: $R_{eq} = (c \times R_{max})/(K_D + c) + offset$. The $IC_{50}$ value was determined by fitting the VEGF inhibition data using a logistic regression model: $Y = Y_{min} + (Y_{max} - Y_{min})/(1 + 10^{(logIC_{50}-X)*m})$.

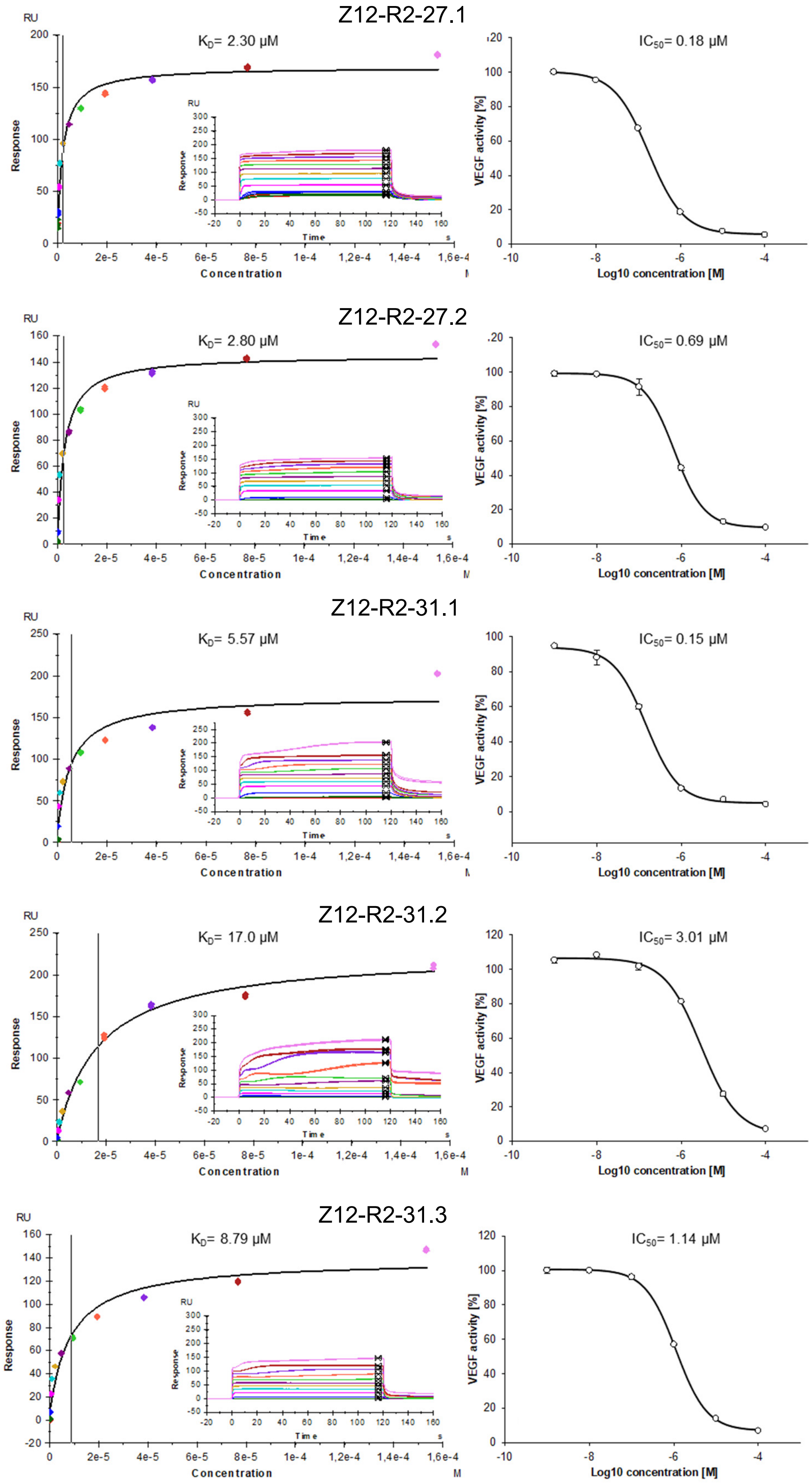



**Figure S10 (continued). SPR sensorgrams, binding curves and VEGF inhibition dose-response curves for second-round Z-1-2 miniprotein variants Z-1-2-R2-07.1 to Z-1-2-R2-31.3.** See the preceding page for the full figure caption.

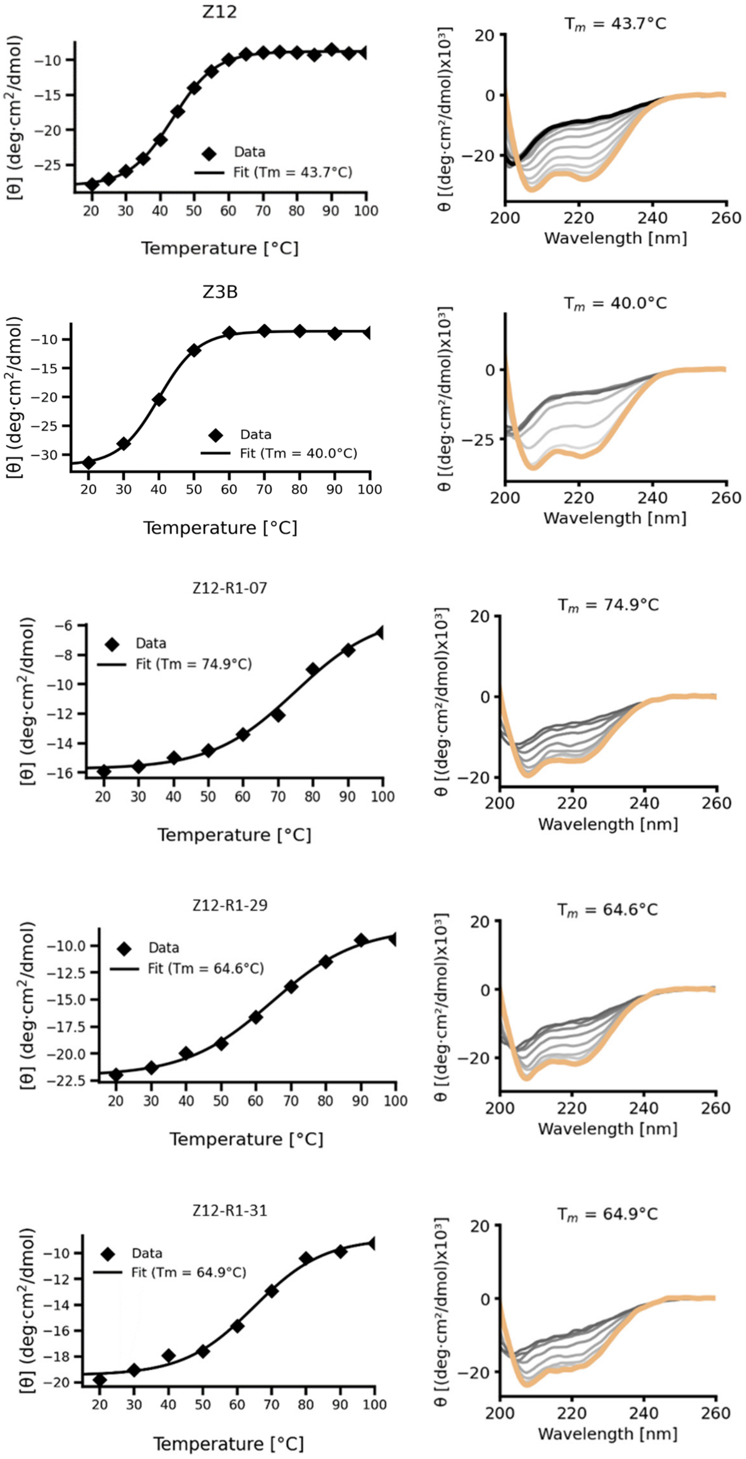



**Figure S11**. **Circular dichroism (CD) thermal denaturation measurements of the reference miniproteins Z-1-2 and Z-3B and the best-performing first-generation variants Z12-R1-07, Z12-R1-29, and Z12-R1-31.** Left panels show thermal unfolding curves derived from the molar ellipticity at 222 nm, while right panels show the corresponding CD spectra (200–260 nm) recorded at increasing temperatures.

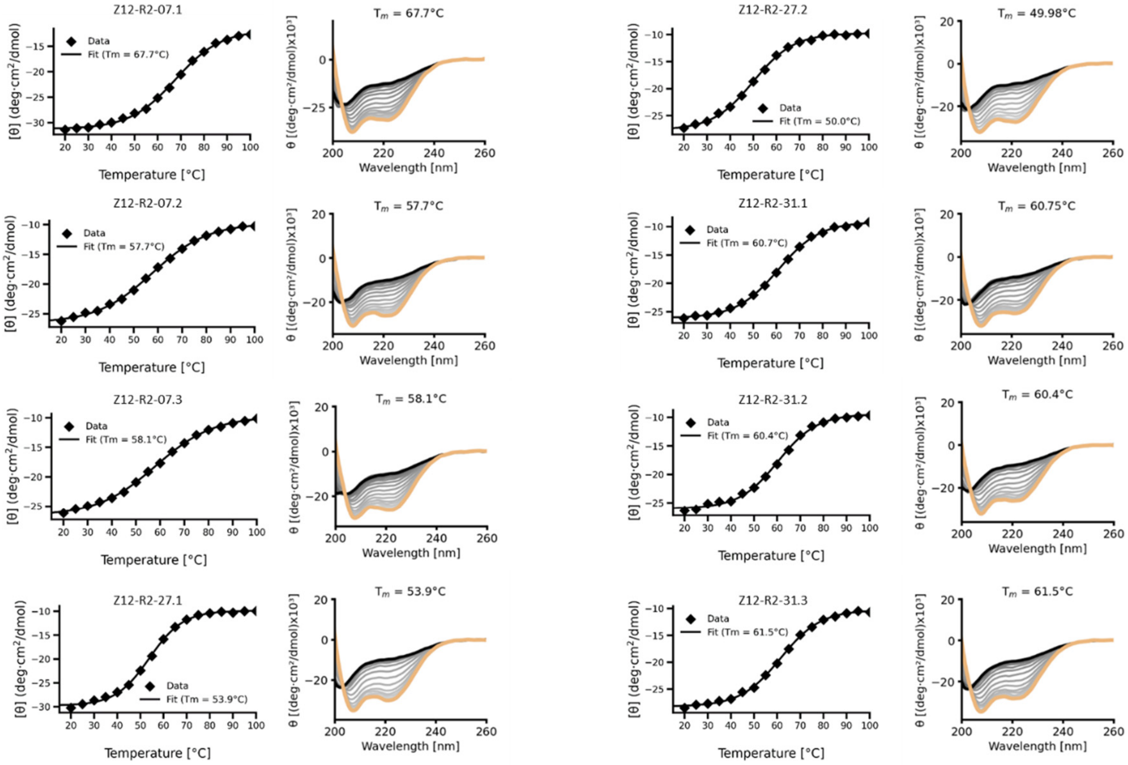


**Figure S12. Circular dichroism (CD) thermal denaturation measurements of the second-round miniproteins.** Left panels show thermal unfolding curves derived from the molar ellipticity at 222 nm, while right panels show the corresponding CD spectra (200–260 nm) recorded at increasing temperatures.

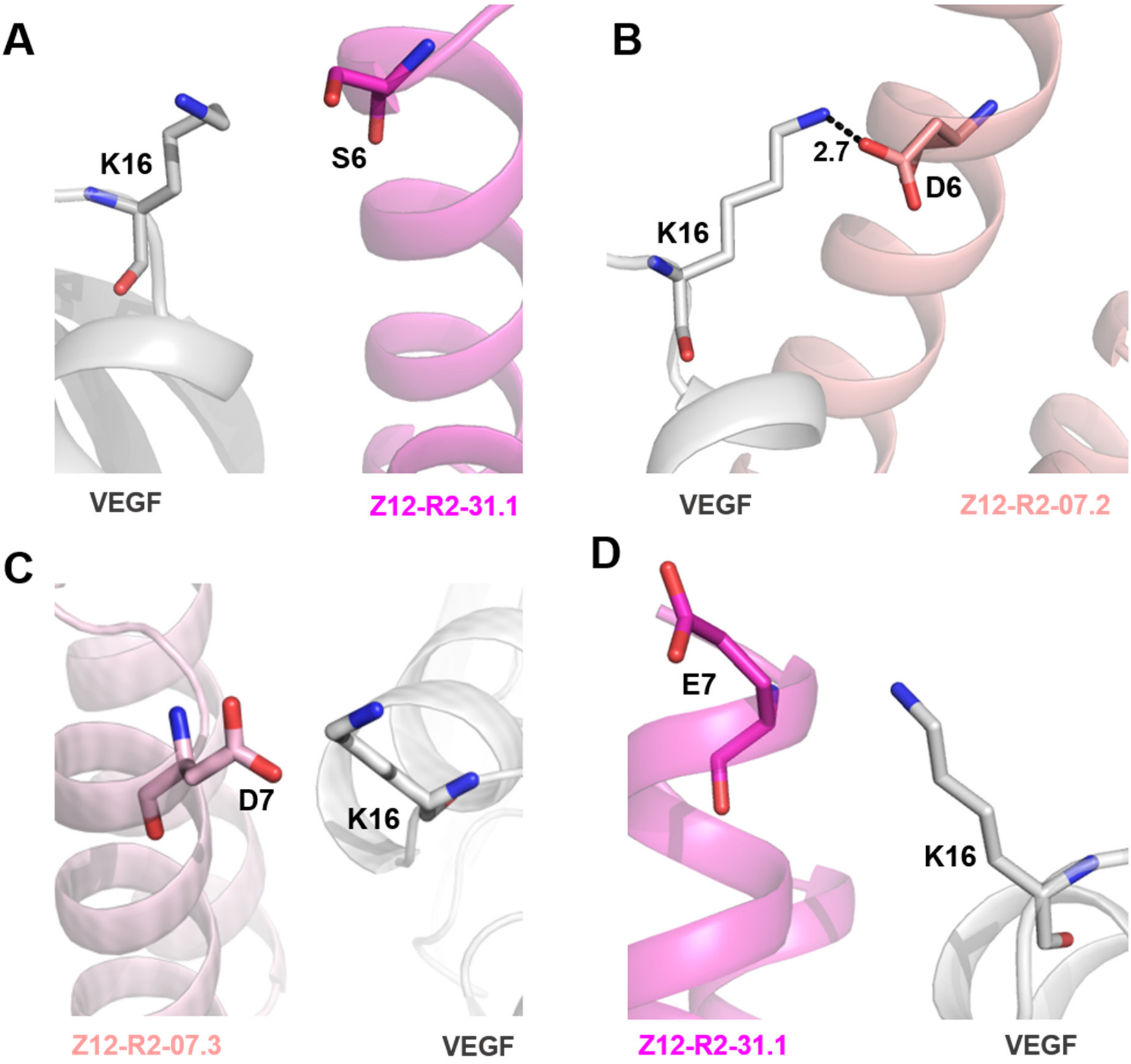


**Figure S13. Comparison of selected interface residues in VEGF–miniprotein complexes.** (A) Orientation of Ser6 and Lys16 in the VEGFxZ12-R2-31.1 complex. (B) Orientation of Asp6 and Lys16 in the VEGFxZ12-R2-07.2 complex. (C, D) Orientation of residues at position 7 in the VEGFxZ12-R2-07.3 (C) and VEGFxZ12-R2-31.1 (D) complexes. The structures of VEGFxZ12-R2-07.3 and VEGFxZ12-R2-31.1 were determined by X-ray crystallography, whereas the VEGFxZ12-R2-07.2 complex was modeled using AlphaFold3.

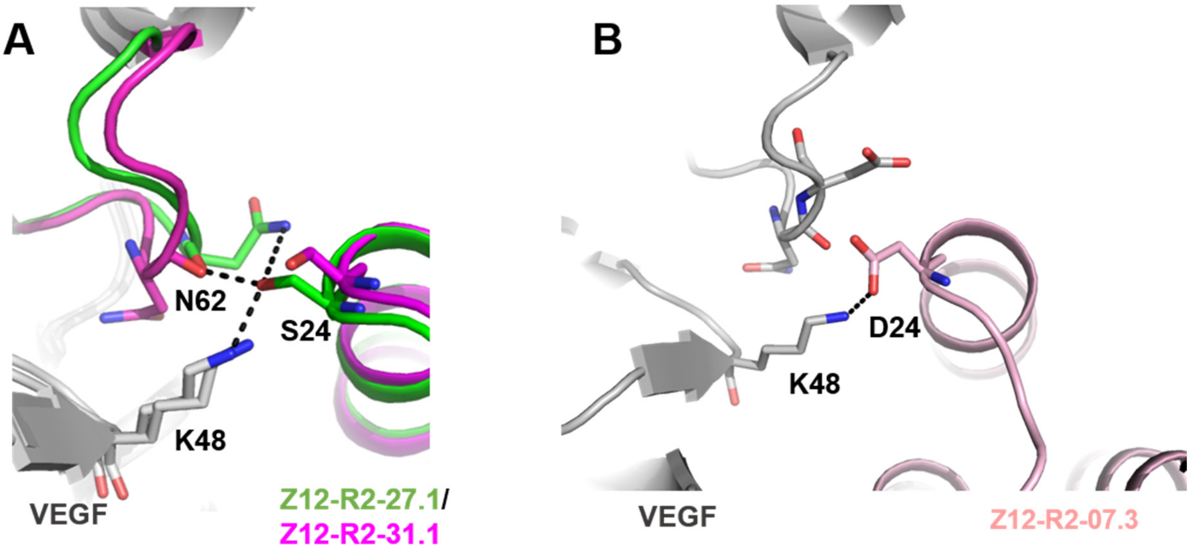



**Figure S14. Comparison of residue 24 and its interactions with VEGF in selected miniprotein complexes.** (A) Comparison of Ser24 in VEGFxZ12-R2-31.1 (X-ray structure) and VEGFxZ12-R2-27.1 (AlphaFold3 model), highlighting its interaction with VEGF Asn62. VEGF is shown in gray, except for the region surrounding Asn62, which is colored to match the corresponding miniprotein for clarity. (B) Orientation of Asp24 in the VEGFxZ12-R2-07.3 complex (X-ray structure).

**Table S1.** List of Z-1-2 miniprotein variants created by interface design with ProteinMPNN. Only the sequences and prediction scores of acceptable designs, which passed the AlphaFold3 pLDDT and RMSD filters, are shown.

| Name | Cluster ID | Sequence | pLDDT complex | pLDDT mini-protein | RMSD to X-ray structure | dG_separated | dG_separated/dSASAx100 |
|---|---|---|---|---|---|---|---|
| pmpnn_513 | 1 | DNKFNSSMVNAYAEEIMLLPNLNSAQHDAFVRSLIDDPSQSANLLAEAKKLNDAQAPK | 91.051 | 88.002 | 1.038 | -64.230 | -2.403 |
| pmpnn_235 | 2 | DNKFNSSMVNAYAKEIMLLPNLNAKQHNAFVRSLIDDPSQSANLLAEAKKLNDAQAPK | 90.999 | 88.284 | 1.163 | -63.750 | -2.136 |
| pmpnn_430 | 3 | DNKFNSDMVNAYAKEIMLLPNLNAQQHDAFIRSLIDDPSQSANLLAEAKKLNDAQAPK | 91.651 | 89.146 | 0.825 | -73.957 | -2.540 |
| pmpnn_670 | 4 | DNKFNSDMVNAYAKEIMLLPNLNDAQQDAFVRSLIDDPSQSANLLAEAKKLNDAQAPK | 90.420 | 87.126 | 0.961 | -76.383 | -2.570 |
| pmpnn_14 | 5 | DNKFNSDMVNAYAKEIMLLPNLNAAQQDAFIRSLIDDPSQSANLLAEAKKLNDAQAPK | 92.098 | 89.511 | 1.033 | -69.894 | -2.519 |
| pmpnn_769 | 6 | DNKFNDDMVNAYAEEIMLLPNLNSAQQDAFVRSLIDDPSQSANLLAEAKKLNDAQAPK | 91.025 | 88.063 | 0.913 | -71.079 | -2.576 |
| pmpnn_122 | 7 | DNKFNDDMTNAYAKEIMLLPNLNAAQHDAFVRSLIDDPSQSANLLAEAKKLNDAQAPK | 92.208 | 89.981 | 1.051 | -64.139 | -2.288 |
| pmpnn_197 | 8 | DNKFNDDMTNAYAQEIMLLPNLNSAQQTAFVQSLIDDPSQSANLLAEAKKLNDAQAPK | 91.930 | 88.911 | 1.246 | -67.640 | -2.513 |
| pmpnn_328 | 9 | DNKFNDDMVNAYAKEIMLLPNLTSAQQTAFVQSLIDDPSQSANLLAEAKKLNDAQAPK | 92.503 | 89.610 | 1.131 | -59.617 | -2.224 |
| pmpnn_24 | 10 | DNKFNSDMVNAYAKEIMLLPNLNAAQQNAFLQSLIDDPSQSANLLAEAKKLNDAQAPK | 91.367 | 88.434 | 1.157 | -71.105 | -2.554 |
| pmpnn_338 | 11 | DNKFNSDMVDAYAKEIMLLPNLNSAQQNAFVQSLIDDPSQSANLLAEAKKLNDAQAPK | 90.604 | 87.442 | 1.211 | -74.760 | -2.634 |
| pmpnn_308 | 12 | DNKFNSDMVNAYAKEIMLLPNLNSQQQNAFVRSLIDDPSQSANLLAEAKKLNDAQAPK | 91.060 | 88.283 | 1.151 | -70.805 | -2.367 |
| pmpnn_3 | 13 | DNKFNSDMVNAYAKEIMLLPNLNSQQQNAFIQSLIDDPSQSANLLAEAKKLNDAQAPK | 91.544 | 88.763 | 1.238 | -73.794 | -2.526 |
| pmpnn_511 | 14 | DNKFNSDMVNAYAKEIMLLPNLNSKQQTAFVSSLIDDPSQSANLLAEAKKLNDAQAPK | 92.118 | 89.231 | 1.185 | -65.835 | -2.378 |
| pmpnn_581 | 15 | DNKFNSDMVNAYAKEIMLLPNLNDKQKTAFVQSLIDDPSQSANLLAEAKKLNDAQAPK | 90.751 | 87.386 | 1.292 | -66.407 | -2.239 |
| pmpnn_213 | 16 | DNKFNSDMVNAYAKEIMLLPNLNAAQQTAFVQSLIDDPSQSANLLAEAKKLNDAQAPK | 91.731 | 88.605 | 1.045 | -65.275 | -2.276 |
| pmpnn_651 | 17 | DNKFNSDMVNAYAKEIMLLPNLNAKQHTAFVQSLIDDPSQSANLLAEAKKLNDAQAPK | 91.246 | 88.393 | 0.871 | -66.816 | -2.238 |
| pmpnn_312 | 18 | DNKFNSDMTNAYAKEIMLLPNLNSQQQTAFVQSLIDDPSQSANLLAEAKKLNDAQAPK | 91.590 | 88.454 | 1.068 | -65.727 | -2.229 |

| | | | | | | | |
|---|---|---|---|---|---|---|---|
| pmpnn_351 | 19 | DNKFNSDMVNAYAKEIMLLPNLNAQQQTAFLQSLIDDPSQSANLLAEAKKLNDAQAPK | 91.376 | 88.181 | 0.893 | -68.726 | -2.420 |
| pmpnn_327 | 20 | DNKFNSDMVNAYAQEIMLLPNLNSAQQTAFLQSLIDDPSQSANLLAEAKKLNDAQAPK | 91.489 | 88.299 | 1.205 | -71.995 | -2.729 |
| pmpnn_552 | 21 | DNKFNSAMVNAYAQEIMLLPNLNSQQQTAFIQSLIDDPSQSANLLAEAKKLNDAQAPK | 92.531 | 89.734 | 1.094 | -70.136 | -2.477 |
| pmpnn_505 | 22 | DNKFNSAMVDAYAKEIMLLPNLNAQQQTAFVQSLIDDPSQSANLLAEAKKLNDAQAPK | 90.843 | 87.281 | 1.238 | -73.091 | -2.651 |
| pmpnn_132 | 23 | DNKFNDDMVDAYAKEIMLLPNLNDAQKNAFVQSLIDDPSQSANLLAEAKKLNDAQAPK | 91.184 | 88.009 | 1.244 | -70.721 | -2.469 |
| pmpnn_253 | 24 | DNKFNSDMVNAYAKEIALLPNLNSAQLTAFLKSLIDDPSQSANLLAEAKKLNDAQAPK | 90.569 | 87.616 | 0.977 | -55.830 | -2.030 |
| pmpnn_134 | 25 | DNKFNSDMVNAYAKEIALLPNLNSAQLNAFLQSLIDDPSQSANLLAEAKKLNDAQAPK | 92.103 | 90.006 | 1.073 | -63.707 | -2.300 |
| pmpnn_655 | 26 | DNKFNDDMVNAYAKEIALLPNLNAAQQTAFLQSLIDDPSQSANLLAEAKKLNDAQAPK | 90.268 | 86.704 | 1.096 | -74.423 | -2.674 |
| pmpnn_269 | 27 | DNKFNDDMVNAYAKEIALLPNLNSQQQTAFLQSLIDDPSQSANLLAEAKKLNDAQAPK | 91.675 | 88.579 | 1.287 | -70.861 | -2.413 |
| pmpnn_196 | 28 | DNKFNSDMVNAYAKEIALLPNLNSQQLTAFLQSLIDDPSQSANLLAEAKKLNDAQAPK | 90.358 | 87.056 | 1.089 | -69.253 | -2.465 |
| pmpnn_691 | 29 | DNKFNSDMVNAYAQEIALLPNLNDAQLNAFLRSLIDDPSQSANLLAEAKKLNDAQAPK | 91.564 | 89.075 | 1.130 | -72.007 | -2.419 |
| pmpnn_209 | 30 | DNKFNSDMVNAYAKEIALLPNLNDAQLDAFIRSLIDDPSQSANLLAEAKKLNDAQAPK | 90.957 | 88.332 | 1.182 | -75.288 | -2.570 |
| pmpnn_354 | 31 | DNKFNDDMTNAYAQEIALLPNLNDAQLDAFLRSLIDDPSQSANLLAEAKKLNDAQAPK | 91.743 | 89.303 | 1.019 | -76.420 | -2.565 |
| pmpnn_70 | 32 | DNKFNDDMVNAYAKEIALLPNLNDQQLNAFLRSLIDDPSQSANLLAEAKKLNDAQAPK | 90.881 | 87.994 | 0.887 | -71.126 | -2.395 |
| pmpnn_142 | 33 | DNKFNSDMVNAYAKEIALLPNLNSQQLDAFLRSLIDDPSQSANLLAEAKKLNDAQAPK | 90.244 | 87.180 | 0.911 | -73.504 | -2.479 |
| pmpnn_475 | 34 | DNKFNSDMVDAYAKEIALLPNLNDKQLDAFLRSLIDDPSQSANLLAEAKKLNDAQAPK | 90.154 | 86.993 | 1.272 | -82.589 | -2.796 |
| pmpnn_530 | 35 | DNKFNSDMVNAYAKEIALLPNLNAAQQDAFLRSLIDDPSQSANLLAEAKKLNDAQAPK | 91.518 | 88.913 | 1.224 | -72.004 | -2.571 |
| pmpnn_767 | 36 | DNKFNSDMVNAYAKEIALLPNLNAAQTTAFLRSLIDDPSQSANLLAEAKKLNDAQAPK | 90.618 | 87.865 | 1.118 | -66.272 | -2.384 |
| pmpnn_11 | 37 | DNKFNDDMVNAYAKEIALLPNLNSAQTDAFVRSLIDDPSQSANLLAEAKKLNDAQAPK | 91.759 | 89.407 | 0.937 | -66.394 | -2.463 |
| pmpnn_716 | 38 | DNKFNSDMTNAYAKEIALLPNLNSAQQDAFLRSLIDDPSQSANLLAEAKKLNDAQAPK | 91.902 | 89.466 | 1.123 | -71.572 | -2.581 |

| | | | | | | | |
|---|---|---|---|---|---|---|---|
| pmpnn_226 | 39 | DNKFNSDMVNAYAKEIALLPNLTSEQQDAFLRSLIDDPSQSANLLAEAKKLNDAQAPK | 90.954 | 87.891 | 1.107 | -68.390 | -2.420 |
| pmpnn_462 | 40 | DNKFNDDMTNAYAKEIALLPNLNAEQTDAFLRSLIDDPSQSANLLAEAKKLNDAQAPK | 90.499 | 87.545 | 1.164 | -67.018 | -2.263 |
| pmpnn_751 | 41 | DNKFNSAMTNAYAKEIALLPNLNSQQLDAFVRSLIDDPSQSANLLAEAKKLNDAQAPK | 91.467 | 89.033 | 1.084 | -66.139 | -2.354 |
| pmpnn_405 | 42 | DNKFNSAMVDAYAKEIALLPNLNSAQLTAFLQSLADDPSQSANLLAEAKKLNDAQAPK | 91.179 | 88.332 | 1.296 | -60.993 | -2.421 |
| pmpnn_525 | 43 | DNKFNDDMTDAYAKEIALLPNLTDEQLNAFLRSLIDDPSQSANLLAEAKKLNDAQAPK | 90.693 | 87.546 | 1.174 | -74.180 | -2.483 |

**Table S2.** List of Z-1-2 miniprotein variants created by full structure redesign with ProteinMPNN. Only the sequences and prediction scores of acceptable designs, which passed the AlphaFold3 pLDDT and RMSD filters, are shown.

| Name | Cluster ID | Sequence | pLDDT complex | pLDDT mini-protein | RMSD to X-ray structure | dG_separated | dG_separated/dSASAx100 |
|---|---|---|---|---|---|---|---|
| pmpnn_1503 | 1 | DNKFNSDEVNEAVKEVMLLPNLNDKQHNEFVQAIIADPSKAEELLKKAKELNKALAPK | 92.533 | 90.135 | 1.073 | -80.586 | -2.754 |
| pmpnn_951 | 2 | DNKFNSDEVNEYAKKIMLLPNLNSKQHNEFVQALIADPSQAEELLKKAEELDKALEPK | 91.355 | 88.829 | 1.066 | -77.423 | -2.563 |
| pmpnn_1530 | 3 | DNKFNSDEVNEAVKKVALLPNLNDEEWNKFVSAIIADPSKAEELLKEAEKLNEEKKPK | 91.386 | 87.933 | 1.102 | -74.342 | -2.820 |
| pmpnn_1596 | 4 | DNKFNDDKVNEYVKKVALLPNLNDEQWNKYVREIIEDPSKAEELLKKAEELNEALAPK | 92.902 | 90.826 | 1.156 | -87.258 | -2.851 |
| pmpnn_1733 | 5 | DNKFNDDAVDAAVKAIMLLPNLNSAQLDKYVSAVIADPSQAEALLEEAKKLNEALKPK | 91.010 | 87.614 | 1.201 | -70.717 | -2.628 |
| pmpnn_1719 | 6 | DNKFNDDKVNQAAKEIMLLPNLNDQQHDKYVQALIADPSQAEKLLEEAKELNEALKPK | 91.496 | 88.790 | 1.233 | -87.104 | -2.872 |
| pmpnn_1294 | 7 | DNKFNDDAVNAAAQAIMLLPNLNAAQHTTYVKALIADPSQADALLAEAQKLNEALKPK | 91.135 | 87.987 | 1.170 | -75.791 | -2.768 |
| pmpnn_1027 | 8 | DNKFNDDAVNAAAKAIALLPNLTDEELDHYLRSLIADPSKAAALLAEAEKLNAAKAPK | 91.185 | 87.728 | 0.885 | -77.190 | -2.720 |
| pmpnn_1430 | 9 | DNKFNSDEVNAAAKAIALLPNLNDKQLNHYVRTLIADPSKAAELLAKAKELNESLKPK | 92.148 | 89.522 | 1.195 | -76.867 | -2.446 |
| pmpnn_1401 | 10 | DNKFNDDEVNAAAKAIMLLPNLNAKQKNYFIRTLIADPSKAQQLLEEAQKLNEALAPK | 92.014 | 89.415 | 1.192 | -76.054 | -2.383 |
| pmpnn_1215 | 11 | DNKFNDDAVNAAAKAIMLLPNLNSEQQNYYVRTLIEDPSKAEELLKEAQKLNEANKPK | 93.931 | 91.794 | 1.246 | -73.477 | -2.433 |
| pmpnn_985 | 12 | DNKFNDDAVNAAAKAIALLPNLNDAQLNKYLRALAADPSQAEALLKEAQELNEALRPK | 93.324 | 91.119 | 1.239 | -74.226 | -2.557 |

| | | | | | | | |
|---|---|---|---|---|---|---|---|
| pmpnn_1326 | 13 | DNKFNSDEVNEAAKEIALLPNLNAAQHDHFLRALIENPEQAQELLEQARRLNEALKPK | 91.933 | 89.100 | 1.191 | -84.251 | -3.037 |
| pmpnn_1393 | 14 | DNKFNSEEVNRAAKEIALLPNLNDAQLDKFLRAVIADPSQAAELLEEAKKLNEALAPK | 91.729 | 89.245 | 1.267 | -66.519 | -2.430 |
| pmpnn_905 | 15 | DNKFNSDEVNAAAKEVALLPNLNDAELNAFLRAIAADPSKAEALLAEAKALNEARAPK | 92.813 | 90.639 | 1.267 | -76.408 | -2.698 |
| pmpnn_1007 | 16 | DNKFNDDKVNEKAIEIMLLPNLNDEQHNYYIQSLIENPEQAEELLEKAKELNESLRPK | 90.928 | 88.211 | 0.956 | -85.584 | -2.971 |
| pmpnn_1412 | 17 | DNKFNDDAVNQKAKEIMLLPNLNSKQHNHYIQSLIADPSQAEQLLKEAKELNESLAPK | 92.358 | 89.458 | 1.237 | -92.108 | -2.840 |
| pmpnn_1147 | 18 | DNKFNSEEVNEAVKKVALLPNLNDKQWNYFVQSIIENPEQAEKLLEEAKKLNESLKPK | 91.390 | 88.320 | 1.103 | -79.528 | -3.025 |
| pmpnn_1619 | 19 | DNKFNSDKVNEYAKEIALLPNLNDKQWTYFVTSLIENPEQAEKLLEEAKELNESLKPK | 90.812 | 87.477 | 0.979 | -70.418 | -2.714 |
| pmpnn_1105 | 20 | DNKFNSEKVNDYVKEVALLPNLNDKQWNEFVSSIIENPEKAEELLKKAKELNEALKPK | 90.213 | 86.914 | 1.232 | -86.243 | -3.234 |
| pmpnn_946 | 21 | DNKFNDDKVNEAAKAVALLPNLNSKQLNYFLRTIIENPEQAEKLLEEAKKLNEALKPK | 93.066 | 91.244 | 1.116 | -86.942 | -2.813 |
| pmpnn_971 | 22 | DNKFNSEEVNQKAKEVALLPNLNSEQLDYYVRSIIQNPEQAEALLEEAKKLNEALKPK | 94.060 | 92.114 | 1.115 | -78.790 | -2.743 |
| pmpnn_1175 | 23 | DNKFNSEKVNEKAKEIALLPNLNSEELDKYLRELIENPENAEKLLEEAKKLNEAKAPK | 91.949 | 88.910 | 0.859 | -84.332 | -2.870 |
| pmpnn_1453 | 24 | DNKFNSDEVNEYAKKVALLPNLNSKELDYYLRRIAENPEEAEKLLEEAEKLNEAKRPK | 91.514 | 88.822 | 0.984 | -72.730 | -2.622 |
| pmpnn_1416 | 25 | DNKFNDDKVNQKAIEIALLPNLNDKQLNYYLRKLIENPEEAEKLLEEAKKLNESLKPK | 93.670 | 91.719 | 1.076 | -90.645 | -3.038 |
| pmpnn_1023 | 26 | DNKFNDDKVNEAAKEIMLLPNLNSKELDYYVSKLIENPEQAEKLLKEAKELNEARKPK | 90.657 | 87.177 | 1.102 | -79.359 | -2.871 |
| pmpnn_859 | 27 | DNKFNSDEVNAAAKEIMLLPNLDDEEHDEFVRALIADPSKAEELLEKAKELNEAKKPK | 91.862 | 89.188 | 1.103 | -71.086 | -2.530 |
| pmpnn_955 | 28 | DNKFNSDEVNQYAQEIALLPNLNDEELDTYVRALIADPSKAAELLAKAKALNEAKKPK | 91.492 | 88.943 | 1.123 | -73.079 | -2.630 |
| pmpnn_1207 | 29 | DNKFNSDEVNEYAKEIMLLPNLNAKEHDEFINALIADPSQAKALLEKAKELNEAKKPK | 91.206 | 88.340 | 0.944 | -72.513 | -2.734 |
| pmpnn_1070 | 30 | DNKFNDDKVNEYAKEIALLPNLNDEQLDKFLRELAKDPSKAEELLKKAKELNEALKPK | 90.971 | 88.419 | 1.256 | -82.104 | -3.245 |
| pmpnn_1711 | 31 | DNKFNDDKVNEAAKAIALLPNLNDSQLDYYVRSLIEDPSKAEELLKKAKELNESLKPK | 92.639 | 90.641 | 1.070 | -83.046 | -2.827 |
| pmpnn_1517 | 32 | DNKFNDDAVNEAAKEVALLPNLNDEQLDYFLRSIIENPEKAEELLEKAKELNEALAPK | 92.180 | 89.485 | 1.264 | -76.405 | -2.825 |
| pmpnn_1287 | 33 | DNKFNSDEVNEYAKKIMLLPNLNDKQLDYYIRSLIADPSQAEELLKKAEELNEALKPK | 91.573 | 89.490 | 0.802 | -76.285 | -2.433 |
| pmpnn_1449 | 34 | DNKFNSDEVNEYAKKIMLLPNLNDKEKDYYVKELIKDPSKAEELLKKAEELNKAKEPK | 92.332 | 90.184 | 0.929 | -79.784 | -2.597 |
| pmpnn_1374 | 35 | DNKFNSDEVNDYAKKIALLPNLNSKQHDYFLRSLIKDPSKAEELLKEAEKLNEALKPK | 92.146 | 90.431 | 0.966 | -81.970 | -2.761 |
| pmpnn_1049 | 36 | DNKFNSDEVNEYAKKIALLPNLNDKQLNYYLRTLAADPSQAEALLKEAEALNEALKPK | 94.417 | 93.037 | 1.179 | -82.694 | -2.672 |
| pmpnn_1477 | 37 | DNKFNSDEVNEAAKAIALLPNLNSAQLNYYLRSLIADPSQAEELLAEAERLNKALAPK | 93.254 | 91.115 | 1.239 | -81.764 | -2.836 |
| pmpnn_1504 | 38 | DNKFNSDKVNEAAKKVALLPNLNSEQLNYFLRAIIENPEKAEELLKEAEKLNEALKPK | 92.334 | 90.133 | 1.212 | -73.737 | -2.551 |

| | | | | | | | |
|---|---|---|---|---|---|---|---|
| pmpnn_1509 | 39 | DNKFNSDKVNEAAKKVMLLPNLNDQQHNHFINEIIANPEKAEELLAQAQALNEALKPK | 91.781 | 89.071 | 1.027 | -78.461 | -2.562 |
| pmpnn_1614 | 40 | DNKFNDEKVNEYAKKIALLPNLNDEEWNKFLRALIEDPSKAEELLKEAEKLNEAKKPK | 95.017 | 93.595 | 1.103 | -92.944 | -2.996 |
| pmpnn_1575 | 41 | DNKFNSDEVNEYAKKIMLLPNLNDKQHDYYIRKLIENPSQAEELLKEAEKLNKALEPK | 91.922 | 89.917 | 0.811 | -86.846 | -2.809 |
| pmpnn_1371 | 42 | DNKFNSDEVNEYAKKIMLLPNLNSEQHDKFIRALIADPSQAEKLLKEAEELNEALKPK | 92.936 | 90.764 | 0.870 | -76.034 | -2.687 |
| pmpnn_1282 | 43 | DNKFNSDKVNEAAKKIMLLPNLNDKEHNHFVRELIANPEKAEELLKEAEKLNKAKAPK | 93.311 | 91.402 | 1.172 | -80.474 | -2.508 |
| pmpnn_1286 | 44 | DNKFNSEEVNEYAKKIALLPNLNSKQLTYYLKRLIENPEEAEELLKEAEKLNESLKPK | 91.860 | 89.334 | 1.178 | -77.851 | -3.055 |
| pmpnn_1564 | 45 | DNKFNSDKVNEYAKKIALLPNLNSKQLDYFLRKLIENPEKAEELLKEAEKLNEELKPK | 91.957 | 89.473 | 1.249 | -81.336 | -2.781 |
| pmpnn_835 | 46 | DNKFNSDKVNEAAKEIMLLPNLTDEQHNKFVKALIENPEKAEELLEEAKKLNEALAPK | 91.725 | 89.230 | 1.017 | -73.899 | -2.521 |
| pmpnn_1178 | 47 | DNKFNSDEVNEAAKAIMLLPNLNSQQHNHFVRALIANPEQAEALLAEAKELNEALAPK | 92.217 | 89.598 | 1.204 | -72.740 | -2.389 |
| pmpnn_887 | 48 | DNKFNSDEVNEAVKEVMLLPNLNSQQHNYFVSSIIANPEKAEELLKEAKKLNEALAPK | 90.393 | 87.280 | 1.285 | -80.946 | -3.017 |
| pmpnn_818 | 49 | DNKFNSDEVNAKAKEIMLLPNLNDEQHDHYVRTLIANPEQAEELLAEAKKLNEALKPK | 94.250 | 92.370 | 1.084 | -73.610 | -2.475 |
| pmpnn_813 | 50 | DNKFNDEEVNEKVKEIMLLPNLNDKQKNYYVRTVIENPEKAEELLKEAKELNEALAPK | 94.098 | 92.626 | 1.125 | -80.352 | -2.511 |
| pmpnn_1502 | 51 | DNKFNSDEVNEYAKKIALLPNLNSKEHNYFLKTLIKDPSKAEELLEEAEKLNKEKAPK | 92.807 | 91.155 | 1.016 | -91.519 | -2.933 |
| pmpnn_1610 | 52 | DNKFNSDEVNEYAKQIMLLPNLDSKEHNYYIRTLIENPEKAKELLEEAKKLNLEKAPK | 92.075 | 89.713 | 1.031 | -89.592 | -2.826 |
| pmpnn_1714 | 53 | DNKFNSDEVNEYVKKIMLLPNLNSEQHNYFVRSVIADPSKAKELLEEAEKLNESLKPK | 92.612 | 90.556 | 0.961 | -81.922 | -2.940 |
| pmpnn_1490 | 54 | DNKFNSDEVNEYVKKIALLPNLNSKEWNYFVSTVIKDPSKAEELLEEAKKLNESRKPK | 91.097 | 87.914 | 1.106 | -78.819 | -3.034 |
| pmpnn_867 | 55 | DNKFNDDKVNEYAKKVMLLPNLNSKEHDYFVKSIIKDPSKAEELLKEAEKLNEAKKPK | 93.112 | 91.122 | 0.970 | -84.235 | -2.884 |
| pmpnn_1400 | 56 | DNKFNDDEVNEKVKEIMLLPNLNSKQHNYYVKSVIEDPSKAEELLEEAKKLNEALKPK | 93.268 | 91.388 | 0.815 | -92.677 | -2.913 |
| pmpnn_1196 | 57 | DNKFNSDEVNEKVKEVMLLPNLNSQEHNYYVSTIIKDPSKAEELLEEAKKLNEAKAPK | 92.363 | 90.113 | 1.101 | -81.927 | -2.999 |
| pmpnn_906 | 58 | DNKFNSDEVNEKVKEIALLPNLNSKELDYFVKSVIENPEKAEELLEEAKKLNEAKKPK | 92.136 | 89.725 | 1.058 | -82.107 | -3.027 |
| pmpnn_1088 | 59 | DNKFNSDEVNEAVKEIMLLPNLNDKQLDYYVRTVIEDPSKAKELLEEAKKLNEALKPK | 91.831 | 89.048 | 0.933 | -86.263 | -2.774 |
| pmpnn_1580 | 60 | DNKFNSDEVNEKVKEIMLLPNLNDKQLDKFVREVIKDPSKAEELLEEAKKLNEALKPK | 92.857 | 90.904 | 1.016 | -84.632 | -2.927 |
| pmpnn_1206 | 61 | DNKFNSDEVNEKAKEVMLLPNLNSEEHNYFIRSIIEDPSQAEELLEKAKKLNEEKRPK | 93.304 | 91.048 | 1.039 | -84.069 | -2.805 |
| pmpnn_1569 | 62 | DNKFNSDEVNAKAKEVMLLPNLNDKEHNYFVSKIIADPSKAEELLKEAKELNEAKAPK | 91.747 | 88.996 | 0.904 | -87.095 | -2.760 |
| pmpnn_1267 | 63 | DNKFNSDEVNEAAKEVMLLPNLNDKEHNYFIRRIIENPEEAKELLEEAKKLNEAKKPK | 93.238 | 91.276 | 0.934 | -81.514 | -2.610 |

| | | | | | | | |
|---|---|---|---|---|---|---|---|
| pmpnn_1684 | 64 | DNKFNSDEVNEAAKKVALLPNLNDEELDYYVRSIIENPEKAEELLEEAKKLNEEKKPK | 92.833 | 90.733 | 1.105 | -80.121 | -2.818 |
| pmpnn_1662 | 65 | DNKFNSDEVNEAVKEVALLPNLNDKQLDYFVRTIIADPSKAKELLEEAKKLNESLKPK | 92.983 | 90.927 | 1.031 | -86.335 | -2.904 |
| pmpnn_1299 | 66 | DNKFNSDEVNEYAKEVMLLPNLNSSQQDYFIRKIIEDPSKAKEYLEEAKKLNEALKPK | 93.288 | 91.218 | 1.174 | -81.130 | -2.839 |
| pmpnn_1570 | 67 | DNKFNDDEVNEKVKEVMLLPNLNDKEKDKFVRAIIADPSQAEELLEQAKKLNEAKAPK | 93.183 | 91.260 | 1.093 | -85.426 | -2.830 |
| pmpnn_1068 | 68 | DNKFNSDEVDAKAKEVMLLPNLNDKEKDKFIREIIENPEKAEELLEEAKKLNEAKKPK | 92.085 | 89.432 | 1.060 | -74.666 | -2.456 |
| pmpnn_1724 | 69 | DNKFNSDEVNEAAKAIMLLPNLNSKEHNYYVSRLIADPSQAEALLEEAKKLNEAKAPK | 91.711 | 88.948 | 1.166 | -84.605 | -2.757 |
| pmpnn_1329 | 70 | DNKFNSDEVNEYAKEIMLLPNLNSEEHDYFVRRLIENPEEAEKLLEEAKKLNEANKPK | 92.675 | 90.182 | 0.834 | -78.835 | -2.813 |
| pmpnn_1084 | 71 | DNKFNSDEVNEYAKQIMLLPNLNDEEHDKFVRELIENPEQAKELLEKAKKLNEAKKPK | 91.399 | 88.450 | 1.060 | -72.917 | -2.536 |
| pmpnn_830 | 72 | DNKFNSDEVDAKAKEIALLPNLTDEEHDYYIRKLIADPSQAEALLEEAKKLNEAKKPK | 91.425 | 88.702 | 1.201 | -78.697 | -2.872 |
| pmpnn_1620 | 73 | DNKFNSDKVNEYAKEIALLPNLNDEETDYYLRTLIADPSQAEKLLEEARKLNEANKPK | 90.211 | 86.785 | 1.228 | -83.886 | -3.055 |
| pmpnn_1547 | 74 | DNKFNSDEVNAAAKEIALLPNLNSQQLDYYLRTLIEDPSQAQALLEEAKKLNEALKPK | 92.314 | 89.440 | 1.287 | -76.381 | -2.780 |
| pmpnn_1488 | 75 | DNKFNSDEVNEAAKEIMLLPNLNSKQHNEYVLALIKDPSQAQALLEEAKKLNEALKPK | 92.902 | 90.653 | 1.271 | -86.184 | -2.972 |
| pmpnn_1211 | 76 | DNKFNSDEVNAAAKEIALLPNLNDKQLDYFVRKLIEDPSQAEKLLEEAKKLNESLKPK | 91.593 | 88.963 | 0.898 | -81.090 | -2.688 |
| pmpnn_1170 | 77 | DNKFNDEKVNEYAKQIMLLPNLNSKEHDYFISKLIEDPSQAEKLLEEAKKLNEAKKPK | 91.445 | 88.647 | 1.129 | -83.764 | -2.938 |
| pmpnn_1706 | 78 | DNKFNSDEVNEKAKEIMLLPNLNSKQLNYYVRKLIEDPSQAEKLLEEAKKLNEALKPK | 92.405 | 89.960 | 1.054 | -86.655 | -2.699 |
| pmpnn_1760 | 79 | DNKFNDDKVNEKAKEIALLPNLNDKELDYYIRTLIANPEQAEKLLEEAKELNESKKPK | 93.470 | 91.715 | 0.874 | -85.946 | -2.871 |
| pmpnn_974 | 80 | DNKFNSDEVNEKAKEIMLLPNLNDKQHNYYILSLIENPEKAEELLEEAKKLNEELKPK | 93.491 | 91.427 | 0.899 | -93.585 | -2.855 |
| pmpnn_1447 | 81 | DNKFNSDEVNEKAKEIALLPNLNSKELDYYLRSLIENPEKAEELLKEAKKLNEAKRPK | 92.749 | 90.461 | 1.045 | -86.393 | -2.954 |
| pmpnn_847 | 82 | DNKFNSDEVNEYAKEIMLLPNLNSEQHNYFVKTLIENPEQAEELLEKAKELNESLKPK | 91.854 | 89.410 | 1.001 | -88.143 | -2.836 |
| pmpnn_1063 | 83 | DNKFNSDKVNEYAKQIMLLPNLNDKQHDYFVRTLIENPSQAEELLEEAKKLNESLAPK | 92.088 | 89.737 | 0.992 | -92.607 | -2.869 |
| pmpnn_1725 | 84 | DNKFNSDEVNEKAKEIMLLPNLDDKQHNHFILSLIENPEQAEALLEEAKKLNEALKPK | 93.440 | 91.346 | 1.084 | -93.025 | -2.888 |
| pmpnn_1483 | 85 | DNKFNSEEVNEYAKEIMLLPNLNDEELDYFIRTLIADPSKAKELLEEAKKLNKAKEPK | 92.442 | 89.815 | 1.252 | -70.592 | -2.590 |
| pmpnn_1457 | 86 | DNKFNDDEVNEYAKQIALLPNLNSKQLDYFLRQLIEDPSQAKELLEQAKKLNESLKPK | 92.224 | 89.904 | 1.091 | -83.311 | -2.711 |
| pmpnn_880 | 87 | DNKFNSDEVNEAAKAIALLPNLNSKQLDYFIRTLIENPEKAEELLEEAKKLNESLKPK | 92.326 | 90.043 | 0.931 | -87.136 | -2.917 |
| pmpnn_1092 | 88 | DNKFNSDEVNEAAKEIALLPNLNDEQLNKYLRALIADPSKAKELLEEAKKLNEELKPK | 92.435 | 90.027 | 1.106 | -81.782 | -2.764 |
| pmpnn_1441 | 89 | DNKFNSDKVNEYAKQIALLPNLNSQQLDYYIRTLIKDPSKAEELLEEAKKLNEELAPK | 92.917 | 90.902 | 0.995 | -80.332 | -2.790 |
| pmpnn_1540 | 90 | DNKFNSDEVNEKAKEIMLLPNLNSAQHNEFVNRLIADPSKAEELLEEAKELNEALKPK | 91.897 | 89.141 | 0.984 | -72.853 | -2.511 |

| | | | | | | | |
|---|---|---|---|---|---|---|---|
| pmpnn_1654 | 91 | DNKFNDDEVNEKAKEIMLLPNLTDEQHDYFIRTLIADPSKAEELLEEAKKLNEELKPK | 92.862 | 90.277 | 1.041 | -78.656 | -2.537 |
| pmpnn_1467 | 92 | DNKFNDEKVNEYAKEIMLLPNLNSKQHNYYVRTLIEDPSKAEELLEEAKKLNEELKPK | 92.086 | 89.502 | 1.190 | -86.932 | -2.756 |
| pmpnn_1229 | 93 | DNKFNDDEVNEKAKEIMLLPNLNDEQHDYYVRKLIADPSKADELLEEAKELNEALRPK | 94.283 | 92.434 | 1.126 | -71.946 | -2.350 |
| pmpnn_802 | 94 | DNKFNSDEVNEYAKKIMLLPNLNDKQKNYYISKLIADPSKAKELLEEAEKLNEALKPK | 92.513 | 90.417 | 1.001 | -78.473 | -2.844 |
| pmpnn_1501 | 95 | DNKFNSDEVNEKAKEIMLLPNLNSKQHDKFIRALIEDPSKAEELLKEAKALNESLKPK | 92.918 | 90.651 | 0.909 | -96.557 | -3.066 |
| pmpnn_1262 | 96 | DNKFNDDKVNEAAKKIALLPNLNDKELDYYVRKLIADPSQAEELLEEAKKLNEAKKPK | 92.893 | 90.871 | 0.850 | -88.978 | -2.973 |
| pmpnn_793 | 97 | DNKFNDEKVNEAAKEIALLPNLNSKELNEFLRALIADPSKAEELLKEAKELNEAKKPK | 92.328 | 89.762 | 1.109 | -78.243 | -2.709 |
| pmpnn_1618 | 98 | DNKFNSDKVNEYAKKIMLLPNLNSQEQNKYIRELIEDPSKAEELLKEAEKLNEANKPK | 91.616 | 88.831 | 0.942 | -86.453 | -3.016 |
| pmpnn_825 | 99 | DNKFNSDEVNEYAKKIMLLPNLNDKEKDYFVRALIEDPSKAEELLEEAEKLNEAKKPK | 93.000 | 91.191 | 0.824 | -85.306 | -2.745 |
| pmpnn_1627 | 100 | DNKFNSDEVNEAAKEIMLLPNLTDEEHDYYVNTLIKDPSKAEELLEEARKLNEAKRPK | 90.573 | 87.046 | 1.220 | -77.338 | -2.764 |
| pmpnn_1179 | 101 | DNKFNSDEVNEKAKEIMLLPNLNDEEKNKFVRELIADPSKAEELLKEAKKLNEAKKPK | 92.777 | 90.396 | 1.238 | -81.662 | -2.650 |
| pmpnn_1651 | 102 | DNKFNSDKVNEYAKEIMLLPNLNDKEKDYFVRELIKDPSKAEELLKKAKELNEAKKPK | 92.809 | 90.641 | 0.864 | -96.121 | -2.997 |
| pmpnn_1636 | 103 | DNKFNSDEVNEKAKEIALLPNLNDKELDYYLNTVIKDPSKAEELLEEAKKLNESKAPK | 91.474 | 88.592 | 1.155 | -81.996 | -2.757 |
| pmpnn_1507 | 104 | DNKFNSDEVNKYAEEIMLLPNLNSKEHNYFISTLIKDPSKAKELLEEAKKLNEAKRPK | 90.554 | 87.263 | 1.137 | -89.279 | -2.901 |
| pmpnn_1231 | 105 | DNKFNSDEVNEKAKEIMLLPNLNSQEHNYYVRTLIENPEKAEELLKEAKELNEAKKPK | 93.481 | 91.444 | 1.061 | -94.898 | -2.996 |
| pmpnn_886 | 106 | DNKFNSEEVNEYAKAIALLPNLNSKELDYFVRALIEDPSKAKELLEEAKKLNEAKKPK | 92.453 | 90.415 | 1.064 | -79.883 | -2.810 |
| pmpnn_1648 | 107 | DNKFNSDEVNEKAKEIALLPNLNSKELDYYVRTLIEDPSKAEELLEEAKKLNEAKKPK | 93.334 | 91.237 | 0.871 | -86.475 | -2.932 |
| pmpnn_1689 | 108 | DNKFNDDEVDEYAKEIMLLPNLNSKEQDHYVRQLIADPSKAKELLEEAKKLNEAKAPK | 92.278 | 89.665 | 1.183 | -82.813 | -2.764 |

**Table S3.** Gene sequences of Z-1-2 miniproteins.

| Name | Gene sequence |
|---|---|
| Z-1-2 | CTTTAAGAAGGAGATATACATATGGTGGATAACAAATTCAACAAGGAGATGCATAACGCATACGCTATAGAGATCGCGTTATTGCCAAACTTAAACGATCAACAGTTCCATGCATTCATATGGTCGCTTATCGATGATCCTTCGCAGAGCGCCAATTTACTTGCAGAAGCCAAGAAACTGAACGACGCACAGGCTCCGAAGCTCGAGCACCACCACCACCACCACTGAGATCCGGCTGCT |
| Z-3B | CTTTAAGAAGGAGATATACATATGGTCGACAATAAGTTTAACAAGGAAATGCAAAACGCTTATGCTATCGAAATCGCACTGTTACCAAATTTAAATGGGTCACAGACATTCGCTTTTATCACTTCGTTGCGTGACGATCCATCGCAATCTGCCAACCTTCTGGCAGAGGCAAAAAAATTGAACGACGCTCAGGCGCCGAAGCTCGAGCACCACCACCACCACCACTGAGATCCGGCTGCT |
| Z12-R1-01 | CTTTAAGAAGGAGATATACATATGGACAATAAATTCAACTCCGACATGGTGAATGCCTATGCCAAAGAAATTATGCTGCTTCCGAATTTAAACGCGGCGCAGCAAAACGCATTTTTGCAATCTTTAATTGATGACCCGTCCCAGTCGGCGAACTTGTTGGCTGAGGCGAAGAAACTGAACGATGCTCAGGCACCTAAACTCGAGCACCACCACCACCACCACTGAGATCCGGCTGCT |
| Z12-R1-02 | CTTTAAGAAGGAGATATACATATGGACAACAAATTCAATGACGACATGGTAGACGCCTACGCTAAAGAGATCATGCTGTTGCCGAACCTGAATGACGCGCAAAAGAACGCCTTTGTCCAATCGTTGATCGACGACCCCTCTCAGTCTGCCAATTTGTTAGCAGAAGCCAAGAAGTTAAACGACGCCCAAGCGCCAAAACTCGAGCACCACCACCACCACCACTGAGATCCGGCTGCT |

| | |
| --- | --- |
| Z12-R1-03 | CTTTAAGAAGGAGATATACATATGGACAACAAGTTCAATAGTGCGATGGTAGACGCATACGCCAAAGAAATCATGTTATTACCGAATCTGAACGCTCAGCAACAGACCGCTTTTGTTCAGTCTTTAATTGACGATCCCAGTCAAAGCGCCAATTTGTTGGCCGAGGCGAAGAAGCTGAACGACGCGCAGGCGCCCAAGCTCGAGCACCACCACCACCACCACTGAGATCCGGCTGCT |
| Z12-R1-04 | CTTTAAGAAGGAGATATACATATGGACAACAAATTCAATGATGAAAAGGTCAACGAATATGCAAAAAAGATCGCGTTGCTTCCGAACCTTAACGACGAGGAGTGGAACAAGTTCTTGCGGGCCCTGATTGAGGACCCGTCGAAAGCGGAGGAGCTGTTAAAGGAAGCAGAGAAACTGAACGAGGCGAAGAAACCTAAGCTCGAGCACCACCACCACCACCACTGAGATCCGGCTGCT |
| Z12-R1-05 | CTTTAAGAAGGAGATATACATATGGATAATAAGTTTAATAGTGAGGAGGTCAACGAAGCTGTCAAGAAAGTAGCACTTCTTCCCAATTTGAACGACAAACAGTGGAATTATTTCGTGCAGTCAATTATTGAAAACCCCGAGCAAGCGGAAAAACTGCTGGAGGAGGCAAAGAAGCTGAACGAGAGTTTAAAGCCGAAACTCGAGCACCACCACCACCACCACTGAGATCCGGCTGCT |
| Z12-R1-06 | CTTTAAGAAGGAGATATACATATGGATAATAAGTTCAACTCCGATATGGTAAACGCTTATGCACAAGAAATCGCCTTATTGCCTAACCTGAATGACGCGCAGTTAAATGCCTTTCTTCGGTCCCTTATCGACGATCCGAGCCAATCCGCGAACCTGCTTGCTGAAGCCAAAAAGCTGAACGATGCCCAAGCACCGAAGCTCGAGCACCACCACCACCACCACTGAGATCCGGCTGCT |
| Z12-R1-07 | CTTTAAGAAGGAGATATACATATGGACAACAAATTCAACGACGATAAGGTAAACCAGAAGGCCATTGAAATCGCTTTGCTTCCGAACTTGAATGACAAACAGTTAAATTACTACCTGCGGAAATTGATTGAAAACCCGGAAGAAGCTGAAAAACTGCTTGAGGAGGCAAAAAAACTGAACGAGTCTCTGAAGCCCAAGCTCGAGCACCACCACCACCACCACTGAGATCCGGCTGCT |
| Z12-R1-08 | CTTTAAGAAGGAGATATACATATGGATAACAAGTTTAATGACGATAAGGTCAACGAGAAAGCTAAGGAAATAGCGCTGCTGCCTAATTTAAACGATAAAGAGTTAGACTACTATATACGGACCCTGATCGCCAATCCTGAACAGGCCGAAAAATTGTTGGAGGAGGCCAAGGAACTGAACGAATCGAAGAAGCCTAAACTCGAGCACCACCACCACCACCACTGAGATCCGGCTGCT |
| Z12-R1-09 | CTTTAAGAAGGAGATATACATATGGATAATAAGTTTAATTCGGAGGAGGTCAACCAGAAGGCAAAGGAAGTTGCGTTATTGCCGAACTTAAATAGCGAGCAGTTGCACTATTATGTATGGTCAATCATTCAGAATCCGGAGCAAGCCGAGGCGCTTCTTGAGGAGGCTAAGAAGTTGAATGAGGCCCTGAAGCCGAAGCTCGAGCACCACCACCACCACCACTGAGATCCGGCTGCT |
| Z12-R1-10 | CTTTAAGAAGGAGATATACATATGGATAACAAGTTTAATTCCGACAAAGTCAACGAGTATGCGAAGCAGATCGCATTACTTCCAAATTTGAACTCGCAACAGCTGGACTACTATATTAGAACATTGATCAAAGACCCCTCCAAGGCCGAAGAACTTCTGGAAGAGGCGAAGAAGTTGAACGAGGAGCTGGCACCTAAGCTCGAGCACCACCACCACCACCACTGAGATCCGGCTGCT |
| Z12-R1-11 | CTTTAAGAAGGAGATATACATATGGATAACAAGTTCAACTCAGACATGGTGAATGCGTATGCTAAAGAGATTGCTCTGCTGCCCAATTTGACTTCTGAGCAGCAAGATGCCTTTTTGCGTTCCCTGATCGATGACCCGAGCCAGTCGGCCAATTTGCTGGCCGAAGCTAAAAAATTAAACGACGCACAGGCCCCGAAACTCGAGCACCACCACCACCACCACTGAGATCCGGCTGCT |
| Z12-R1-12 | CTTTAAGAAGGAGATATACATATGGACAACAAGTTCAACAGCGCAATGACAAATGCTTATGCTAAAGAAATCGCGTTATTGCCGAACCTGAACTCTCAACAACTTGACGCGTTTGTTCGGTCGTTAATAGATGACCCCTCCCAGAGCGCGAATTTACTGGCTGAGGCCAAGAAACTTAACGACGCGCAAGCGCCCAAGCTCGAGCACCACCACCACCACCACTGAGATCCGGCTGCT |
| Z12-R1-13 | CTTTAAGAAGGAGATATACATATGGACAACAAATTCAACTCTGACGAAGTGAACCAATATGCACAAGAAATTGCCCTGTTGCCAAATCTTAACGACGAGGAGTTGCACACCTACGTGTGGGCGCTGATCGCAGACCCGAGCAAGGCAGCAGAACTTTTGGCTAAAGCGAAAGCACTTAACGAGGCCAAGAAACCCAAGCTCGAGCACCACCACCACCACCACTGAGATCCGGCTGCT |
| Z12-R1-14 | CTTTAAGAAGGAGATATACATATGGACAATAAATTTAATGATGACATGGTCAATGCCTATGCAGAAGAGATAATGCTGCTGCCTAACCTTAACAGCGCCCAACAGGATGCTTTCGTGAGATCCCTTATCGACGATCCGAGCCAGAGTGCCAACCTTTTAGCGGAGGCGAAGAAATTGAATGACGCACAAGCTCCCAAACTCGAGCACCACCACCACCACCACTGAGATCCGGCTGCT |
| Z12-R1-15 | CTTTAAGAAGGAGATATACATATGGACAATAAATTTAATTCAGATATGGTGAATGCTTACGCAAAAGAAATCATGCTTTTACCCAACCTGAATGATGCTCAACAAGATGCGTTTGTCCGCTCCCTTATAGACGACCCGAGCCAGAGTGCGAACCTTTTGGCGGAAGCGAAGAAACTTAATGACGCCCAGGCCCCGAAACTCGAGCACCACCACCACCACCACTGAGATCCGGCTGCT |
| Z12-R1-16 | CTTTAAGAAGGAGATATACATATGGACAACAAATTCAACAGTGACAAGGTCAATGAATACGCGAAGGAGATTGCATTGCTTCCAAATCTGAACGATAAACAGTGGACATACTTCGTAACGAGCCTGATCGAAAACCCCGAGCAAGCTGAAAAGTTACTGGAGGAGGCCAAGGAGCTGAACGAATCTCTGAAGCCTAAGCTCGAGCACCACCACCACCACCACTGAGATCCGGCTGCT |
| Z12-R1-17 | CTTTAAGAAGGAGATATACATATGGACAATAAATTCAACGACGACAAGGTGAATCAGGCCGCAAAGGAGATTATGTTGCTTCCAAATTTGAACGACCAGCAGCACCATAAGTACGTCTGGGCGTTGATCGCTGATCCTTCGCAAGCCGAAAAACT |

| | |
|---|---|
| | TTTAGAGGAGGCTAAGGAGTTGAATGAAGCTCTGAAGCCTAAGCTCGAGCACCACCACCACCACCACTGAGATCCGGCTGCT |
| Z12-R1-18 | CTTTAAGAAGGAGATATACATATGGATAATAAATTCAATGACGACGCTGTCAACCAAAAGGCAAAGGAGATCATGCTTCTTCCTAATCTTAATTCCAAGCAGCATAATCACTACATCCAGTCCCTGATTGCCGACCCCTCCCAAGCGGAGCAACTTCTGAAAGAAGCGAAAGAGCTTAATGAGTCCCTTGCTCCCAAGCTCGAGCACCACCACCACCACCACTGAGATCCGGCTGCT |
| Z12-R1-19 | CTTTAAGAAGGAGATATACATATGGACAACAAGTTTAATGACGACAAGGTTAACGAGAAGGCGATCGAGATCATGCTTTTGCCTAACCTGAATGATGAGCAGCACAACTATTACATCCAGTCCCTTATCGAGAATCCCGAACAGGCTGAGGAATTACTTGAGAAGGCGAAAGAATTGAATGAGAGTTTACGCCCTAAGCTCGAGCACCACCACCACCACCACTGAGATCCGGCTGCT |
| Z12-R1-20 | CTTTAAGAAGGAGATATACATATGGATAACAAATTCAATGACGACGAGGTCGACGAATATGCAAAAGAAATAATGTTACTGCCAAATCTTAACTCCAAGGAACAGGACCATTACGTTCGTCAGCTTATCGCGGACCCTAGCAAAGCCAAGGAGTTATTAGAAGAGGCGAAGAAATTAAATGAGGCGAAGGCGCCGAAACTCGAGCACCACCACCACCACCACTGAGATCCGGCTGCT |
| Z12-R1-21 | CTTTAAGAAGGAGATATACATATGGACAACAAGTTCAACAGCGACGAGGTCAACGCGAAGGCCAAAGAAATCATGTTGCTTCCTAACCTTAACGATGAGCAGCATGATCACTATGTGCGTACACTGATTGCTAACCCTGAGCAGGCAGAGGAGTTATTGGCGGAGGCCAAAAAATTAAATGAAGCCCTTAAACCCAAGCTCGAGCACCACCACCACCACCACTGAGATCCGGCTGCT |
| Z12-R1-22 | CTTTAAGAAGGAGATATACATATGGATAACAAGTTTAACAGCGACGAGGTGAACGAATACGCTAAGAAAATTATGCTGCTGCCAAATCTGAACGATAAACAACTGGACTACTATATCAGATCCCTTATTGCAGATCCCAGTCAAGCTGAAGAGCTGTTGAAGAAAGCCGAAGAGCTTAATGAGGCTCTGAAACCGAAGCTCGAGCACCACCACCACCACCACTGAGATCCGGCTGCT |
| Z12-R1-23 | CTTTAAGAAGGAGATATACATATGGATAACAAATTCAATTCGGACAAGGTAAACGAATACGCGAAACAAATTATGTTGCTTCCAAACTTGAATGACAAGCAGCACCACTACTTCGTCTGGACTCTTATCGAGAATCCTAGCCAAGCCGAAGAACTGCTGGAGGAGGCAAAGAAGTTGAATGAGAGTCTGGCCCCGAAACTCGAGCACCACCACCACCACCACTGAGATCCGGCTGCT |
| Z12-R1-24 | CTTTAAGAAGGAGATATACATATGGACAACAAGTTTAACTCCGAAGAAGTAAATGAGTACGCCAAAGAGATAATGTTACTTCCTAACCTGAATGATGAAGAACTTGACTACTTCATACGGACCCTTATTGCAGATCCTTCTAAGGCCAAGGAACTGTTGGAAGAGGCTAAAAAGCTGAACAAGGCCAAAGAGCCTAAGCTCGAGCACCACCACCACCACCACTGAGATCCGGCTGCT |
| Z12-R1-25 | CTTTAAGAAGGAGATATACATATGGACAACAAATTCAATTCAGATGAAGTGAACGAAAAAGCCAAGGAAATTATGCTTCTTCCTAATCTGAACTCCCAGGAGCACAACTATTACGTACGCACTCTGATTGAAAATCCTGAGAAGGCCGAAGAGCTTCTGAAAGAAGCGAAGGAGCTGAACGAGGCCAAGAAGCCCAAACTCGAGCACCACCACCACCACCACTGAGATCCGGCTGCT |
| Z12-R1-26 | CTTTAAGAAGGAGATATACATATGGACAACAAATTCAATTCCGACGAAGTGAACGAGTACGCTAAACAGATAATGCTGTTGCCAAACTTGGATTCTAAAGAGCACAACTATTACATCAGAACCTTAATCGAGAACCCCGAGAAAGCTAAAGAATTGCTGGAAGAGGCAAAGAAGTTGAACCTTGAGAAAGCGCCTAAGCTCGAGCACCACCACCACCACCACTGAGATCCGGCTGCT |
| Z12-R1-27 | CTTTAAGAAGGAGATATACATATGGACAACAAGTTCAACTCCGATGAGGTGAATGAGAAGGCGAAAGAGATCATGCTTTTGCCCAACTTAAACTCAAAGCAACATCATAAGTTTATCTGGGCCTTAATCGAGGACCCCAGCAAGGCCGAGGAGCTGTTAAAGGAAGCGAAAGCTCTGAACGAATCCTTAAAGCCGAAACTCGAGCACCACCACCACCACCACTGAGATCCGGCTGCT |
| Z12-R1-28 | CTTTAAGAAGGAGATATACATATGGATAATAAATTTAACAGTGATATGGTCAACGCTTACGCAAAGGAGATTATGTTGCTTCCGAACTTAAACGCGCAGCAGCATCACGCTTTTATCTGGAGTCTGATAGATGACCCGAGCCAGTCAGCAAACTTGTTGGCGGAGGCCAAGAAGTTAAATGACGCGCAAGCACCGAAACTCGAGCACCACCACCACCACCACTGAGATCCGGCTGCT |
| Z12-R1-29 | CTTTAAGAAGGAGATATACATATGGACAACAAATTCAATGATGACAAGGTGAATCAGAAGGCCATCGAGATCGCCTTACTGCCAAATCTGAATGATAAGCAGTTCAATTATTATCTGAGAAAGCTGATTGAGAACCCAGAAGAAGCTGAGAAGCTGCTTGAGGAGGCTAAAAAATTGAATGAAAGCCTGAAGCCCAAACTCGAGCACCACCACCACCACCACTGAGATCCGGCTGCT |
| Z12-R1-30 | CTTTAAGAAGGAGATATACATATGGACAATAAGTTCAACGACGATAAGGTTAATGAGAAAGCGAAGGAGATCGCCTTGTTACCCAATTTGAACGATAAGGAGTTTGATTACTATATACGTACCCTGATCGCGAATCCGGAGCAAGCTGAGAAATTGCTGGAAGAGGCCAAAGAGCTGAACGAGTCGAAGAAACCAAAGCTCGAGCACCACCACCACCACCACTGAGATCCGGCTGCT |
| Z12-R1-31 | CTTTAAGAAGGAGATATACATATGGACAACAAGTTCAATTCTGAAGAAGTCAACCAAAAGGCAAAAGAGGTGGCGCTGCTGCCCAACCTTAACTCAGAACAGTTCCATTACTATGTTTGGAGCATCATCCAAAACCCAGAGCAGGCCGAAGCGTTACTTGAGGAGGCCAAGAAATTAAACGAGGCGTTAAAACCAAAACTCGAGCACCACCACCACCACCACTGAGATCCGGCTGCT |

| | |
|---|---|
| Z12-R1-32 | CTTTAAGAAGGAGATATACATATGGATAATAAATTCAACAGCGACAAAGTCAACGAATACGCGAAACAAATTGCTCTGCTTCCCAACCTGAACTCACAGCAGTTCGATTACTACATTCGGACGCTTATTAAAGACCCGTCTAAGGCAGAGGAACTGTTGGAAGAGGCAAAGAAGCTGAACGAGGAGTTGGCTCCAAAACTCGAGCACCACCACCACCACCACTGAGATCCGGCTGCT |
| Z12-R1-33 | CTTTAAGAAGGAGATATACATATGGATAACAAGTTCAACAGTGCGATGACCAACGCCTACGCGAAGGAGATAGCCCTTCTGCCAAACCTTAATTCGCAACAATTTGACGCATTCGTCAGATCCTTAATCGATGACCCTTCGCAAAGTGCCAACTTGCTGGCAGAAGCAAAAAAATTGAACGACGCTCAAGCGCCTAAGCTCGAGCACCACCACCACCACCACTGAGATCCGGCTGCT |
| Z12-R1-34 | CTTTAAGAAGGAGATATACATATGGACAATAAGTTTAATAGCGACGAGGTGAACCAATACGCTCAAGAAATAGCTCTGTTACCAAACCTGAATGATGAAGAGTTCCATACATACGTGTGGGCGCTGATCGCCGACCCATCCAAGGCAGCCGAACTGCTGGCTAAGGCGAAGGCCCTGAATGAGGCGAAGAAACCCAAGCTCGAGCACCACCACCACCACCACTGAGATCCGGCTGCT |
| Z12-R2-07.1 | CTTTAAGAAGGAGATATACATATGGACAACAAATTCAACGACGATAAGGTAAACCAGAAGGCCATTGAAATCGCTTTGCTTCCGAACTTGAATGACAAACAGTTAAATTACTACCTGTGGAAATTGATTGAAAACCCGGAAGAAGCTGAAAAACTGCTTGAGGAGGCAAAAAAACTGAACGAGTCTCTGAAGCCCAAGCTCGAGCACCACCACCACCACCACTGAGATCCGGCTGCT |
| Z12-R2-07.2 | CTTTAAGAAGGAGATATACATATGGACAACAAATTCAACGACGATAAGGTAAACCAGAAGGCCATTGAAATCGCTTTGCTTCCGAACTTGAATGACAAACAGTTTAATTACTACCTGTGGAAATTGATTGAAAACCCGGAAGAAGCTGAAAAACTGCTTGAGGAGGCAAAAAAACTGAACGAGTCTCTGAAGCCCAAGCTCGAGCACCACCACCACCACCACTGAGATCCGGCTGCT |
| Z12-R2-07.3 | CTTTAAGAAGGAGATATACATATGGACAACAAATTCAACAAAGATAAGGTAAACCAGAAGGCCATTGAAATCGCTTTGCTTCCGAACTTGAATGACAAACAGTTTAATTACTACCTGTGGAAATTGATTGAAAACCCGGAAGAAGCTGAAAAACTGCTTGAGGAGGCAAAAAAACTGAACGAGTCTCTGAAGCCCAAGCTCGAGCACCACCACCACCACCACTGAGATCCGGCTGCT |
| Z12-R2-27.1 | CTTTAAGAAGGAGATATACATATGGACAACAAGTTCAACTCCGATGAGGTGAATGAGAAGGCGATTGAGATCATGCTTTTGCCCAACTTAAACTCAAAGCAACATCATAAGTTTATCTGGGCCTTAATCGAGGACCCCAGCAAGGCCGAGGAGCTGTTAAAGGAAGCGAAAGCTCTGAACGAATCCTTAAAGCCGAAACTCGAGCACCACCACCACCACCACTGAGATCCGGCTGCT |
| Z12-R2-27.2 | CTTTAAGAAGGAGATATACATATGGACAACAAGTTCAACTCCGATGAGGTGAATGAGAAGGCGATTGAGATCATGCTTTTGCCCAACTTAAACTCAAAGCAATTTCATAAGTTTATCTGGGCCTTAATCGAGGACCCCAGCAAGGCCGAGGAGCTGTTAAAGGAAGCGAAAGCTCTGAACGAATCCTTAAAGCCGAAACTCGAGCACCACCACCACCACCACTGAGATCCGGCTGCT |
| Z12-R2-31.1 | CTTTAAGAAGGAGATATACATATGGACAACAAGTTCAATTCTGAAGAAGTCAACCAAAAGGCAATTGAGGTGGCGCTGCTGCCCAACCTTAACTCAGAACAGTTCCATTACTATGTTTGGAGCATCATCCAAAACCCAGAGCAGGCCGAAGCGTTACTTGAGGAGGCCAAGAAATTAAACGAGGCGTTAAAACCAAAACTCGAGCACCACCACCACCACCACTGAGATCCGGCTGCT |
| Z12-R2-31.2 | CTTTAAGAAGGAGATATACATATGGACAACAAGTTCAATTCTGAAGAAGTCAACCAAAAGGCAATTGAGGTGGCGCTGCTGCCCAACCTTAACTCAGAACAGTTCAATTACTATGTTTGGAGCATCATCCAAAACCCAGAGCAGGCCGAAGCGTTACTTGAGGAGGCCAAGAAATTAAACGAGGCGTTAAAACCAAAACTCGAGCACCACCACCACCACCACTGAGATCCGGCTGCT |
| Z12-R2-31.3 | CTTTAAGAAGGAGATATACATATGGACAACAAGTTCAATAAAGAAGAAGTCAACCAAAAGGCAATTGAGGTGGCGCTGCTGCCCAACCTTAACTCAGAACAGTTCAATTACTATGTTTGGAGCATCATCCAAAACCCAGAGCAGGCCGAAGCGTTACTTGAGGAGGCCAAGAAATTAAACGAGGCGTTAAAACCAAAACTCGAGCACCACCACCACCACCACTGAGATCCGGCTGCT |

**Table S4.** Sequences (including their purification tags) of Z-1-2 miniprotein variants as well as reference proteins, which were experimentally tested in this study. The yield represents the amount of protein after the final purification step.

| Name | Sequence | pI | Molecular weight (kDa) | Expression culture | Yield (mg) |
|---|---|---|---|---|---|
| Z-1-2 | MVDNKFNKEMHNAYAIEIALLPNLNDQQFHAFIWSLIDDPSQSANLLAEAKKLNDAQAPKLEHHHHHH | 6.00 | 7.86 | 1 L LB | 7 |
| Z-3B | MVDNKFNKEMQNAYAIEIALLPNLNGSQTFAFITSLRDDPSQSANLLAEAKKLNDAQAPKLEHHHHHH | 6.26 | 7.67 | 1 L LB | 14.4 |

| | | | | | |
| --- | --- | --- | --- | --- | --- |
| Z12-R1-01<br>(pmpnn_24) | MDNKFNSDMVNAYAKEIMLLPNLNAAQQNAFLQSLID<br>DPSQSANLLAEAKKLNDAQAPKLEHHHHHH | 6.00 | 7.54 | 1 L LB | 16 |
| Z12-R1-02<br>(pmpnn_132) | MDNKFNDDMVDAYAKEIMLLPNLNDAQKNAFVQSLID<br>DPSQSANLLAEAKKLNDAQAPKLEHHHHHH | 5.50 | 7.60 | 1 L LB | 15 |
| Z12-R1-03<br>(pmpnn_505) | MDNKFNSAMVDAYAKEIMLLPNLNAQQQTAFVQSLID<br>DPSQSANLLAEAKKLNDAQAPKLEHHHHHH | 6.00 | 7.53 | 1 L LB | 12 |
| Z12-R1-04<br>(pmpnn_1614) | MDNKFNDEKVNEYAKKIALLPNLNDEEWNKFLRALIED<br>PSKAEELLKEAEKLNEAKKPKLEHHHHHH | 6.04 | 8.01 | 0.7 L TB | 62 |
| Z12-R1-05<br>(pmpnn_1147) | MDNKFNSEEVNEAVKKVALLPNLNDKQWNYFVQSIIEN<br>PEQAEKLLEEAKKLNESLKPKLEHHHHHH | 6.03 | 7.95 | 1 L LB | 27 |
| Z12-R1-06<br>(pmpnn_691) | MDNKFNSDMVNAYAQEIALLPNLNDAQLNAFLRSLIDD<br>PSQSANLLAEAKKLNDAQAPKLEHHHHHH | 5.75 | 7.54 | 1 L LB | 24 |
| Z12-R1-07<br>(pmpnn_1416) | MDNKFNDDKVNQKAIEIALLPNLNDKQLNYYLRKLIENP<br>EEAEKLLEEAKKLNESLKPKLEHHHHHH | 6.28 | 8.02 | 0.5 L LB | 14.5 |
| Z12-R1-08<br>(pmpnn_1760) | MDNKFNDDKVNEKAKEIALLPNLNDKELDYYIRTLIANP<br>EQAEKLLEEAKELNESKKPKLEHHHHHH | 5.82 | 7.96 | 0.5 L LB | 16.3 |
| Z12-R1-09<br>(pmpnn_971_D28H_R32W) | MDNKFNSEEVNQKAKEVALLPNLNSEQLHYYVWSIIQN<br>PEQAEALLEEAKKLNEALKPKLEHHHHHH | 5.92 | 7.90 | 0.5 L LB | 11 |
| Z12-R1-10<br>(pmpnn_1441) | MDNKFNSDKVNEYAKQIALLPNLNSQQLDYYIRTLIKDP<br>SKAEELLEEAKKLNEELAPKLEHHHHHH | 6.03 | 7.93 | 0.5 L LB | 14.2 |
| Z12-R1-11<br>(pmpnn_226) | MDNKFNSDMVNAYAKEIALLPNLTSEQQDAFLRSLIDD<br>PSQSANLLAEAKKLNDAQAPKLEHHHHHH | 5.76 | 7.57 | 0.5 L LB | 19.4 |
| Z12-R1-12<br>(pmpnn_751) | MDNKFNSAMTNAYAKEIALLPNLNSQQLDAFVRSLIDD<br>PSQSANLLAEAKKLNDAQAPKLEHHHHHH | 6.26 | 7.52 | 0.5 L LB | 13.7 |
| Z12-R1-13<br>(pmpnn_955_D28H_R32W) | MDNKFNSDEVNQYAQEIALLPNLNDEELHTYVWALIAD<br>PSKAAELLAKAKALNEAKKPKLEHHHHHH | 5.91 | 7.69 | 0.5 L LB | 14 |
| Z12-R1-14<br>(pmpnn_769) | MDNKFNDDMVNAYAEEIMLLPNLNSAQQDAFVRSLID<br>DPSQSANLLAEAKKLNDAQAPKLEHHHHHH | 5.26 | 7.60 | 0.5 L LB | 16.5 |
| Z12-R1-15<br>(pmpnn_670) | MDNKFNSDMVNAYAKEIMLLPNLNDAQQDAFVRSLID<br>DPSQSANLLAEAKKLNDAQAPKLEHHHHHH | 5.75 | 7.60 | 0.5 L LB | 30 |
| Z12-R1-16<br>(pmpnn_1619) | MDNKFNSDKVNEYAKEIALLPNLNDKQWTYFVTSLIEN<br>PEQAEKLLEEAKELNESLKPKLEHHHHHH | 5.59 | 7.97 | 0.5 L LB | 7 |
| Z12-R1-17<br>(pmpnn_1719_D28H_Q32W) | MDNKFNDDKVNQAAKEIMLLPNLNDQQHHKYVWALI<br>ADPSQAEKLLEEAKELNEALKPKLEHHHHHH | 6.01 | 7.89 | 0.5 L LB | 18.2 |
| Z12-R1-18<br>(pmpnn_1412) | MDNKFNDDAVNQKAKEIMLLPNLNSKQHNHYIQSLIA<br>DPSQAEQLLKEAKELNESLAPKLEHHHHHH | 6.20 | 7.78 | 0.5 L LB | 37 |
| Z12-R1-19<br>(pmpnn_1007) | MDNKFNDDKVNEKAIEIMLLPNLNDEQHNYYIQSLIENP<br>EQAEELLEKAKELNESLRPKLEHHHHHH | 5.19 | 8.065 | 0.5 L LB | 14 |
| Z12-R1-20<br>(pmpnn_1689) | MDNKFNDDEVDEYAKEIMLLPNLNSKEQDHYVRQLIAD<br>PSKAKELLEEAKKLNEAKAPKLEHHHHHH | 5.73 | 7.92 | 0.5 L LB | 16.5 |
| Z12-R1-21<br>(pmpnn_818) | MDNKFNSDEVNAKAKEIMLLPNLNDEQHDHYVRTLIA<br>NPEQAEELLAEAKKLNEALKPKLEHHHHHH | 5.84 | 7.83 | 0.5 L LB | 30 |
| Z12-R1-22<br>(pmpnn_1287) | MDNKFNSDEVNEYAKKIMLLPNLNDKQLDYYIRSLIADP<br>SQAEELLKKAEELNEALKPKLEHHHHHH | 5.80 | 7.94 | 0.5 L LB | 14 |
| Z12-R1-23 | MDNKFNSDKVNEYAKQIMLLPNLNDKQHHYFVWTLIE<br>NPSQAEELLEEAKKLNESLAPKLEHHHHHH | 6.01 | 8.02 | 0.5 L LB | 15.6 |

| | | | | | |
|---|---|---|---|---|---|
| (pmpnn_1063_D28H_R32W) | | | | | |
| Z12-R1-24<br>(pmpnn_1483) | MDNKFNSEEVNEYAKEIMLLPNLNDEELDYFIRTLIADPSKAKELLEEAKKLNKAKEPKLEHHHHHH | 5.61 | 7.97 | 0.5 L LB | 13.8 |
| Z12-R1-25<br>(pmpnn_1231) | MDNKFNSDEVNEKAKEIMLLPNLNSQEHNYYVRTLIENPEKAEELLKEAKELNEAKKPKLEHHHHHH | 5.94 | 8.02 | 0.7 L TB | 60 |
| Z12-R1-26<br>(pmpnn_1610) | MDNKFNSDEVNEYAKQIMLLPNLDSKEHNYYIRTLIENPEKAKELLEEAKKLNLEKAPKLEHHHHHH | 6.13 | 8.06 | 0.7 L TB | 53 |
| Z12-R1-27<br>(pmpnn_1501_D28H_R32W) | MDNKFNSDEVNEKAKEIMLLPNLNSKQHHKFIWALIEDPSKAEELLKEAKALNESLKPKLEHHHHHH | 6.43 | 7.91 | 0.7 L TB | 2.6 |
| Z12-R1-28<br>(pmpnn_430_D28H_R32W) | MDNKFNSDMVNAYAKEIMLLPNLNAQQHHAFIWSLIDDPSQSANLLAEAKKLNDAQAPKLEHHHHHH | 6.19 | 7.69 | 0.7 L TB | 85 |
| Z12-R1-29<br>(pmpnn_1416_L27F) | MDNKFNDDKVNQKAIEIALLPNLNDKQFNYYLRKLIENPEEAEKLLEEAKKLNESLKPKLEHHHHHH | 6.28 | 8.05 | 0.7 L TB | 20 |
| Z12-R1-30<br>(pmpnn_1760_L27F) | MDNKFNDDKVNEKAKEIALLPNLNDKEFDYYIRTLIANPEQAEKLLEEAKELNESKKPKLEHHHHHH | 5.82 | 8.00 | 0.7 L TB | 37 |
| Z12-R1-31<br>(pmpnn_971_D28H_R32W_L27F) | MDNKFNSEEVNQKAKEVALLPNLNSEQFHYYVWSIIQNPEQAEALLEEAKKLNEALKPKLEHHHHHH | 5.92 | 7.93 | 0.7 L TB | 24.6 |
| Z12-R1-32<br>(pmpnn_1441_L27F) | MDNKFNSDKVNEYAKQIALLPNLNSQQFDYYIRTLIKDPSKAEELLEEAKKLNEELAPKLEHHHHHH | 6.03 | 7.96 | 0.7 L TB | 41 |
| Z12-R1-33<br>(pmpnn_751_L27F) | MDNKFNSAMTNAYAKEIALLPNLNSQQFDAFVRSLIDDPSQSANLLAEAKKLNDAQAPKLEHHHHHH | 6.26 | 7.54 | 0.7 L TB | 26 |
| Z12-R1-34<br>(pmpnn_955_D28H_R32W_L27F) | MDNKFNSDEVNQYAQEIALLPNLNDEEFHTYVWALIADPSKAAELLAKAKALNEAKKPKLEHHHHHH | 5.91 | 7.72 | 0.7 L TB | 25 |

**Table S5.** *In silico* scores, binding affinities and inhibition efficacies of first-round Z-1-2 miniproteins variants. Data for the second-round miniproteins are shown in Table 1 in the main text.

| Name | Design type | pLDDT complex | pLDDT mini-protein | dG_separated (kcal/mol) | AF3 ranking score | $K_D$ [M] | SE ($K_D$ [M]) | VEGF activity (%) at 3µM / 10µM / 100µM miniprotein |
|---|---|---|---|---|---|---|---|---|
| Z-1-2 | - | 93.0 | 91.0 | -97.9 | 0.842 | 5.49E-06 | 6.05E-07 | 17 / 8 / 6 |
| Z-3B | - | 93.4 | 91.6 | -109.5 | 0.843 | 5.27E-06 | 5.92E-07 | 18 / 9 / 6 |
| Z12-R1-01 | Interface | 91.3 | 88.4 | -71.1 | 0.801 | 2.49E-04 | 2.59E-05 | 96 / 98 / n.d.* |
| Z12-R1-02 | Interface | 91.1 | 88.0 | -70.7 | 0.804 | 6.48E-05 | 2.41E-05 | 101 / 103 / n.d. |

| | | | | | | | | |
|---|---|---|---|---|---|---|---|---|
| Z12-R1-03 | Interface | 90.8 | 87.2 | -73.0 | 0.775 | 1.27E-04 | 6.57E-05 | 100 / 102 / n.d. |
| Z12-R1-04 | Full | 95.0 | 93.5 | -92.9 | 0.874 | 1.69E-04 | 2.60E-05 | 87 / 75 / 35 |
| Z12-R1-05 | Full | 91.3 | 88.3 | -79.5 | 0.769 | 2.23E-05 | 1.84E-06 | 85 / 77 / 32 |
| Z12-R1-06 | Interface | 91.5 | 89.0 | -72.0 | 0.795 | 6.07E-05 | 2.05E-06 | 93 / 91 / n.d. |
| Z12-R1-07 | Full | 93.6 | 91.7 | -90.6 | 0.845 | 1.11E-05 | 1.18E-06 | 52 / 28 / 8 |
| Z12-R1-08 | Full | 93.4 | 91.7 | -85.9 | 0.840 | 7.58E-05 | 3.35E-06 | 92 / 91 / n.d. |
| Z12-R1-09 | Full | 94.0 | 92.1 | -78.7 | 0.849 | 2.91E-05 | 1.49E-06 | 92 / 81 / 29 |
| Z12-R1-10 | Full | 92.9 | 90.9 | -80.3 | 0.830 | 7.02E-05 | 1.40E-06 | 95 / 90 / 63 |
| Z12-R1-11 | Interface | 90.9 | 87.8 | -68.3 | 0.776 | 6.62E-03 | 1.17E-02 | 91 / 93 / 96 |
| Z12-R1-12 | Interface | 91.4 | 89.0 | -66.1 | 0.786 | 4.25E-03 | 2.87E-03 | 94 / 91 / 92 |
| Z12-R1-13 | Full | 91.4 | 88.9 | -73.0 | 0.794 | 1.95E-05 | 1.16E-06 | 90 / 74 / 23 |
| Z12-R1-14 | Interface | 91.0 | 88.0 | -71.0 | 0.788 | 8.57E-07 | 7.62E-07 | 97 / 92 / 99 |
| Z12-R1-15 | Interface | 90.4 | 87.1 | -76.3 | 0.769 | 1.76E-04 | 5.03E-05 | 92 / 88 / 97 |
| Z12-R1-16 | Full | 90.8 | 87.4 | -70.4 | 0.752 | 1.66E-05 | 1.55E-06 | 97 / 94 / 94 |
| Z12-R1-17 | Full | 91.4 | 88.7 | -87.1 | 0.778 | 5.19E-05 | 2.11E-06 | 94 / 86 / 59 |
| Z12-R1-18 | Full | 92.3 | 89.4 | -92.1 | 0.822 | 5.97E-04 | 1.34E-04 | 91 / 87 /94 |
| Z12-R1-19 | Full | 90.9 | 88.2 | -85.5 | 0.782 | 9.61E-05 | 1.02E-05 | 90 / 93 / 75 |
| Z12-R1-20 | Full | 92.2 | 89.6 | -82.8 | 0.805 | 7.00E-05 | 1.06E-05 | 89 / 89 / 101 |
| Z12-R1-21 | Full | 94.2 | 92.3 | -73.6 | 0.852 | 6.15E-04 | 3.01E-04 | 91 / 97 / 106 |

| | | | | | | | | |
|---|---|---|---|---|---|---|---|---|
| Z12-R1-22 | Full | 91.5 | 89.4 | -76.2 | 0.774 | 5.13E-05 | 3.93E-06 | 93 / 90 / 102 |
| Z12-R1-23 | Full | 92.0 | 89.7 | -92.6 | 0.806 | 9.31E-05 | 4.71E-06 | 90 / 76 / 43 |
| Z12-R1-24 | Full | 92.4 | 89.8 | -70.5 | 0.795 | 3.55E-05 | 3.43E-06 | 95 / 93 / 111 |
| Z12-R1-25 | Full | 93.4 | 91.4 | -94.8 | 0.848 | 4.35E-04 | 8.13E-05 | 94 / 91 / 110 |
| Z12-R1-26 | Full | 92.0 | 89.7 | -89.5 | 0.796 | 5.54E-05 | 5.02E-06 | 91 / 88 / 105 |
| Z12-R1-27 | Full | 92.9 | 90.6 | -96.5 | 0.822 | 1.86E-05 | 1.30E-06 | 71 / 47 / 13 |
| Z12-R1-28 | Interface | 91.6 | 89.1 | -73.9 | 0.805 | 1.36E-04 | 1.70E-05 | 87 / 83 / 70 |
| Z12-R1-29 | Full | 93.6 | 91.7 | -93.9 | 0.850 | 2.26E-05 | 1.20E-06 | 40 / 17 / 7 |
| Z12-R1-30 | Full | 91.8 | 89.2 | -88.6 | 0.790 | 7.86E-05 | 1.01E-05 | 84 / 87 / 72 |
| Z12-R1-31 | Full | 94.4 | 92.9 | -92.3 | 0.880 | 2.99E-05 | 4.97E-06 | 65 / 43 / 12 |
| Z12-R1-32 | Full | 91.0 | 87.9 | -74.1 | 0.760 | 2.21E-04 | 3.86E-05 | 90 / 84 / 64 |
| Z12-R1-33 | Interface | 88.4 | 84.0 | -73.4 | 0.710 | 2.25E-04 | 3.41E-05 | 89 / 91 / 103 |
| Z12-R1-34 | Full | 92.5 | 90.0 | -81.7 | 0.830 | 1.49E-04 | 1.74E-05 | 75 / 54 / 15 |

* For samples Z12-R1-01, Z12-R1-02, Z12-R1-03, Z12-R1-06, Z12-R1-08 no data was measured at 100 μM concentration (indicated with n.d.).

**Table S6**. Diffraction data and refinement statistics

| Compound | VEGF×Z12-R2-07.3 | VEGF×Z12-R2-31.1 |
| --- | --- | --- |
| PDB entry ID | 50UZ | 50VA |
| ***Data collection*** | | |
| Source | DESY PETRA III P13 | DESY PETRA III P13 |
| Wavelength (Å) | 0.9393 | 0.9393 |
| Resolution (Å) | 69.24-2.16 (2.34-2.16) | 69.19-2.26 (2.48-2.26) |
| Resolution iso (Å) | 2.271 | 2.354 |
| Resolution aniso (Å) | 2.17, 2.17, 2.95 | 2.31, 2.31, 2.89 |
| Space group | P 41 21 2 | P 41 21 2 |
| Unit cell dimensions (Å;°) | 74.68, 74.68, 184.88; 90.00, 90.00, 90.00 | 74.69, 74.69, 183.69; 90.00, 90.00, 90.00 |
| Unique reflections | 19993 (1000) | 17946 (897) |
| Multiplicity | 26.6 (25.8) | 26.6 (26.0) |
| Completeness (%)* spherical/ellipsoidal | 68.8 (16.5) / 93.9 (55.0) | 71.3 (15.0) / 93.4 (48.5) |
| Mean I/σ(I) | 16.1 (1.6) | 8.9 (1.6) |
| R-meas | 0.139 (2.928) | 0.271 (3.115) |
| R-merge | 0.136 (2.870) | 0.266 (3.054) |
| R-pim | 0.027 (0.574) | 0.053 (0.608) |
| $CC_{1/2}$ | 0.997 (0.449) | 0.989 (0.604) |
| Wilson B ($Å^2$) | 51.53 | 48.52 |
| ***Refinement*** | | |
| Resolution (Å) | 69.24-2.16 (2.27-2.16) | 69.19-2.26 (2.40-2.26) |
| R-work | 0.2353 (0.3247) | 0.2225 (0.3160) |
| R-free | 0.2721 (0.3630) | 0.2677 (0.3293) |
| Number of non-hydrogen atoms, average B-value ($Å^2$) | | |
| Protein | 2466, 61.67 | 2457, 54.86 |
| Heterogen | 0, 0.00 | 0, 0.00 |
| Solvent | 81, 51.97 | 97, 48.52 |
| Rmsd bonds (Å), angles (°) | 0.003, 0.534 | 0.003, 0.463 |
| Ramachandran favored, allowed, outliers (%) | 96.2, 3.4, 0.3 | 95.9, 3.8, 0.3 |
| Rotamer outliers (%) | | |
| MolProbity clashscore | 1.9 | 1.2 |

*If values for ellipsoidal completeness are specified, anisotropic truncation has been used. The first line refers to the spherical and the second line to the ellipsoidal completeness.

**Table S7.** Number of interface and framework mutations in the lead candidate second-round miniproteins. Seven framework positions are mutated in all three variants: M8x, Y12K, S41A, A42E, D53E, Q55L and A56K. This pattern is independent of the binding surface and is consistent with a common surface-charge and stability redesign of the scaffold applied to all three designs.

| | **Interface mutations** | | **Framework mutations** | |
|---|---|---|---|---|
| **Z12-R2-07.3** | 6 | E7D, H9V, Q25K, H28N, I31L, D36E | 17 | M8K, A11Q, Y12K, A29Y, F30Y, S33K, D37N, S39E, Q40E, S41A, A42E, N43K, A46E, D53E, A54S, Q55L, A56K |
| **Z12-R2-27.1** | 8 | K6S, E7D, H9V, A17M, D24S, Q25K, F27H, D36E | 15 | M8E, A11E, Y12K, A29K, S33A, Q40K, S41A, A42E, N43E, A46K, K50A, D53E, A54S, Q55L, A56K |
| **Z12-R2-31.1** | 7 | K6S, H9V, D24S, Q25E, I31V, L34I, D36Q | 15 | M8E, A11Q, Y12K, I16V, A29Y, F30Y, D37N, S39E, S41A, A42E, N43A, A46E, D53E, Q55L, A56K |

**Table S8.** Intramolecular and intermolecular salt bridges in Z-1-2 and its variants, Z12-R2-07.3, Z12-R2-27.1, Z12-R2-31.1.

| | **Salt bridge type** | **Residue pair** |
|---|---|---|
| Z-1-2 | Intramolecular | E15 – K49 |
| | Miniprotein – VEGF | K6 – D19 (VEGF) |
| | Miniprotein – VEGF | E7 – K16 (VEGF) |
| | Miniprotein – VEGF | D24 – K48 (VEGF) |
| Z12-R2-07.3 | Intramolecular | E15 – K49 |
| | Intramolecular | E40 – K43 |
| | Intramolecular | E42 – K12 |
| | Intramolecular | E46 – K49 |
| | Intramolecular | E47 – K43 |
| | Intramolecular | E53 – K56 |
| | Miniprotein – VEGF | D7 – K16 (VEGF) |
| | Miniprotein – VEGF | K6 – D19 (VEGF) |
| | Miniprotein – VEGF | D24 – K48 (VEGF) |
| Z12-R2-27.1 | Intramolecular | E15 – K49 |
| | Intramolecular | D37 – K40 |
| | Intramolecular | E42 – K46 |
| | Intramolecular | E42 – K12 |
| | Intramolecular | E43 – K40 |
| | Intramolecular | E53 – K56 |
| | Miniprotein – VEGF | D7 – K16 (VEGF) |
| Z12-R2-31.1 | Intramolecular | E15 – K49 |
| | Intramolecular | E42 – K12 |
| | Intramolecular | E46 – K49 |
| | Intramolecular | E53 – K56 |
| | Miniprotein – VEGF | D7 – K16 (VEGF) |
